# RiGHoR: A Robust Statistical Framework for Detecting Celltype-specific gene expression alteration in Multi-sample Single-cell Studies

**DOI:** 10.64898/2026.12.08.772307

**Authors:** Suvo Chatterjee, Siddhant Meshram, Ming Li, Ganesan Arunkumar, Arindam Fadikar

## Abstract

Multi-sample single-cell and single-nucleus RNA sequencing (sc/snRNA-seq) extends single-cell transcriptomics from cellular profiling to population-level inference across biological conditions and phenotypes. Cell-level analyses of these data, however, are challenged by donor-level dependence, pseudoreplication, restrictive distributional assumptions, and computational burden. Benchmarking studies have therefore favored pseudobulk strategies, which aggregate cell-level counts within each donor and celltype, preserving biological samples as the units of inference. Yet pseudobulk aggregation does not remove the statistical complexities of sc/snRNA-seq data. Profiles constructed from fewer cells can have lower total counts and greater technical variability, and pseudobulk data can exhibit variable library sizes, group heteroscedasticity, outliers, and gene-specific departures from commonly assumed parametric distributions. These features are not jointly accommodated by standard bulk RNA-seq models routinely applied to pseudobulk data. Here, we introduce RiGHoR, a distribution-agnostic semiparametric framework for cell-type-specific inference in multi-sample sc/snRNA-seq studies. RiGHoR uses rank-based regression with adaptive gene-specific scores to accommodate residual skewness and tail behavior and reduce sensitivity to outliers and group heteroscedasticity all without imposing a prespecified distribution on gene expression. Across extensive simulations varying biological sample size, cells per sample, group proportions, outcome distributions, and heteroscedasticity, RiGHoR maintains well-calibrated type-I error and false discovery rate while achieving consistently strong statistical power relative to cell-level and pseudobulk methods. RiGHoR also performs favorably in multigroup and continuous-exposure settings. Applied to population-level Alzheimer’s disease snRNA-seq data, RiGHoR identifies biologically interpretable astrocyte-specific transcriptional signals, including genes not detected by the other approaches considered. RiGHoR is available as an open-source R package at https://github.com/QuireMatics/RiGHoR.

## 1 Introduction

Single-cell and single-nucleus RNA sequencing (sc/snRNAseq) have transformed transcriptomic studies by enabling genome-wide quantification of gene expression at cellular resolution, allowing researchers to characterize molecular variation across distinct cell types, cell states, tissues, disease contexts, and experimental perturbations ^1–6^. As sc/snRNAseq studies have expanded from profiling individual samples to comparing multiple biological samples across conditions, they have created new opportunities to study how a disease or treatment reshape gene expression in a celltype-specific manner ^7–9^. Rather than asking only whether gene expression changes at the level of a whole tissue, multi-sample sc/snRNAseq makes it possible to determine which cellular populations contribute to those changes and whether distinct cell types exhibit different transcriptional responses ^10^. Such celltype-specific analysis is important because transcriptional signals that are strong within a particular celltype may be diluted or masked when measured across heterogeneous tissue ^11–13^. A central downstream goal in such studies is therefore to identify celltype-specific differentially expressed genes (ctDEGs), defined as genes whose expression differs between phenotypic groups within a given cell type ^1–3^. These genes provide candidate molecular mechanisms, disease biomarkers, and potential therapeutic targets that may be missed by analyses that pool signals across heterogeneous cellular populations ^7^.

Despite the biological promise of sc/snRNAseq, celltype-specific differential expression (ctDE) analysis in multi-sample studies remains statistically challenging. A defining feature of these studies is that cells are nested within biological samples or donors, and cells from the same donor are generally more similar to one another than cells from different donors. Naive single-cell tests that treat every cell as an independent replicate therefore inflate the effective sample size and can produce false positive findings, a problem commonly referred to as pseudoreplication bias ^8;9;11;14;10^. Two broad strategies have emerged to address this issue. The first uses mixed-effect models, which analyze cell-level data while accounting for sample-level dependence through random effects ^9;11^. The second uses pseudobulk aggregation, in which raw counts are summed within each donor and celltype, producing a gene-by-sample count matrix that preserves donors as individual biological replicates for differential expression (DE) testing ^10;9;8^.

The cell-level modeling strategy is appealing because it preserves the resolution of the original data while accounting for the hierarchical structure of multi-sample sc/snRNAseq studies. Methods such as MAST ^15^, muscat ^7^, NEBULA ^16^, and IDEAS ^17^ have been developed to analyze cell-level expression data from multi-sample sc/snRNAseq studies by accounting for sample-level structure, rather than treating all cells as independent observations ^8^. However, these models also face important limitations when applied to large and heterogeneous sc/snRNAseq datasets. First, many rely on parametric assumptions that may not adequately capture the full range of gene expression patterns observed across genes, cell types, and biological conditions. For example, MAST with random effects uses a two-part hurdle mixed model, combining a logistic mixed model for whether a gene is expressed, with a Gaussian linear mixed model for the continuous expression level among expressing cells, whereas NEBULA relies on a negative binomial mixed model and other approaches use related parametric mixed-effect formulations ^15;16^. These assumptions can be restrictive because sc/snRNAseq data often contain sparse counts, unequal variability across biological groups, and gene-specific expression patterns that may not be well represented by a single distributional family ^8;15;18–24^. Consistent with this concern, Hawinkel et al. showed that RNA-seq sequence count data are often poorly fit by the negative binomial distribution, suggesting that negative-binomial-based methods may be sensitive to distributional misspecification ^19^. Second, cell-level models can be sensitive to outliers, which may distort parameter estimation, affect p-value calibration and increase false positive findings if not properly handled^25^. Third, fitting mixed-effect models across thousands of genes and many cell types can be computationally intensive, especially in large multi-sample datasets ^8;16^. Together, these challenges can lead to unstable inference, inflated false discovery rates (FDR), or loss of power when the assumed model does not match the underlying data-generating process ^8;19;26;6^.

In response to these challenges, pseudobulk aggregation strategy has become a widely used alternative for multi-sample sc/snRNAseq DE analysis. By avoiding direct modeling of thousands of correlated cells, pseudobulk workflows are computationally efficient and can leverage well-established bulk RNA-seq DE methods like edgeR ^27^, DESeq2^28^, limma-voom ^29^, voomByGroup ^18^, and dearseq ^30^. Multiple benchmarking studies have shown that pseudobulk approaches often perform favorably in multi-sample sc/snRNAseq DE analysis, particularly with respect to FDR control and reproducibility ^8;9;11;14;31^. However, pseudobulk aggregation does not eliminate the statistical complexities of sc/snRNAseq data; rather, it transfers them to the sample-level expression matrix. In particular, pseudobulk expression does not appear to be adequately characterized by a single parametric distribution across all genes, as the best-fitting distribution can vary substantially from gene to gene (Figure. 1A) ^19;32^. Pseudobulk data can also exhibit substantial group heteroscedasticity, with the variability of gene expression differing across biological conditions (Figure. 1B) ^18^. Although approaches such as voomByGroup explicitly address this issue by estimating separate group-specific mean-variance trends, differences in variability do not fully characterize the distributional complexity of pseudobulk expression. Even after accounting for the mean-variance relationship, the shape of the residual distribution can differ considerably across genes, with some genes exhibiting approximately normal residuals and others displaying skewness, heavy tails, or other departures from normality (Figure. 1C). This gene-specific distributional behavior may be restrictive for methods whose inference relies on a common parametric error model. In addition, pseudobulk profiles can contain influential observations or outliers that distort parameter and variance estimation ^25^. The effect of such observations can extend directly to statistical inference, as illustrated by the close agreement of p-values with their expected null distribution in the absence of both group heteroscedasticity and outliers (Figure. 1D(i)), compared with the substantial distortion observed when both group heteroscedasticity and outliers are present for methods that are sensitive to both features (Figure. 1D(ii)). These challenges can be particularly consequential in celltype-specific analyses, where the number of donors is often modest, the number of cells contributing to each pseudobulk sample may vary substantially across donors, and many genes may be expressed in only a subset of samples ^8;9;11;14^. Under such settings, having relatively few samples, together with uneven information across samples, can complicate variance estimation and increase sensitivity to distributional misspecification and influential observations. As a result, pseudobulk methods that rely on restrictive distributional assumptions, inadequately accommodate group heteroscedasticity, or remain sensitive to influential observations may produce poorly calibrated p-values, inflated FDR, or reduced statistical power ^18;19;25^.

**Figure 1:**
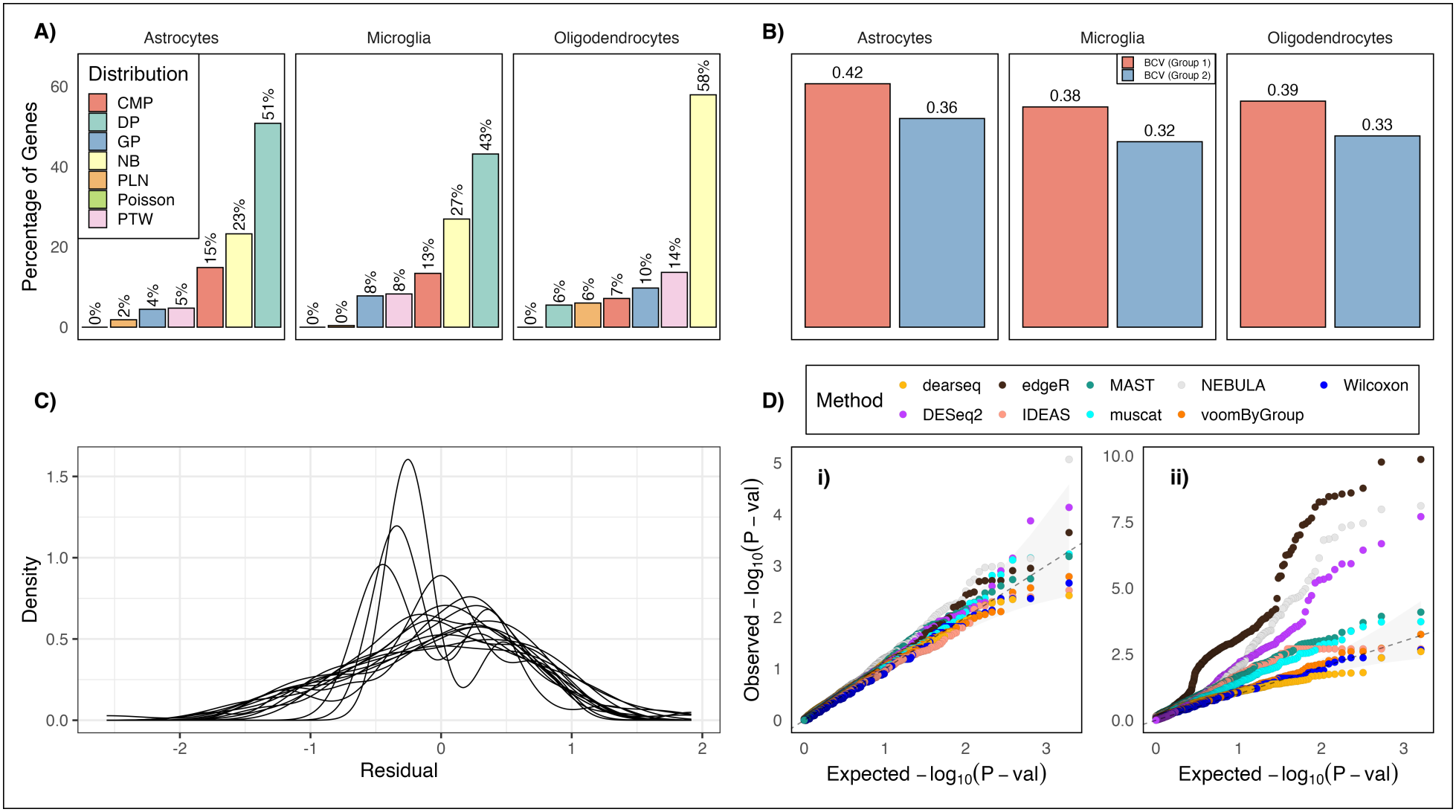
Gene-specific expression patterns, group heteroscedasticity, and outlier sensitivity in multi-sample sc/snRNA-seq data. This panel plot illustrates key statistical characteristics of mutli-sample sc/snRNA-seq gene expression that motivate the development of RiGHoR. The empirical expression characteristics shown in Panels A-C were derived from ROSMAP snRNA-seq data from the angular gyrus region. Panel A shows the percentage of genes best fit by different candidate count distributions in astrocytes, microglia, and oligodendrocytes. The candidate distributions include the Conway-Maxwell-Poisson (CMP), double Poisson (DP), generalized Poisson (GP), negative binomial (NB), Poisson-lognormal (PLN), Poisson, and Poisson-Tweedie (PTW) distributions. Panel B shows the biological coefficient of variation (BCV) across biological groups for the same three cell types. BCV, defined as the square root of the dispersion parameter, summarizes between-sample biological variability in gene expression, with larger values indicating greater variability. Differences in BCV between groups illustrate the presence of group heteroscedasticity. Panel C shows residual density distributions for 15 randomly selected genes, illustrating gene-specific differences in residual shape, including variation in skewness and tail behavior. Panel D shows quantile-quantile plots of differential expression (DE) p-values under the null for competing methods in the absence of group heteroscedasticity and outliers (i) and following outlier contamination and group heteroscedasticity (ii). The dashed diagonal line represents the expected null distribution, with departures from this line indicating p-value miscalibration. Together, these panels demonstrate gene-specific distributional characteristics, group heteroscedasticity, variation in residual behavior, and sensitivity to outliers that can arise in multi-sample sc/snRNA-seq DE analysis. A detailed description of the procedures used to construct each panel is provided in the supplementary materials (Section 1.4).

Existing pseudobulk methods address individual components of these challenges, but, to our knowledge, no current framework simultaneously provides robustness to distributional misspecification and influential observations while accommodating group heteroscedasticity within an integrated statistical framework. For instance, edgeR and DESeq2 model gene expression counts using negative binomial generalized linear models and borrow information across genes to stabilize dispersion estimation, an approach that performs well in many RNA-seq settings but can be affected when the assumed negative binomial model provides a poor representation of the underlying expression distribution or when influential observations affect dispersion estimation ^27;28;19;25^. limma-voom instead transforms counts to log-counts per million and estimates the mean-variance relationship to construct precision weights for linear modeling ^29^. However, standard voom uses a common mean-variance trend across biological groups and may therefore inadequately represent group-specific heteroscedasticity. voomByGroup extends this framework by estimating separate mean-variance trends for each biological group, improving inference when variability differs across conditions ^18^. Although voomByGroup improves inference under group-specific heteroscedasticity, its framework is not specifically designed to address gene-specific departures in residual distributional shape or sensitivity to outliers. Collectively, these methods address important aspects of pseudobulk DE analysis, but there remains a need for a framework that combines distribution-agnostic inference, robustness to outliers and accommodation of unequal group variability within a single model.

To address these methodological limitations, we propose RiGHoR (**R**ank-based **I**nference for **G**ene expression with **H**etroscedasticity and **O**utlier **R**obustness), a semiparametric framework for identifying ctDEGs from multi-sample sc/snRNAseq data. Firstly, RiGHoR is built on a rank-based regression framework ^33–36^ applied to pseudobulk gene expression data, allowing DE to be evaluated at the sample level while avoiding the need to specify a fully parametric distribution for gene expression. This formulation enables inference without requiring gene expression to follow a specific distribution and therefore provides flexibility when expression patterns depart from commonly assumed parametric models. Secondly, the rank-based formulation reduces the influence of extreme observations, providing greater robustness to outliers that may otherwise distort model estimation and DE inference. Thirdly, RiGHoR accommodates heteroscedasticity across biological groups, allowing DE testing when gene expression variability differs between phenotypic conditions rather than assuming homogeneous variance. Lastly, the regression framework allows adjustment for covariates, such as age, sex, and other potential confounders, while also accommodating binary, multigroup and continuous exposures within the same modeling framework. Collectively, these features position RiGHoR as a flexible and robust pseudobulk framework for ctDE analysis in multi-sample sc/snRNAseq studies, addressing important limitations associated with distributional misspecification, outliers and unequal group variability.

The remainder of the manuscript is organized as follows. In Section 2, we first describe the rank-based regression framework underlying RiGHoR and introduce its application to pseudobulk gene expression data from multi-sample sc/snRNAseq studies, along with procedures for covariate adjustment and statistical inference under heteroscedasticity and outliers. In Section 3, using both synthetic data and population-level snRNAseq datasets, we conduct a systematic benchmarking study comparing RiGHoR with cell-level and pseudobulk DE methods, including MAST, muscat, NEBULA, IDEAS, edgeR, DESeq2, voomByGroup, dearseq, and the Wilcoxon rank-sum test ^37^. We show that RiGHoR maintains reliable FDR control while achieving high statistical power across a range of challenging simulation settings. We further apply RiGHoR to a population-level Alzheimer’s disease (AD) snRNAseq dataset to identify astrocyte-specific DEGs and demonstrate its practical utility in celltype-specific transcriptomic analysis. Finally, Section 4 concludes with a brief discussion of our findings. Our open-source R package is available at https://github.com/QuireMatics/RiGHoR.

## 2 Methods

### 2.1 Current Modeling Schemes for Multi-Sample sc/snRNA-seq Data

Multi-sample sc/snRNA-seq data have a hierarchical structure in which large numbers of cells are measured within a comparatively smaller number of biological samples or donors. Cells originating from the same sample are not independent biological replicates, and DE analyses that ignore this dependence can underestimate sampling variability and produce poorly calibrated statistical inference ^11;9;8;10^. Several strategies have been developed to account for this structure. One class of approaches models cell-level expression directly using mixed-effect or related hierarchical models, thereby retaining cell-level information while incorporating subject-specific effects. Although these approaches explicitly account for within-subject dependence, fitting gene-specific mixed models across large numbers of cells can be computationally demanding. An alternative strategy aggregates cell-level counts within each biological sample to form pseudobulk expression profiles. DE analysis is then performed across biological samples using established bulk RNA-seq methods. This formulation has demonstrated favorable FDR control in multi-sample sc/snRNA-seq studies ^7;9;8;14^. However, aggregation does not remove all statistical complexities of the resulting pseudobulk data. Pseudobulk expression profiles may exhibit group heteroscedasticity, outliers, gene-specific departures from commonly assumed parametric distributions, and substantial variation in library size across samples ^18;19;25^. In particular, pseudobulk profiles constructed from relatively small numbers of cells, as may occur for less abundant cell types, can have lower total counts and greater technical variability, potentially reducing sensitivity for DE analysis. These features motivate a modeling framework that enables DE inference across biological samples while reducing sensitivity to group heteroscedasticity, influential observations and departures from standard parametric distributional assumptions.

### 2.2 Rank-Based Regression as a Semiparametric Alternative to Modeling Multi-sample sc/snRNA-seq Data

Classical regression-based inference relies on assumptions regarding the mean, variance and distributional structure of the response ^38;39^. In multi-sample sc/snRNA-seq analysis, commonly used methods adopt different parametric formulations. Linear model based approaches such as limma and voomByGroup model transformed expression values within a Gaussian linear-model framework ^40;29;18^. Count-based methods such as edgeR and DESeq2 use negative binomial generalized linear models ^27;28^. At the cell level, MAST uses a two-part hurdle model consisting of a logistic model for whether a gene is expressed above zero in a given cell and a Gaussian model for the expression level among cells with nonzero expression ^15^, whereas NEBULA uses a negative binomial mixed-model formulation with subject-level random effects ^16^. Although these models can provide efficient inference when their assumptions adequately represent the data, misspecification of the distributional structure can affect variance estimation, standard errors, confidence intervals, and the calibration of hypothesis tests ^19;25;18^. Rank-based regression provides a semiparametric alternative in which regression coefficients are estimated using the relative ordering of model residuals rather than relying directly on their raw magnitudes ^36;34;35;33^. Unlike parametric regression, the error distribution is not required to belong to a particular distribution. Instead, the systematic component of the model is parameterized through a finite-dimensional regression coefficient vector, while the underlying error distribution is left unspecified parametrically. In this sense, rank-based regression is semiparametric: it retains the interpretability and covariate-adjustment capabilities of regression while reducing dependence on a particular distributional model for the errors. This property is especially useful when the form of the underlying distribution is uncertain or varies across features, as can occur in multi-sample sc/snRNA-seq data.

### 2.3 Rank-Based Regression for Handling Influential Observations

Sensitivity to influential observations is a long-standing limitation of classical least-squares regression ^41;42^. Because least squares minimizes the sum of squared residuals, the contribution of an observation increases quadratically with its residual magnitude ^43^. Consequently, even a single sufficiently extreme observation can exert substantial influence on the estimated regression coefficients, and the finite-sample breakdown point of ordinary least squares is effectively determined by a single contaminated observation ^41;42^. This sensitivity motivated the development of robust regression procedures that reduce the contribution of extreme observations. Modern robust estimation was strongly influenced by the work of Huber, who introduced M-estimation as a compromise between highly efficient parametric estimation and resistance to contamination ^44;43^. In regression, M-estimators replace the quadratic least-squares loss with functions that increase more slowly for large residuals, thereby downweighting observations with extreme response values. Other approaches achieve robustness through different mechanisms. Least absolute deviation regression replaces squared residuals with absolute residuals, while high-breakdown procedures such as least median of squares (LMS), least trimmed squares (LTS), S-estimation, and MM-estimation fit the model using criteria that are less affected by a subset of contaminated observations ^41;42;45^. In particular, high-breakdown procedures can be constructed to tolerate contamination approaching 50% under standard conditions, although this robustness may involve trade-offs in statistical efficiency or computational complexity. Rank-based regression approaches the outlier problem from a different perspective. Rather than modifying the loss according to the numerical magnitude of a residual or explicitly trimming a prespecified subset of observations, rank regression bases coefficient estimation on the relative ordering of residuals ^36;33^. Thus, once an observation occupies an extreme position in the residual ordering, making its response value still more extreme does not produce a correspondingly quadratic increase in its contribution to the estimating procedure. With bounded rank scores, the influence associated with extreme residual ranks is further controlled. Rank-regression procedures therefore provide protection against outlier contamination while retaining favorable efficiency across a broad class of error distributions, particularly when errors are heavy-tailed ^46;47^. This form of robustness is particularly relevant for multi-sample sc/snRNA-seq analysis, where an unusually large or small expression value from an individual biological sample may otherwise have substantial influence on gene-level inference.

### 2.4 Rank-Based Regression for Handling Heteroscedasticity with Nonstandard Distributions in Multi-sample sc/snRNA-seq Data

Group heteroscedasticity arises when the variability of the model errors differs across observations or groups. Classical regression procedures are often developed under a common error-variance assumption, and violations of this assumption can affect variance estimation and subsequent inference. On the other hand, rank-based procedures reduce direct dependence on the numerical magnitude of residuals and therefore provide a useful semiparametric framework when the error structure departs from classical homoscedastic assumptions. Heteroscedasticity concerns differences in the scale of the error distribution, whereas error distributions may also differ in shape, including symmetry, skewness and tail behavior. The robustness and efficiency of rank-based regression also depend on the choice of score function used in the estimation procedure ^33^. Conceptually, a score function *φ*(*u*), assigns a numerical weight according to the standardized rank position of a residual within the ordered residual distribution. Specifically, for residual *u_i_*, let *R*(*u_i_*) denote the rank of *u_i_* among *n* residuals. The score is evaluated at *u* = *R*(*u_i_*)*/*(*n* + 1). The formal relationship between residual ranks and *φ*(*u*) is given in the following subsection. Different score functions therefore assign different weights across the residual distribution, allowing the estimation procedure to emphasize or downweight particular portions of the distribution. One of the earliest and most widely used choices is the Wilcoxon score, originating from the linear-rank procedures introduced by Wilcoxon ^37;33^. In standardized form, the Wilcoxon score is 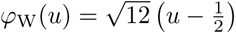, and provides a general-purpose choice for approximately symmetric, moderately tailed residual distributions ^33^. For residual distributions that are closer to Gaussian, score maps the rank positions to standard-normal quantiles, *φ*_N_(*u*) = Φ*^−^*^1^(*u*), where Φ*^−^*^1^ is the standard-normal quantile function. This score was introduced by van der Waerden to obtain a rank procedure with high efficiency under normality and gives relatively greater weight to observations toward the tails of an approximately Gaussian distribution ^33^. Although Wilcoxon and normal scores perform well for broadly symmetric distributions, neither is designed specifically for pronounced skewness or unusual tail behavior. To address such settings, McKean and Sievers developed bounded rank-score functions for linear models with asymmetric error distributions ^48^. This work motivated the use of Winsorized Wilcoxon, or “bent” scores, in which portions of the usual linear Wilcoxon score are flattened or otherwise modified at selected bend points so that observations in particular parts of the residual distribution receive bounded influence. Such bounded or “bent” scores can be constructed to better reflect right-skewed, left-skewed, light-tailed, or heavy-tailed error distributions while retaining the robustness properties of rank-based estimation. Because the most efficient score depends on the unknown error distribution, using a single score function in all settings may lead to a loss of efficiency. This motivated the development of adaptive rank-regression procedures, in which an initial robust fit is used to characterize features of the residual distribution and a subsequent score function is selected on the basis of those characteristics. Choi and Öztürk developed score-generating strategies of this type, using information from an initial rank-based fit to adapt estimation to features such as skewness and tail behavior ^49^. Within the broader rank-based framework, adaptive score selection therefore provides a flexible strategy for settings in which both residual variability and distributional shape may differ across observations or groups. Rank-based estimation reduces direct dependence on residual magnitude under heterogeneous variance structures, while adaptive score selection allows the estimation procedure to accommodate differences in residual symmetry, skewness, and tail behavior. Given that many conventional regression-based approaches assume a common error variance across observations or groups, these properties motivate the use of adaptive rank-based regression for data characterized by group heteroscedasticity and heterogeneous residual distributions.

### 2.5 Proposed Modeling Framework for Celltype-specific Differential Expression Analysis

#### 2.5.1 Pseudobulk Construction and Normalization

For a given cell type, let *G* denote the number of genes and let *n* denote the number of biological samples. For gene *g* = 1*,…, G* and sample *i* = 1*,…, n*, let *C_i_* denote the set of cells from sample *i* assigned to the cell type under consideration. The pseudobulk count for gene *g* and sample *i* is obtained by 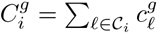 where 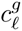 denotes the observed raw count for gene *g* in cell *ℓ*. This aggregation is performed separately for each biological sample and cell type, thereby preserving samples as the independent biological units for downstream inference. Following pseudobulk aggregation, lowly expressed genes are filtered within each cell type using `filterByExpr` from edgeR ^27^. Library sizes are normalized using the trimmed mean of M-values (TMM) method through `calcNormFactors`. Counts per million (CPM) are then calculated using the TMM-adjusted effective library sizes, and the expression value used for RiGHoR is given by 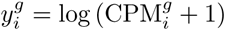, where 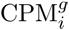 denotes the TMM-normalized CPM for gene *g* in sample *i*.

#### 2.5.2 Rank-based Regression Model for Multi-sample sc/snRNA-seq Data

For gene *g*, we consider the working regression model

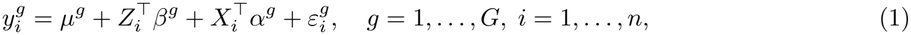

where 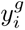 is the normalized log-expression value for gene *g* in sample *i*, *µ^g^* is a gene-specific intercept, *Z_i_* is a vector of variables of primary interest, such as disease status or treatment condition, and *X_i_* is a vector of additional covariates, such as age, sex, batch, or other confounders. The vectors *β^g^* and *α^g^* denote the corresponding gene-specific regression coefficients, and 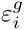 is the error term. The primary inferential target is *β^g^*, which captures the association between the phenotype of interest and gene expression after adjusting for covariates. In the case-control setting, *Z_i_* is a binary group indicator, and *β^g^* represents the adjusted log-expression effect for gene *g* between the two phenotypic groups. In rank-based regression, the error distribution is not specified parametrically. The standard rank-regression formulation assumes that the errors are independent and identically distributed from an unspecified continuous distribution with density *f* (*t*) ^33^. This semiparametric formulation avoids reliance on a specific count distribution and allows inference to be based on the ranks of residuals rather than their raw magnitudes.

#### 2.5.3 Adaptive Gene-Specific Rank Score Selection for Handling Influential Observations and Group Heteroscedasticity

For each gene, RiGHoR estimates the regression coefficients in Equation 1 using rank-based regression. Because the efficiency of rank-based estimation depends on the choice of score function, and residual distributional characteristics can vary substantially across genes as illustrated in Figure. 1, RiGHoR does not apply a single rank score to all genes. Instead, the score function is selected adaptively according to the empirical characteristics of each gene’s residual distribution. Within this framework, rank-based estimation reduces direct dependence on residual magnitude in the presence of influential observations and heterogeneous variability, whereas adaptive score selection allows the estimation procedure to accommodate gene-specific differences in residual distributional shape. For each gene, RiGHoR follows the adaptive rank-regression strategy of Choi and Öztürk by first fitting the model in Equation 1 using Wilcoxon scores ^49^. Studentized residuals from this initial fit are then used to characterize the residual distribution, with particular attention to skewness and tail behavior. Based on these characteristics, RiGHoR selects among Wilcoxon, normal, Bent1, Bent2, Bent3, and Bent4 score functions. Wilcoxon scores are retained for approximately symmetric residual distributions with moderate tails, whereas normal scores are used when the residual distribution is approximately Gaussian. Bent1 and Bent3 scores are used for strongly right-skewed and strongly left-skewed residual distributions, respectively, while Bent2 and Bent4 scores are used for comparatively light-tailed and moderately heavy-tailed residual distributions. After the score function is selected, the gene-specific regression model is refitted using the selected score, denoted by *φ_g_*. In this way, RiGHoR allows the rank-based estimator to adapt to gene-specific residual distributional characteristics while retaining reduced sensitivity to isolated extreme expression values. The selected score function *φ_g_* enters directly into the rank-based objective function used to estimate the regression coefficients, as described in the following subsection.

### 2.6 Estimation in Rank-based Regression for Celltype-specific Differential Expression Analysis

For each gene *g*, let 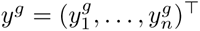 denote the vector of normalized log-expression values across samples. Let 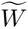 denote the full design matrix containing an intercept, the variables of primary interest *Z*, and the covariates *X*. Let 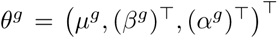 denote the full vector of model parameters. For a candidate parameter vector *θ^g^*, define the residual vector 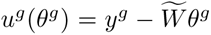. Rank-based regression estimates *θ^g^* by minimizing Jaeckel’s dispersion function ^36^, defined for gene *g* as

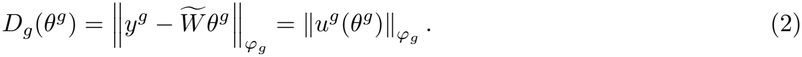

The rank-based pseudo-norm of a residual vector *u* = (*u*_1_*,…, u_n_*)*^⊤^* is defined as

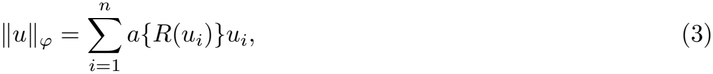

where *R*(*u_i_*) is the rank of residual *u_i_* among (*u*_1_*,…, u_n_*), and

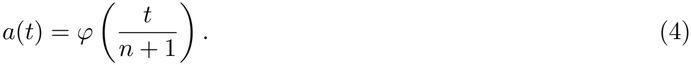

Here, *φ* is a non-decreasing, square-integrable score function defined on (0, 1). Without loss of generality, *φ* is standardized such that

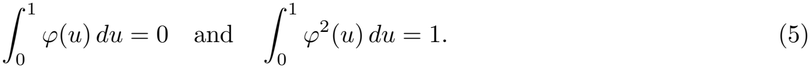

The rank-based estimator for gene *g* is then given by

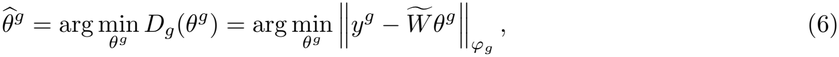

where *φ_g_* is the gene-specific score function selected using the adaptive procedure described above. Since the estimator depends on the ranks of residuals rather than their magnitudes, it reduces the influence of outliers.

### 2.7 Inference in Rank-based Regression for Celltype-specific Differential Expression Analysis

For each gene *g* within a given cell type, DE is assessed by testing whether the coefficient corresponding to the primary variable of interest differs from zero. In the two-group case-control setting, this corresponds to testing

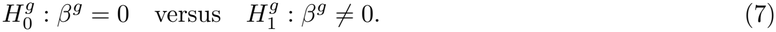

Under standard regularity conditions for rank-based regression, the estimator is consistent and asymptotically normal:

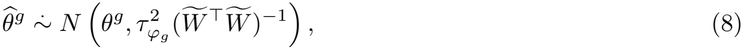

where *τ_φ_g__* is a scale parameter that depends on the error density and the selected score function. Let *τ̂_φ_g__* denote a consistent estimator of *τ_φ_g__*50. The standard error of the *k*th component of *θ̂^g^* is

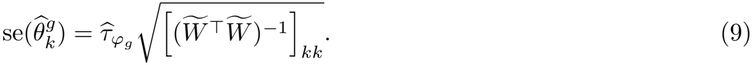

For analyses with *n* ≥ 25 biological samples, RiGHoR uses coefficient-based inference from the fitted rank-regression model. In the two-group setting, the gene-level test statistic is 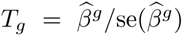, and the corresponding two-sided *p*-value is obtained using a *t* distribution with *n* − *d* degrees of freedom, *p_g_* = 2 {1–*T_t,n−d_* (|*T_g_*|)}, where *d* is the total number of parameters in the fitted model, including the intercept.

For analyses with smaller biological samples (*n <* 25), RiGHoR instead uses an likelihood-ratio test (LRT)-like nested-model test within the rank-regression framework. A reduced model excluding the primary variable of interest is compared with the corresponding full model, and evidence for differential expression is assessed from the improvement in model fit ^51;33;35^. Unlike a parametric LRT, in the rank-based framework, model fit is quantified using Jaeckel’s dispersion rather than a likelihood ^36;33^. The test therefore evaluates the reduction in Jaeckel’s dispersion between the reduced and full models, providing a rank-based analogue of likelihood-ratio testing ^51;33^. For each gene, the full model contains the primary variable of interest together with all covariates, whereas the reduced model excludes the primary variable of interest while retaining the same covariates. Let 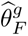 and 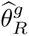 denote the rank-based coefficient estimates from the full and reduced models, respectively, and let 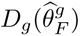 and 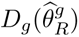 denote their corresponding minimum Jaeckel dispersion values. The

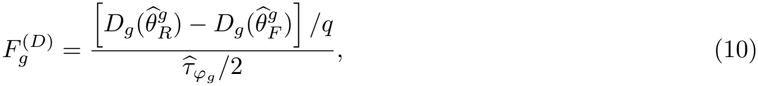

where *q* is the number of regression coefficients removed from the full model to obtain the reduced model. Under the null hypothesis, the statistic is compared with an *F* distribution with *q* and *n − d* degrees of freedom ^33^. The LRT-like test is analogous to the reduction in sum of squares test in classical linear regression, but measures the improvement in fit through the reduction in Jaeckel’s rank-based dispersion rather than through squared residuals ^35;33^. For this procedure, the gene-specific score function *φ_g_* is first selected using the adaptive procedure described above. The same selected score function is then used to fit both the reduced and full models, ensuring that the comparison reflects the contribution of the primary variable of interest under a common rank-scoring scheme. When the primary variable is binary, *q* = 1 and the test evaluates the same null hypothesis 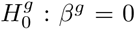. For multilevel exposures, *q* may exceed one, allowing the test to provide an overall test of the corresponding set of regression coefficients.

The use of two inference strategies in RiGHoR reflects a trade-off between the additional robustness of nested-model testing and computational efficiency. The LRT-like test requires fitting both a reduced and a full model for every gene, whereas the Wald-type procedure obtains inference directly from the fitted full model. Because repeated nested-model fitting across thousands of genes can substantially increase computational burden, RiGHoR limits the LRT-like procedure to smaller-sample settings. For larger sample sizes, RiGHoR instead uses Wald-type inference, which requires only the fitted full model and is therefore more computationally efficient. The threshold of *n* = 25 is an implementation choice used to balance these inferential and computational considerations.

Within each cell type, gene-level *p*-values obtained from the applicable inference procedure are adjusted for multiple testing using the Benjamini-Hochberg procedure ^52^ to control the FDR. Genes with adjusted *p*-values below a prespecified significance threshold, such as *α* = 0.05, are declared DEGs for that cell type.

## 3 Results

First, we describe the practical implementation of RiGHoR, including its input requirements, pseudobulk construction, preprocessing workflow, and model outputs (Section 3.1). Second, we describe the simulation framework and the different scenarios used to evaluate RiGHoR under realistic multi-sample sc/snRNA-seq settings (Section 3.2). Third, we present extensive simulation studies evaluating the statistical performance of RiGHoR and comparing it with cell-level and pseudobulk DE methods under null, two-group, multigroup, continuous-exposure and small sample settings (Section 3.3). Finally, we apply RiGHoR to a population-level AD snRNA-seq dataset to demonstrate its practical utility and to identify biologically relevant astrocyte-specific DE signals that are not readily detected by existing approaches (Section 3.4).

### 3.1 Implementation Details

RiGHoR is implemented as a rank-regression workflow for ctDE analysis in multi-sample sc/snRNA-seq studies. The method takes as input a raw gene-by-cell count matrix, celltype annotations, sample-level metadata, and covariates of interest, such as disease status, treatment condition, age, sex, or batch. For each cell type, raw counts are aggregated across cells from the same biological sample to construct a sample-level pseudobulk expression matrix. Lowly expressed genes are filtered within each cell type, and retained genes are normalized using TMM followed by a natural log transformation. Following preprocessing, RiGHoR fits a semiparametric rank-based regression model separately for each gene within each cell type. The model estimates the association between the primary variable of interest and gene expression while allowing adjustment for additional covariates. For each gene, RiGHoR returns a effect estimate, a p-value, and a multiple-testing adjusted p-value. RiGHoR is designed to be flexible with respect to study design. Although the primary analyses in this study focus on case-control comparisons, the regression framework can also accommodate multi-group exposures, continuous phenotypes, and additional covariates. This allows RiGHoR to be applied across a broad range of multi-sample sc/snRNA-seq study designs while retaining the sample-level structure of pseudobulk analysis.

### 3.2 Simulation Strategy and Settings

We evaluated the performance of RiGHoR for DE analysis using simulated multi-sample scRNA-seq data and compared it against a range of widely used methods. These included pseudobulk-based approaches such as edgeR ^27^, DESeq2^28^, voomByGroup ^18^, the Wilcoxon rank-sum test ^37^, and dearseq ^30^, as well as methods that directly model single-cell data, namely MAST ^15^, muscat ^7^, IDEAS ^17^ and NEBULA ^16^. A detailed description of these methods is provided in supplementary materials (Section 1.1). The simulated datasets were generated using the `SplatPop` ^53^ framework from the splatter ^54^ R package, which enables realistic modeling of both population-level and sample-level variability in scRNA-seq data. To reflect realistic data characteristics, simulation parameters were estimated from a reference dataset derived from the ROSMAP cohort, specifically from microglia cells in the angular gyrus region. Model performance was evaluated using type-I error rate under null simulations, FDR, statistical power, and runtime. Detailed definitions of these performance metrics are provided in the supplementary materials (Section 1.2). Simulations were designed to reflect key features of multi-sample sc/snRNA-seq DE studies. For the main simulation results, each simulated dataset contained 10,000 genes, with 10% of genes generated as truly differentially expressed, 5% of samples with outliers and a fold-change of 2. We considered three sample-size settings, with *n* = 28, 36, and 48 biological samples. To assess the effect of cells per sample, we considered 200 and 500 cells per sample in the main analysis. Within each setting, the actual number of cells varied across samples; for example, in the 200 cells per sample setting, each sample contained approximately 150-300 cells. Counts were generated from two outcome distributions: negative binomial (NB) and Conway-Maxwell-Poisson (CMP). These settings allowed us to evaluate performance under a commonly used RNA-seq count model and an alternative distribution with different mean-variance behavior. For the main two-group DE simulations, we focused on settings with group heteroscedasticity. Group proportions (case/control) were varied to represent balanced and moderately imbalanced comparisons, with 50%/50% and 30%/70% group splits. These scenarios were selected to evaluate whether RiGHoR maintains calibrated inference and statistical power under realistic variation in sample size, cells per sample, group balance, outcome distribution, and unequal variability across phenotypic groups. In addition to the two-group simulations, we evaluated RiGHoR in more complex study designs. Multi-group simulations were performed using three phenotypic groups under both equal and unequal group proportions. We also considered continuous-exposure simulations generated using the Hierarchicell ^55^ simulator, in which the primary variable of interest was specified as a continuous rather than a categorical group label. These analyses were included to assess whether the regression-based framework of RiGHoR generalizes beyond binary case-control comparisons. Null simulations were performed to evaluate type-I error control in the absence of true DE. These simulations used the same overall data-generating framework but without introducing phenotype-associated expression effects. Additional simulation scenarios, including settings with zero inflation, 1000 cells per sample, and settings without group heteroscedasticity, are reported in the supplementary materials (Section 2). A summary of all simulation settings evaluated is provided in STable. 1.

### 3.3 Simulation Results

We evaluated RiGHoR across a broad range of simulation settings designed to assess both error-rate calibration and the ability to detect ctDE. Simulations varied the number of samples, cells per sample, group balance, zero inflation, outcome distribution, and group heteroscedasticity. All simulations contained 10,000 genes with 10% truly differentially expressed genes and a fold-change of 2. We first examined behavior under the null, followed by two-group DE, multigroup comparisons, continuous-exposure and small sample settings.

We first evaluated type-I error under the null simulations, where no genes were differentially expressed. Across the simulation settings shown in Figure. 2, RiGHoR maintained type-I error below or close to the nominal 0.05 level across biological sample sizes and remained well calibrated under both balanced and imbalanced group proportions. Increasing the number of biological samples did not lead to type-I error inflation. This behavior was also maintained as the number of cells per sample increased from 200 to 500, suggesting that RiGHoR inference remained stable across differences in the amount of cell-level information contributing to each pseudobulk sample. The competing methods showed more heterogeneous calibration patterns. edgeR was generally highly conservative across the examined settings, with type-I error rates close to zero in several scenarios. Wilcoxon and DESeq2 were also typically conservative, particularly at smaller sample sizes, although their type-I error rates increased somewhat as the number of biological samples increased. In contrast, dearseq frequently exceeded the nominal 0.05 level and showed some of the largest type-I error rates among the evaluated methods, with inflation becoming particularly apparent in settings with larger numbers of cells per sample and unequal group proportion. voomByGroup generally remained close to or slightly below the nominal level, whereas muscat, MAST, IDEAS, and NEBULA showed greater variability across simulation conditions and exceeded 0.05 in several settings, especially under unequal group proportion. Overall, RiGHoR provided a favorable compromise between the strong conservativeness observed for some methods and the type-I error inflation observed for others, maintaining stable calibration across changes in biological sample size, cells per sample, and group balance. Additional null simulations covering other combinations of zero inflation, outcome distribution, group heteroscedasticity, cells per sample, and group imbalance are provided in SFigure. 1-8.

**Figure 2:**
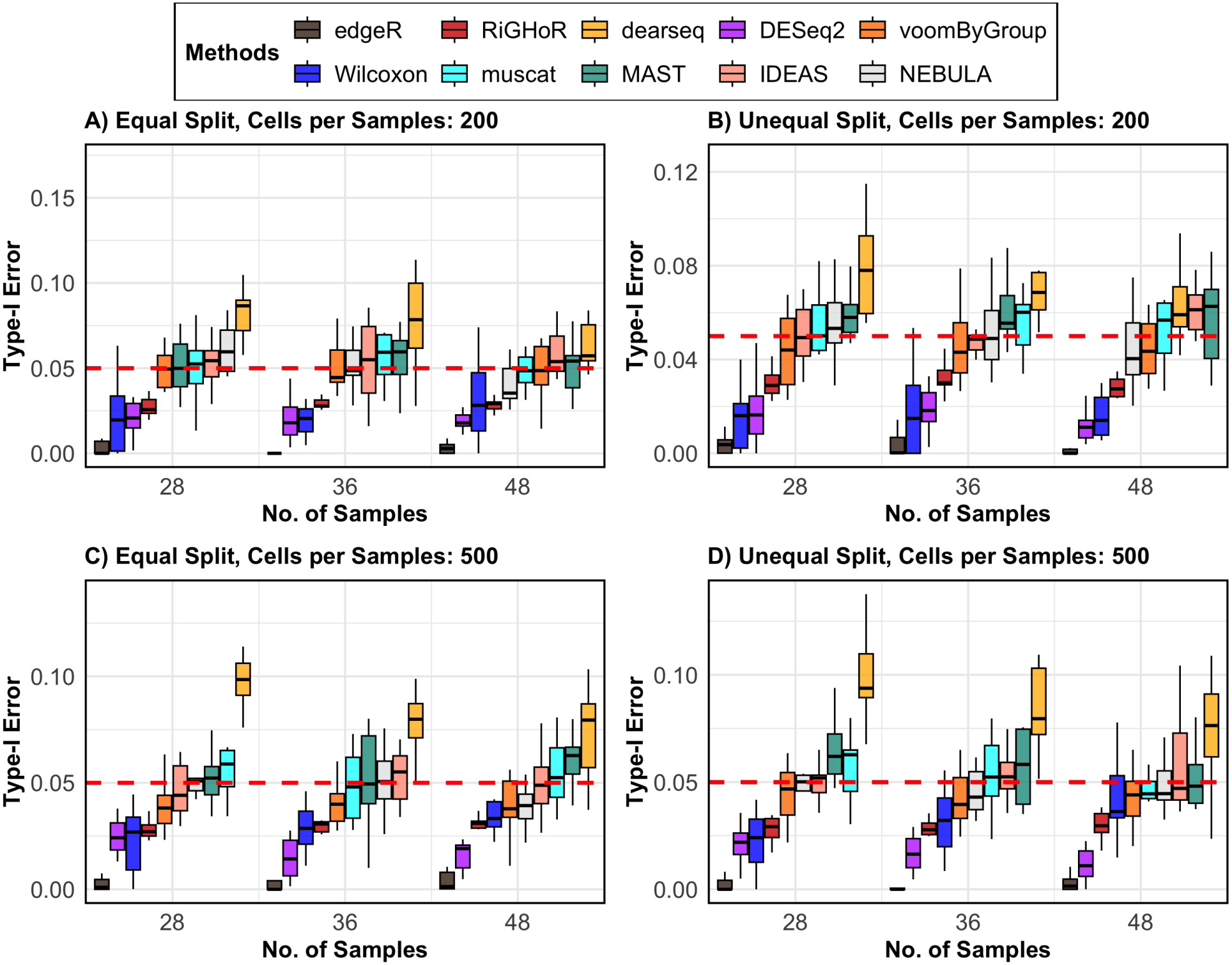
RiGHoR maintains stable type-I error control across simulation settings. This panel plot shows the type-I error rate (y-axis) for RiGHoR and competing methods when no genes are truly differentially expressed, with 10,000 genes simulated in each dataset. These simulations were generated from a negative binomial outcome distribution, with group heteroscedasticity present and no additional zero inflation. Panels A and B show results with approximately 200 cells per sample under equal (50%/50%) and unequal group split (70%/30%), respectively, while Panels C and D show the corresponding results with 500 cells per sample. Within each panel, results are shown for biological sample sizes of *n* = 28, 36, and 48. The dashed red line denotes the nominal type-I error rate of 0.05. Methods with boxplots near or below this threshold exhibit appropriate or conservative false-positive control, whereas methods with boxplots consistently above the line show type-I error inflation.

We next considered the standard two-group setting with 10% true DE. Across the simulation scenarios in Figure. 3 and 4, RiGHoR showed a favorable balance between FDR control and statistical power. Power increased consistently with the number of biological samples, with lower power at *n* = 28 and substantial gains at *n* = 36 and *n* = 48. Importantly, these gains in power were not accompanied by FDR inflation, indicating that RiGHoR benefited from additional samples while maintaining calibrated inference. Group balance had a clear effect on detection power. Under balanced 50%-50% group proportions, most methods achieved higher power, whereas unequal group proportion reduced power because fewer biological samples were available in the smaller phenotype group. RiGHoR remained comparatively stable under group imbalance and continued to provide strong power while maintaining FDR near the nominal level. The number of cells per sample also influenced performance. When approximately 200 cells contributed to each pseudobulk sample, power was generally lower than in settings with larger numbers of cells per sample, particularly at smaller biological sample sizes. Increasing the number of cells per sample improved detection power, although the effect of increasing samples was more pronounced. The competing methods exhibited a range of power-FDR trade-offs. DESeq2 and Wilcoxon generally maintained conservative FDR estimates, but their power was lower than that of RiGHoR, particularly at smaller and intermediate biological sample sizes. edgeR, muscat, MAST, IDEAS, and NEBULA showed comparatively lower power in several settings, with FDR performance varying across sample size and group proportion. dearseq achieved moderate power but showed FDR inflation above the nominal 0.05 level in several scenarios. voomByGroup generally showed more moderate power and was better calibrated in some settings, although its power remained below that of RiGHoR. Group imbalance tended to highlight differences among methods, with several approaches either losing power or exhibiting greater FDR variability as the number of samples in the smaller group decreased. Overall, RiGHoR provided consistently high power relative to the competing approaches while retaining stable FDR control across changes in biological sample size, group balance, and cells per sample. The broader two-group simulations additionally evaluated zero inflation, NB and CMP outcome distributions, and the presence or absence of group heteroscedasticity. Across these conditions, RiGHoR remained well calibrated while retaining competitive power, consistent with its semiparametric rank-based formulation and reduced dependence on a specific parametric count likelihood. Additional two-group results for the remaining combinations of cells per sample, group proportions, zero inflation, NB and CMP outcome distributions, and heteroscedasticity are shown in SFigure. 9-24.

**Figure 3:**
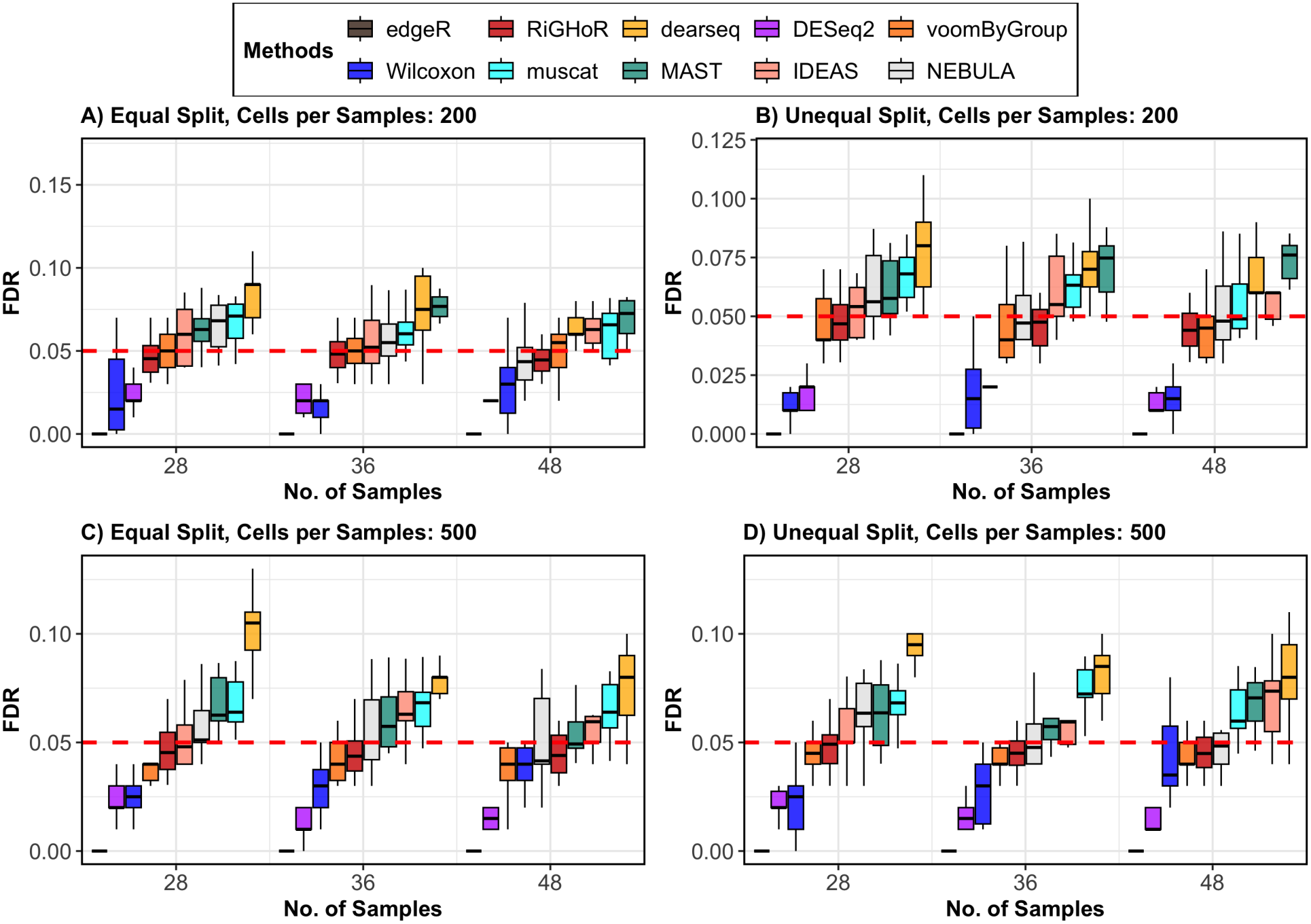
RiGHoR maintains favorable FDR control across sample sizes, number of cells and group proportions. This panel plot summarizes the performance of RiGHoR and competing methods under two-group differential expression simulations with 10,000 genes, 10% truly differentially expressed genes (DEGs), and a fold-change of 2. These simulations were generated from a negative binomial outcome distribution, with group heteroscedasticity present and no additional zero inflation. Panels A and B show results with approximately 200 cells per sample under equal (50%/50%) and unequal group split (70%/30%), respectively, while Panels C and D show the corresponding results with 500 cells per sample, across biological sample sizes of *n* = 28, 36, and 48. Boxplots summarize performance across simulation replicates for each method. The dashed red line denotes the nominal FDR level of 0.05, with values near or below this threshold indicating appropriate or conservative false discovery control.

**Figure 4:**
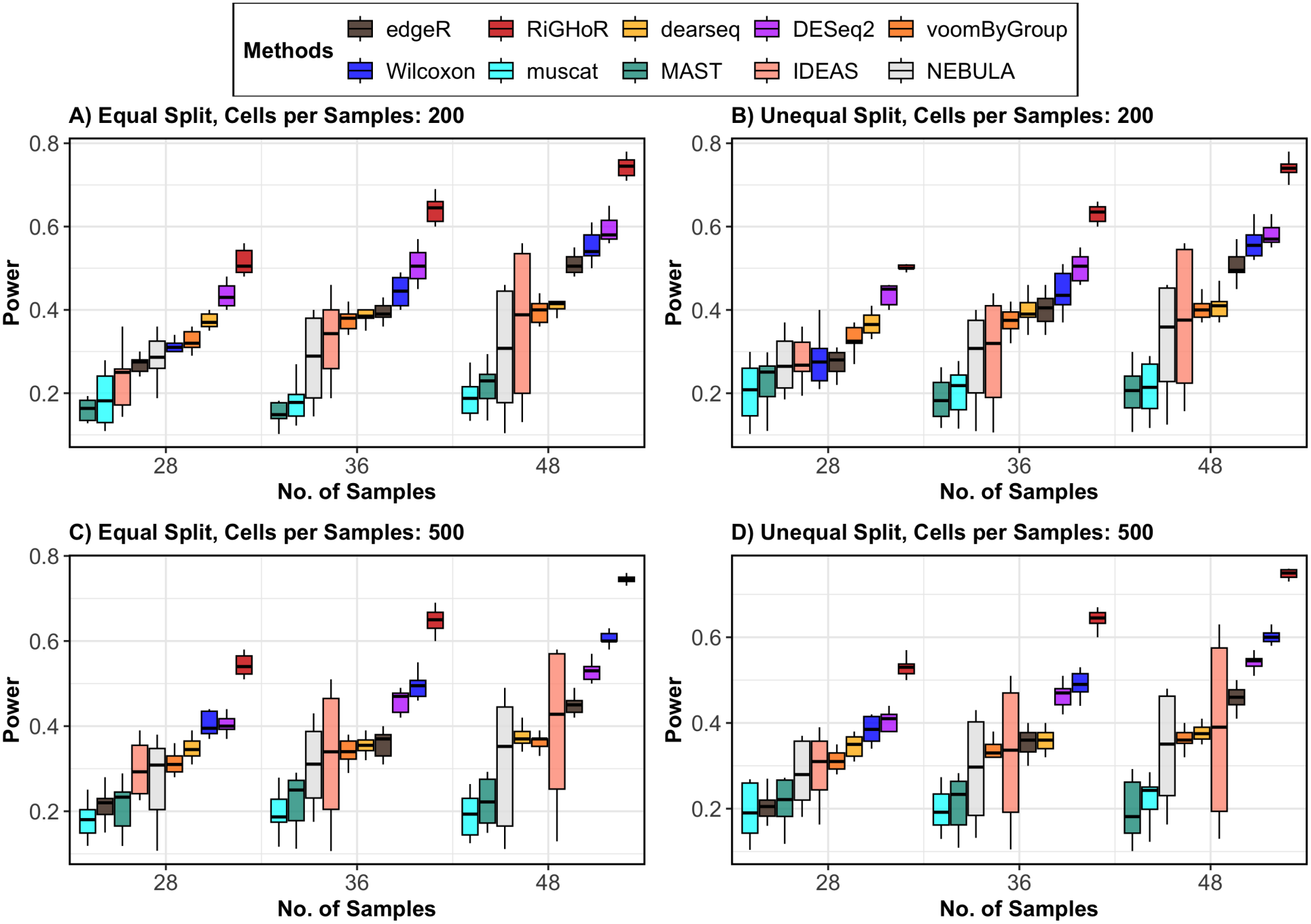
RiGHoR achieves strong statistical power across sample sizes, number of cells and group proportions. This panel plot summarizes the performance of RiGHoR and competing methods under two-group differential expression simulations with 10,000 genes, 10% truly differentially expressed genes (DEGs), and a fold-change of 2. These simulations were generated from a negative binomial outcome distribution, with group heteroscedasticity present and no additional zero inflation. Panels A and B show results with approximately 200 cells per sample under equal (50%/50%) and unequal group split (70%/30%), respectively, while Panels C and D show the corresponding results with 500 cells per sample, across biological sample sizes of *n* = 28, 36, and 48. Boxplots summarize performance across simulation replicates for each method. Higher power indicates greater sensitivity for detecting truly DEGs.

We further evaluated RiGHoR in settings involving more than two biological groups. Because equal group proportion requires the total number of samples to be divisible across groups, the multigroup simulations used biological sample sizes of *n* = 27, 36, and 48. Results for equal and unequal group proportions are shown in Figure. 5. For these analyses, we focused only on the pseudobulk approaches. The single-cell methods were not carried forward to the multigroup and subsequent simulation settings because their performance in the preceding two-group analyses was generally less favorable, with either reduced power, unstable FDR control, or both. This pattern is consistent with previous benchmarking studies of multi-sample scRNA-seq differential expression, which have generally found that pseudobulk approaches provide more reliable error-rate control and favorable overall performance compared with cell-level methods ^9;8;14^. We therefore restricted the remaining comparisons to methods that showed more reliable performance in the earlier simulations. The Wilcoxon rank-sum test was additionally excluded from the multigroup and continuous-exposure analyses because its standard two-sample formulation does not naturally accommodate more than two groups or continuous predictors. As in the two-group setting, statistical power increased with biological sample size for all methods, although the magnitude of the improvement differed substantially across approaches. RiGHoR showed the highest power across the three sample-size settings under both equal and unequal group proportion, with the largest power observed at *n* = 48. DESeq2 showed the next strongest power overall, but remained consistently below RiGHoR, while dearseq and voomByGroup achieved more moderate power. edgeR was comparatively conservative at the smaller sample sizes and showed lower power, although its performance improved as the number of biological samples increased. Unequal group proportion reduced power for most methods relative to the corresponding balanced setting, reflecting the smaller effective sample size available for comparisons involving underrepresented groups. RiGHoR was comparatively less affected by this imbalance and retained strong power as the number of biological samples increased. The methods also differed substantially in FDR control. RiGHoR maintained FDR below the nominal 0.05 level across the multigroup simulation settings while retaining high power. DESeq2 and edgeR were generally conservative, with FDR estimates below the nominal level, although this conservativeness was accompanied by reduced power. voomByGroup remained close to the nominal FDR threshold in most settings but achieved lower power than RiGHoR. In contrast, dearseq showed clear FDR inflation across both balanced and imbalanced multigroup scenarios, despite only moderate power. Overall, RiGHoR provided the most favorable combination of statistical power and FDR control among the methods retained for the multigroup comparison.

**Figure 5:**
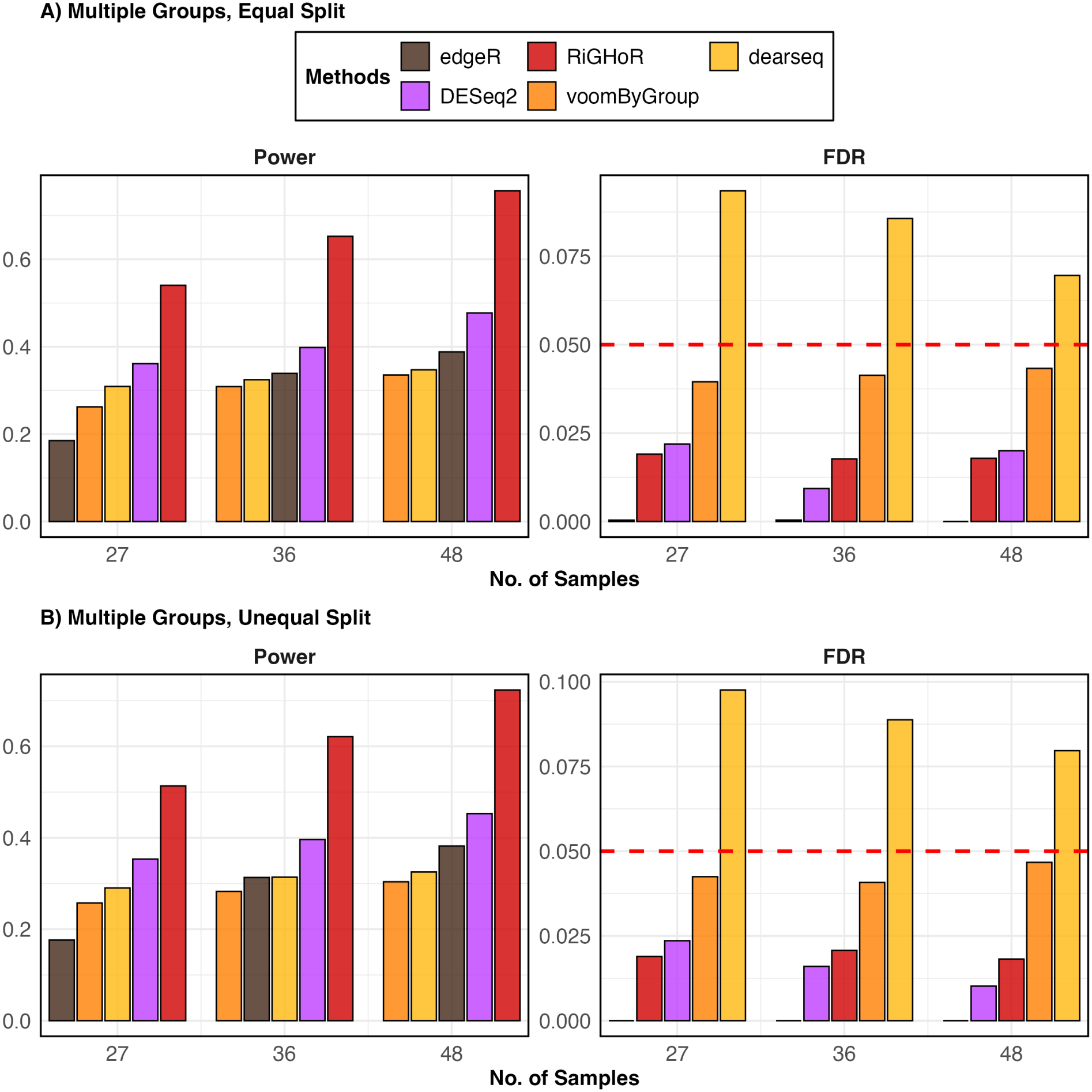
RiGHoR achieves strong power while maintaining favorable FDR control in multi-group settings. This panel plot summarizes statistical power and FDR for RiGHoR and competing pseudobulk methods in simulations involving more than two biological groups, with 10,000 genes, 10% truly differentially expressed genes, and a fold-change of 2. These simulations were generated from a negative binomial outcome distribution, with group heteroscedasticity present and no additional zero inflation. Panel A shows results under equal group split, whereas Panel B shows results under unequal group split. Within each panel, results are shown for biological sample sizes of *n* = 27, 36, and 48. The left subpanel shows power and the right subpanel shows FDR. Higher power indicates greater sensitivity for detecting truly differentially expressed genes, while lower FDR indicates better control of false discoveries. The dashed red line in the FDR panels denotes the nominal FDR level of 0.05. Single-cell methods were not included in these comparisons because their performance was less favorable in the preceding two-group simulations.

We next evaluated performance when the phenotype of interest was continuous rather than categorical. Power and FDR results are shown in Figure. 6. As in the categorical settings, RiGHoR showed increasing power as the number of biological samples increased from *n* = 28 to 36 and 48, while maintaining FDR below or close to the nominal 0.05 threshold across the examined sample sizes. This indicates that the rank-regression framework extends naturally beyond binary and multigroup comparisons and can detect expression changes associated with continuous exposures while retaining calibrated inference. The competing pseudobulk methods showed more variable power-FDR trade-offs. DESeq2 generally achieved relatively high power, particularly as the number of biological samples increased, but remained below RiGHoR across the simulation settings. voomByGroup showed moderate power with generally reasonable FDR control, whereas edgeR was more conservative and consequently had lower power, especially at smaller sample sizes. dearseq achieved competitive power in some settings but showed less stable FDR control, with inflation above the nominal level in several cases. As in the multigroup analyses, we focused on the pseudobulk methods for the continuous-exposure simulations because the single-cell methods showed less favorable performance in the preceding two-group comparisons, including reduced power, unstable FDR control, or both. Increasing sample size improved detection power for all methods, but the magnitude of this improvement differed across approaches. RiGHoR showed a particularly consistent increase in power without a corresponding increase in false discoveries, resulting in a favorable balance between sensitivity and FDR control across sample sizes.

**Figure 6:**
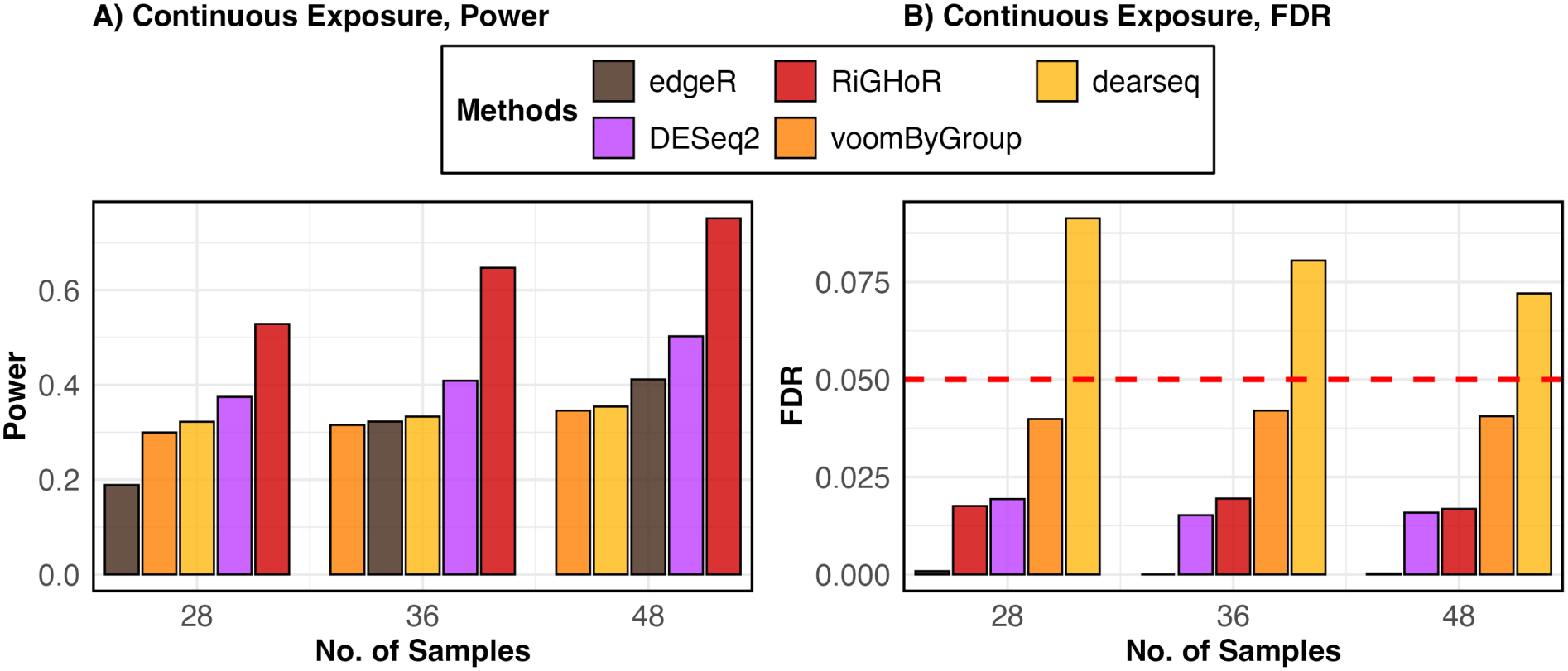
RiGHoR achieves strong power while maintaining favorable FDR control for continuous exposures. This figure summarizes the performance of RiGHoR and competing pseudobulk methods when the phenotype of interest is continuous rather than categorical, with 10,000 genes, 10% truly differentially expressed genes, and a fold-change of 2. These simulations were generated from a negative binomial outcome distribution, with group heteroscedasticity present and no additional zero inflation. Panel A shows statistical power and Panel B shows FDR across biological sample sizes of *n* = 28, 36, and 48. Higher power indicates greater sensitivity for detecting genes associated with the continuous exposure, while lower FDR indicates better control of false discoveries. The dashed red line in Panel B denotes the nominal FDR level of 0.05. Methods with FDR near or below this threshold provide appropriate or conservative false discovery control. Single-cell methods were not included in this comparison because their performance was less favorable in the preceding two-group simulations.

We also examined the performance of RiGHoR under small biological sample sizes (*n <* 25). These simulations considered *n* = 10, 16, and 20 biological samples, with equal group proportion, approximately 500 cells per sample, and 10,000 genes (Table 1). As described above, the comparison was restricted to the pseudobulk approaches. For these small-sample settings, RiGHoR used the LRT-like test described in the Methods, which compares reduced and full rank-regression models. At *n* = 10, performance was challenging for all methods. RiGHoR showed a type-I error of 0.06 and an FDR of 0.15, with 14% power, whereas DESeq2 and voomByGroup achieved higher power in this smallest-sample setting. As the number of biological samples increased, RiGHoR showed substantial gains in power, reaching 55% at *n* = 16 and 68% at *n* = 20, while maintaining type-I error and FDR at the nominal 0.05 level. At these sample sizes, RiGHoR achieved the highest power among the evaluated methods. DESeq2 also showed relatively strong power, with FDR decreasing from 0.12 at *n* = 10 to 0.04 at *n* = 20. voomByGroup, dearseq, and the Wilcoxon rank-sum test generally maintained type-I error and FDR near or below the nominal level but achieved lower power than RiGHoR at *n* = 16 and *n* = 20. edgeR was highly conservative with respect to type-I error and showed particularly low power, although its FDR was elevated at *n* = 10. Overall, these results indicate that inference becomes particularly challenging at very small biological sample sizes, while RiGHoR provides strong power together with increasingly well-calibrated error rates as the number of biological samples increases.

**Table 1:** RiGHoR provides favorable power and error-rate control in small-sample settings. This table summarizes the performance of RiGHoR and competing pseudobulk differential expression methods under small-sample simulation settings. The first column lists the evaluated methods. The remaining columns are grouped by biological sample size (*n* = 10, 16, and 20). Within each sample-size setting, performance is summarized using type-I error under the null simulations, statistical power for detecting truly differentially expressed genes, and false discovery rate (FDR). Higher power indicates greater sensitivity for detecting true differential expression, whereas type-I error and FDR values closer to or below the nominal 0.05 level indicate better error-rate control.

|  | *n* = 10 |  |  | *n* = 16 |  |  | *n* = 20 |  |  |
| Method | Type-I Error | Power | FDR | Type-I Error | Power | FDR | Type-I Error | Power | FDR |
|---|---|---|---|---|---|---|---|---|---|
| edgeR | 0 | 0 | 0.66 | 0 | 4% | 0 | 0 | 30% | 0 |
| DESeq2 | 0.04 | 43% | 0.12 | 0.03 | 48% | 0.06 | 0.03 | 53% | 0.04 |
| dearseq | 0.05 | 0 | 0 | 0.05 | 43% | 0.07 | 0.05 | 45% | 0.05 |
| voomByGroup | 0.05 | 0.25 | 0.03 | 0.05 | 36% | 0.04 | 0.05 | 39% | 0.03 |
| Wilcoxon | 0.03 | 0 | 0 | 0.05 | 40% | 0.04 | 0.05 | 48% | 0.02 |
| RiGHoR | 0.06 | 14% | 0.15 | 0.05 | 55% | 0.05 | 0.05 | 68% | 0.05 |

In addition to statistical performance, we compared the computational runtime of RiGHoR with the competing methods across biological sample sizes of *n* = 28, 36, and 48 (Figure. 7). Runtime differed substantially between pseudobulk and cell-level approaches. The competing pseudobulk methods were the fastest, with runtimes remaining below 0.2 minutes across all sample sizes. RiGHoR required moderately more computation, with runtimes of 0.90, 0.93, and 1.24 minutes at *n* = 28, 36, and 48, respectively, reflecting the additional rank-based fitting and adaptive gene-specific score selection. Nevertheless, RiGHoR remained substantially faster than the evaluated cell-level approaches. NEBULA required 7.50-12.01 minutes across the three sample sizes, while muscat and IDEAS required 42.34-72.59 and 59.10-140.34 minutes, respectively. MAST was the most computationally intensive method, with runtime increasing from 450.44 minutes at *n* = 28 to 772.19 minutes at *n* = 48. Although several pseudobulk approaches were faster than RiGHoR, RiGHoR provided a more favorable overall balance between computational efficiency and statistical performance, achieving stronger power while maintaining favorable FDR control across the simulation settings.

**Figure 7:**
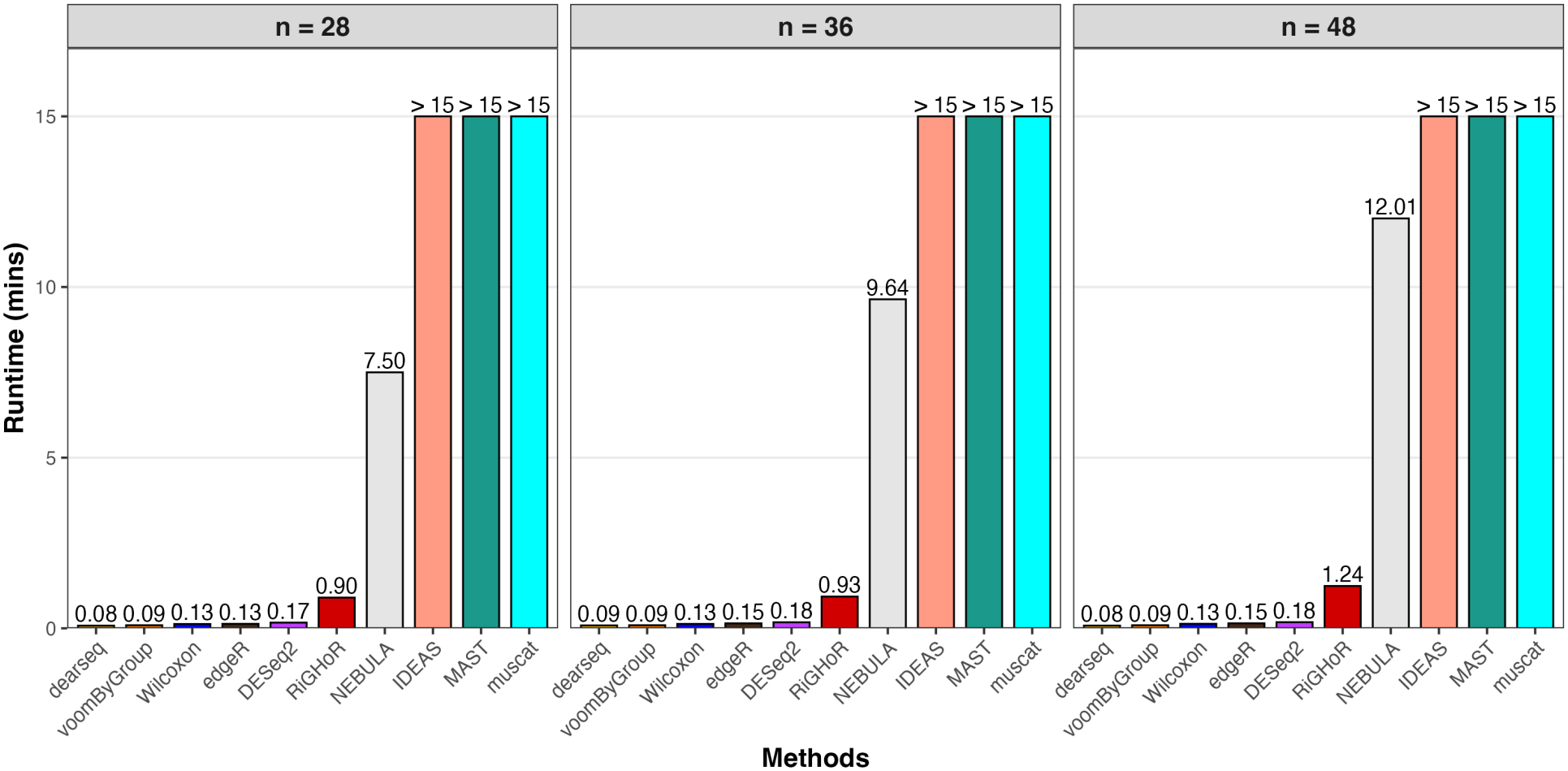
RiGHoR achieves computational scalability across increasing sample sizes. This figure compares the computational runtime of RiGHoR and competing differential expression methods across biological sample sizes of *n* = 28, 36, and 48. Runtime is shown in minutes for each method. The pseudobulk approaches, including edgeR, DESeq2, voomByGroup, dearseq, Wilcoxon, and RiGHoR, required substantially less computation than the evaluated cell-level approaches. RiGHoR completed the analyses in 0.90, 0.93, and 1.24 minutes at *n* = 28, 36, and 48, respectively, demonstrating only a modest increase in runtime as biological sample size increased. In contrast, the cell-level methods showed substantially longer runtimes, with NEBULA requiring 7.50-12.01 minutes, muscat 42.34-72.59 minutes, IDEAS 59.10-140.34 minutes and MAST 450.44-772.19 minutes across the evaluated sample sizes. Methods with runtimes exceeding 15 minutes are denoted as *>* 15.

In addition to power, FDR, and type-I error, we evaluated MCC and AUROC across the simulation scenarios. These complementary metrics assess overall classification and ranking performance, respectively, which are reported in the supplementary materials for the two-group simulations (SFigure. 25-40). Collectively, the simulation results demonstrate that RiGHoR provides favorable error-rate control and strong detection performance across categorical and continuous phenotypes, varying biological sample sizes, unequal group proportions, zero inflation, outliers, alternative count distributions, and group heteroscedasticity. RiGHoR also retained comparatively strong power in small-sample settings and remained computationally efficient relative to the cell-level approaches.

### 3.4 Re-analysis of population-level AD snRNA-seq data

To evaluate RiGHoR in a real population-level disease setting, we analyzed a subset of the Religious Orders Study and Rush Memory and Aging Project (ROSMAP) snRNA-seq dataset consisting of 46 biological samples (24 AD/22 Controls) with astrocyte profiles from the entorhinal region ^56^. For each sample, raw counts from annotated astrocytes were aggregated to construct pseudobulk expression profiles. Lowly expressed genes were filtered, and retained genes were normalized using TMM-normalized counts per million followed by a natural log transformation, consistent with the RiGHoR preprocessing workflow described above ^57^. DE analysis was then performed between AD and control samples. AD is a progressive neurodegenerative disorder characterized by widespread molecular and cellular alterations across multiple brain regions and cell types ^56;58^. We focused on the entorhinal region because it is among the earliest and most vulnerable brain regions affected during AD progression, with early accumulation of tau pathology and neuronal degeneration ^59^. We further focused on astrocytes because these cells play essential roles in neuronal support, metabolic and redox homeostasis, synaptic regulation, and inflammatory responses, and disease-associated astrocyte states have been increasingly implicated in AD and other neurodegenerative disorders ^60;61^. These biological characteristics make astrocytes in the entorhinal region a relevant setting for evaluating the ability of RiGHoR to detect celltype-specific transcriptional changes associated with AD.

In addition to analyzing the ROSMAP astrocyte data with RiGHoR, we performed comparative analyses using voomByGroup and the Wilcoxon rank-sum test. These methods were selected to provide complementary comparisons with key components of the RiGHoR framework. voomByGroup represents a pseudobulk regression approach that explicitly accounts for group-specific mean-variance relationships, whereas the Wilcoxon rank-sum test provides a distribution-free rank-based comparison. The number of astrocyte-specific DEGs identified in the AD versus control comparison varied substantially across methods. RiGHoR identified 103 DEGs (Figure. 8A), compared with 70 genes detected by voomByGroup, whereas the Wilcoxon rank-sum test identified no significant genes. Among the genes identified by RiGHoR, 71 were not detected by either voomByGroup or the Wilcoxon rank-sum test. The top 10 uniquely identified DEGs by RiGHoR and their corresponding effect sizes are shown in Figure. 8C. To assess the biological relevance of these uniquely identified genes by RiGHoR, we examined them with prior relevance to AD or AD-related cellular pathways. Among these genes, *MAOB* was uniquely detected by RiGHoR and has been linked to AD through amyloid-*β* production. *MAOB* was also associated with reactive oxygen species metabolic processes, which are relevant to oxidative stress, amyloid aggregation, and tau phosphorylation^62^. RiGHoR also uniquely identified *UNC5B*, a gene with reported links to neuronal death and blood-brain barrier disruption, and enriched in netrin-activated signaling, a pathway involved in axon guidance and synaptic integrity ^63^. In addition to genes with established or moderate AD relevance, RiGHoR identified candidate genes connected to biological processes implicated in neurodegeneration. *SEC22A* is not a canonical AD-associated gene, but its role in vesicle trafficking, membrane fusion, and autophagy suggests a plausible connection to proteostasis and endosomal-lysosomal dysfunction, both of which are relevant to AD pathophysiology^64;65^. *PLPPR2* was also uniquely detected by RiGHoR and belongs to a phospholipid phosphatase-related family involved in neuronal growth, axon guidance, and synaptic transmission, processes affected during AD progression ^66;67^.

**Figure 8:**
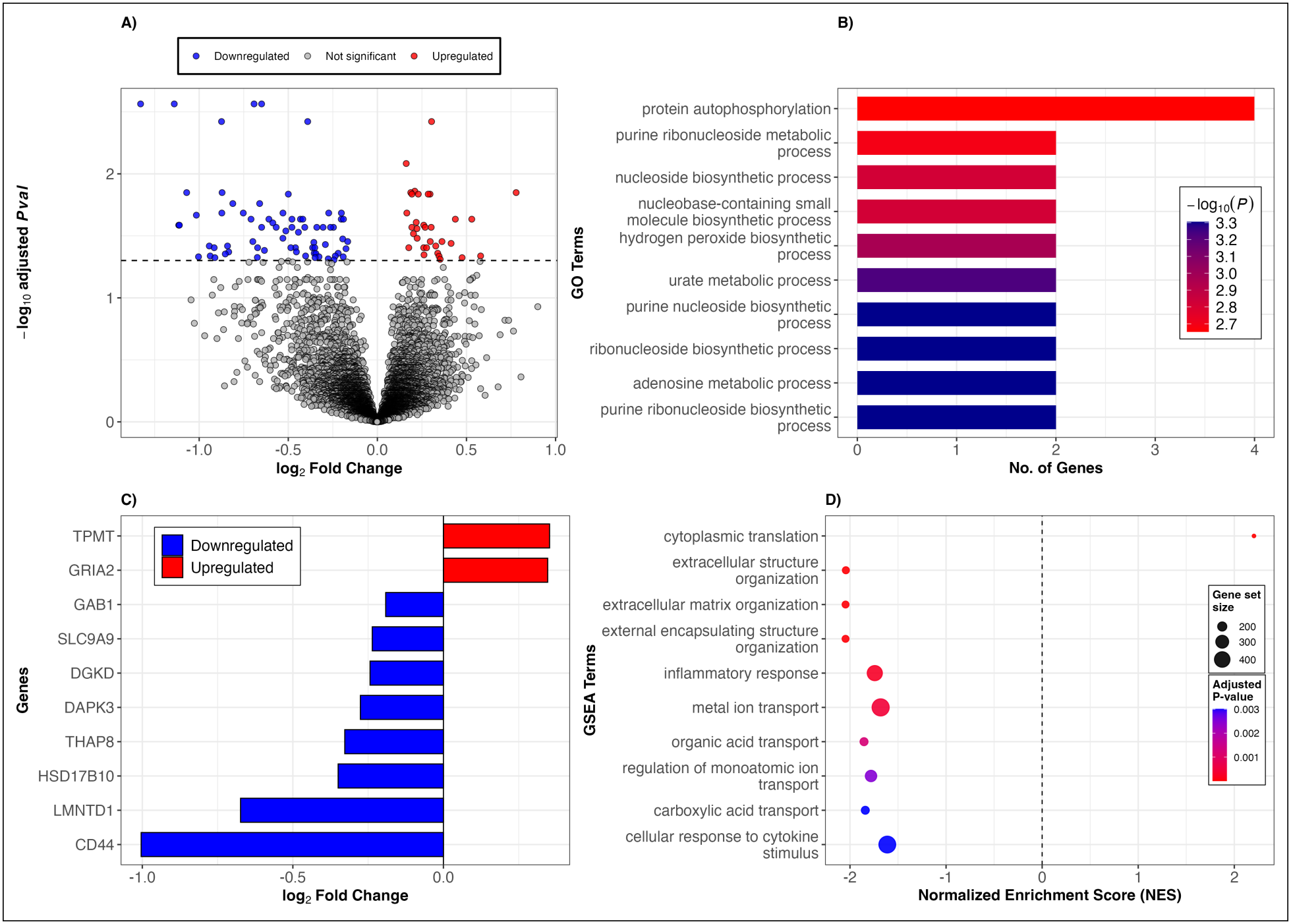
RiGHoR identifies astrocyte-specific differential expression signals and biologically relevant pathways in Alzheimer’s disease. This panel plot summarizes the differential expression (DE) and pathway-level findings obtained using RiGHoR in astrocytes from the entorhinal region. Panel A shows a volcano plot of RiGHoR DE results, with the estimated log_2_ fold change on the x-axis and −log_10_ adjusted p-value on the y-axis. Significantly upregulated and downregulated genes are shown in red and blue, respectively, while non-significant genes are shown in gray; the dashed horizontal line denotes the FDR significance threshold of 0.05. Panel B shows Gene Ontology (GO) Biological Process enrichment analysis of the 71 genes uniquely identified by RiGHoR. Bar length indicates the number of RiGHoR-specific genes associated with each GO term, and color represents the corresponding enrichment p-value. Panel C shows the estimated log_2_ fold changes for the top 10 RiGHoR-specific differentially expressed genes, with positive and negative values indicating higher and lower expression in Alzheimer’s disease, respectively. Panel D shows pre-ranked Gene Set Enrichment Analysis performed using all genes tested by RiGHoR. The x-axis represents the normalized enrichment score (NES), point size indicates gene-set size, and color represents the adjusted p-value. Positive and negative NES values indicate enrichment toward opposite ends of the RiGHoR-ranked gene list.

To further characterize the biological relevance of genes uniquely identified by RiGHoR, we performed Gene Ontology (GO) Biological Process enrichment analysis on the 71 RiGHoR-specific genes ^68;69^ (See supplementary materials section 1.3 for more details). Enriched terms included protein autophosphorylation, purine and ribonucleoside metabolic and biosynthetic processes, hydrogen peroxide biosynthetic processes, and urate metabolism (Figure. 8B). Several of these processes have established connections to AD biology. Dysregulated protein kinase activity and abnormal phosphorylation of tau are central features of AD pathology, providing a potential link between enrichment of protein autophosphorylation and disease-associated signaling alterations ^70^. Purine metabolism is also altered in AD brain tissue, with changes in adenosine, guanosine, hypoxanthine, and related purine metabolites reported across different stages and cortical regions of the disease ^71^. Urate, the end product of purine metabolism, has antioxidant properties and has been investigated in relation to oxidative stress and AD, although its precise role in disease remains complex ^72^. Consistent with these metabolic findings, enrichment of hydrogen peroxide-related processes is also relevant to the well-established role of reactive oxygen species and oxidative stress in amyloid-*β* toxicity and AD pathogenesis ^73^.

We additionally performed pre-ranked Gene Set Enrichment Analysis (GSEA) using all genes tested by RiGHoR, thereby evaluating coordinated expression changes across the complete ranked gene list rather than restricting the analysis to genes passing a significance threshold ^74^. The analysis identified positive enrichment of cytoplasmic translation, while extracellular matrix and extracellular structure organization, inflammatory response, metal ion transport, and cellular response to cytokine stimulus were among the gene sets enriched toward the opposite end of the ranked distribution (Figure. 8D). These pathways are also closely connected to AD biology. Alterations in ribosomal function and protein synthesis have been reported early in AD and may contribute to impaired proteostasis ^75^. Extracellular matrix remodeling and inflammatory signaling are prominent components of the reactive astrocyte response in AD, with astrocytes contributing to cytokine signaling, neuroinflammation, and remodeling of the extracellular environment^76;77^. Metal ion homeostasis is similarly disrupted in AD, where altered iron, copper, and zinc regulation has been linked to oxidative stress, amyloid-*β* aggregation, and tau pathology^78^. Together, these analyses indicate that the transcriptional signals identified by RiGHoR are connected to multiple biological processes previously implicated in AD. These findings demonstrate the practical utility of RiGHoR in population-level snRNA-seq data and suggest that its additional discoveries capture biologically interpretable celltype-specific transcriptional changes relevant to AD.

## 4 Discussion

In this study, we introduced RiGHoR, a semiparametric framework for identifying celltype-specific differentially expressed genes in multi-sample sc/snRNA-seq studies. Methodologically, RiGHoR combines celltype-specific pseudobulk aggregation with rank-based regression, allowing DE to be evaluated across biological samples within each cell type while adjusting for covariates. Unlike fully parametric approaches, RiGHoR does not require gene expression to follow a prespecified parametric distribution. Instead, coefficient estimation is based on residual ranks, reducing sensitivity to outliers and departures from standard distributional assumptions ^36;33^. RiGHoR further incorporates adaptive gene-specific score functions to accommodate differences in residual distributional shape ^49^ and is designed to provide stable inference when expression variability differs across biological groups. Together, these features address several limitations relevant to existing cell-level and pseudobulk DE approaches, including restrictive distributional assumptions, sensitivity to outliers, and group heteroscedasticity ^19;25;18^ (Table 2).

**Table 2:**
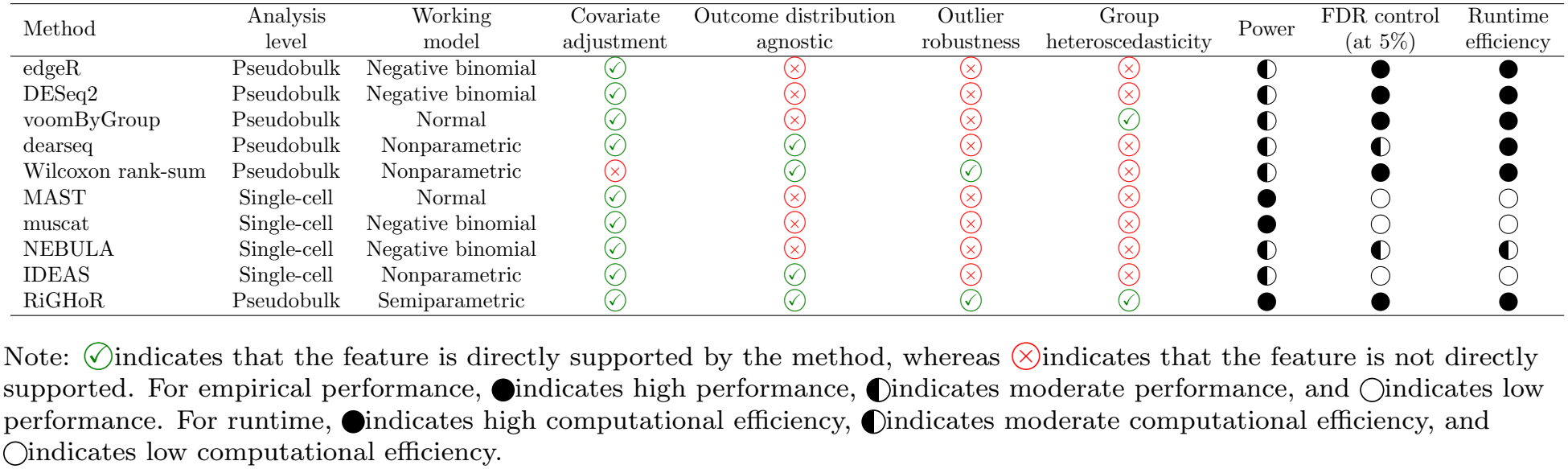
Summary of methodological characteristics and performance of RiGHoR and competing differential expression methods.

| Method | Analysis level | Working model | Covariate adjustment | Outcome distribution agnostic | Outlier robustness | Group heteroscedasticity | Power | FDR control (at 5%) | Runtime efficiency |
|---|---|---|---|---|---|---|---|---|---|
| edgeR | Pseudobulk | Negative binomial | ✓ | ⊗ | ⊗ | ⊗ | ◐ | ● | ● |
| DESeq2 | Pseudobulk | Negative binomial | ✓ | ⊗ | ⊗ | ⊗ | ◐ | ● | ● |
| voomByGroup | Pseudobulk | Normal | ✓ | ⊗ | ⊗ | ✓ | ◐ | ● | ● |
| dearseq | Pseudobulk | Nonparametric | ✓ | ✓ | ⊗ | ⊗ | ◐ | ◐ | ● |
| Wilcoxon rank-sum | Pseudobulk | Nonparametric | ⊗ | ✓ | ✓ | ⊗ | ◐ | ● | ● |
| MAST | Single-cell | Normal | ✓ | ⊗ | ⊗ | ⊗ | ● | ○ | ○ |
| muscat | Single-cell | Negative binomial | ✓ | ⊗ | ⊗ | ⊗ | ● | ○ | ○ |
| NEBULA | Single-cell | Negative binomial | ✓ | ⊗ | ⊗ | ⊗ | ◐ | ◐ | ◐ |
| IDEAS | Single-cell | Nonparametric | ✓ | ✓ | ⊗ | ⊗ | ◐ | ○ | ○ |
| RiGHoR | Pseudobulk | Semiparametric | ✓ | ✓ | ✓ | ✓ | ● | ● | ● |

Note: ✓indicates that the feature is directly supported by the method, whereas ⊗indicates that the feature is not directly supported. For empirical performance, ●indicates high performance, ◐indicates moderate performance, and ○indicates low performance. For runtime, ●indicates high computational efficiency, ◐indicates moderate computational efficiency, and ○indicates low computational efficiency.

Given the growing use of pseudobulk approaches for DE analysis in multi-sample sc/snRNA-seq studies ^9;8;11;14^, RiGHoR offers several practical advantages for studies in which gene expression characteristics vary across genes and biological groups. First, RiGHoR does not require the researcher to specify a particular parametric distribution for gene expression, making the same framework applicable across genes with different residual distributional shapes. Second, its adaptive rank-based procedure allows the score function to vary across genes according to residual characteristics, rather than imposing a single estimation strategy on all genes. Third, the use of rank-based estimation reduces sensitivity to outliers and is designed to provide stable inference when expression variability differs across biological groups. Fourth, the regression formulation accommodates covariate adjustment and supports binary, multigroup, and continuous exposures within the same modeling framework. Finally, because RiGHoR models pseudobulk profiles rather than individual cells, it can substantially reduce computational burden and runtime, particularly in studies with large numbers of profiled cells. RiGHoR is implemented as an open-source R package to facilitate its application to multi-sample sc/snRNA-seq studies.

The extensive simulation studies conducted in this study provide empirical support for the statistical validity and robustness of RiGHoR. Under null simulations, RiGHoR consistently maintained type-I error close to or below the nominal 5% level across changes in sample size, cells per sample, and group proportion, indicating stable calibration across a range of multi-sample sc/snRNA-seq settings. Across DE simulations, RiGHoR maintained favorable FDR control while achieving consistently strong statistical power under varying sample sizes, group proportions, outcome distributions, and group heteroscedasticity. Power increased as the number of samples increased, with these gains occurring without a corresponding increase in false discoveries. Increasing the number of cells per sample also improved detection performance, although gains associated with additional samples were generally more pronounced. Additional simulations with fewer than 25 biological samples showed that RiGHoR maintained favorable power relative to the competing pseudobulk approaches, although FDR was elevated in the most challenging small-sample settings and improved as sample size increased. Importantly, RiGHoR retained favorable performance not only for standard two-group comparisons but also for multigroup and continuous-exposure settings. To our knowledge, previous methodological studies of commonly used multi-sample sc/snRNA-seq DE approaches have generally evaluated performance under only a subset of these study designs, rather than examining two-group, multigroup, and continuous-exposure settings together within a single simulation study. The evaluation presented here therefore provides a broader assessment of the ability of RiGHoR to support celltype-specific DE inference across different forms of biological exposures and study designs.

Comparisons with existing DE methods further placed these performance patterns in the context of currently available approaches. In the simulation settings considered here, several competing methods showed either conservative behavior with reduced power or less stable FDR control under more challenging conditions. edgeR ^27^ and DESeq2^28^ were generally well controlled but tended to be conservative in several settings, particularly at smaller biological sample sizes, whereas dearseq^30^ showed FDR inflation in a number of the settings considered here. The evaluated cell-level approaches also displayed greater variability in calibration and generally lower or less consistent power across the two-group simulations. Among the competing methods, voomByGroup ^18^ provided a particularly relevant comparison because it was specifically developed to address group heteroscedasticity in pseudobulk scRNA-seq data. voomByGroup models group-specific variability through separate mean-variance trends, whereas RiGHoR uses semiparametric rank-based estimation with adaptive gene-specific score functions. In the simulation settings considered here, RiGHoR consistently achieved higher power than voomByGroup while maintaining favorable FDR control. This pattern was observed across changes in biological sample size, group proportion, cells per sample, outcome distribution and group heteroscedasticity. From a computational perspective, pseudobulk approaches such as edgeR, DESeq2, dearseq, voomByGroup and RiGHoR generally require less computation because modeling is performed on sample-level aggregated profiles, whereas cell-level methods such as MAST ^15^ and muscat ^7^ operate on expression measurements from large numbers of individual cells and therefore incur greater computational cost.

Application of RiGHoR to population-level AD snRNA-seq data further demonstrated its practical utility in a real multi-sample setting. In astrocytes from the entorhinal region, RiGHoR identified a larger number of DEGs than the comparison methods and identified additional genes that were not detected by voomByGroup or the Wilcoxon rank-sum test. These included *MAOB* and *UNC5B*, which have previously been implicated in biological processes relevant to AD ^62;63^. Additional RiGHoR-specific genes, including *SEC22A* and *PLPPR2*, were associated with processes involving vesicle trafficking, autophagy, axon guidance, and synaptic regulation ^64–67^. At the pathway level, GO and GSEA analyses further implicated processes related to oxidative stress, purine metabolism, protein phosphorylation, inflammatory signaling, extracellular matrix organization, translational regulation, and metal ion homeostasis, several of which have established roles in AD pathophysiology ^70–73;75–77^. Together, these findings support the biological plausibility of the signals identified by RiGHoR and illustrate its potential for generating celltype-specific hypotheses from population-level snRNA-seq data. At the same time, because the true DE status of genes in real data is unknown, RiGHoR-specific findings should be interpreted as candidate disease-associated signals that require further biological and experimental validation.

Despite its favorable overall performance, RiGHoR has limitations that should be considered when applying the method. RiGHoR showed reduced power in settings with small numbers of samples (*n <*= 20) and extreme group imbalance (90% controls and 10% cases) (STable. 2). These effects were most pronounced when relatively few samples contributed information to one of the comparison groups, resulting in reduced power and less stable FDR control. Accordingly, power and FDR control improved as the total number of samples increased or as the group proportions became less extreme, because both changes increased the amount of information available for estimating phenotype-associated expression differences. These findings help define the settings in which RiGHoR is expected to perform most effectively, as well as those in which its performance may be limited, and provide practical guidance for researchers applying RiGHoR.

## Availability of Data and Materials

The ROSMAP snRNA-seq data analyzed in this study is available from the AD Knowledge Portal. Restrictions apply to the availability of these data, which were used under license for this study. Data is available from https://www.synapse.org/Synapse:syn52293442 with permission from the AD Knowledge Portal. Code for RiGHoR, simulations, and comparisons of methods identifying differential expression are available on GitHub at https://github.com/QuireMatics/RiGHoR. The source code is licensed under an MIT License.

## Acknowledgments

This research was supported in part by Lilly Endowment, Inc., through its support for the Indiana University Pervasive Technology Institute. The results published here are in whole or in part based on data obtained from the AD Knowledge Portal (https://adknowledgeportal.org/). Study data were generated from postmortem brain tissue provided by the ROSMAP cohort at Rush Alzheimer’s Disease Center, Rush University Medical Center, Chicago. This work was supported in part by the Cure Alzheimer’s Fund, NIH grants AG058002, AG062377, NS110453, NS115064, AG062335, AG074003, NS127187, MH119509, HG008155 (M.K.), RF1AG062377, RF1 AG054321, RO1 AG054012 (L.-H.T.) and the NIH training grant GM087237 (to C.A.B.). ROSMAP is supported by P30AG10161, P30AG72975, R01AG15819, R01AG17917. U01AG46152, U01AG61356.

