## Supplementary Materials for "RiGHoR: A Robust Statistical Framework for Detecting Celltype-specific gene expression alteration in Multi-sample Single-cell Studies"


#### Contents



| | | |
|---|---|---|
| **1** | **Supplementary Text** | **2** |
| 1.1 | Details of Statistical Models | 2 |
| 1.2 | Evaluation Metrics | 4 |
| 1.3 | Functional Annotation | 5 |
| 1.4 | Construction of Figure 1 | 5 |
| **2** | **Supplementary Figures** | **6** |
| **3** | **Supplementary Tables** | **46** |

### 1 Supplementary Text

#### 1.1 Details of Statistical Models

In this section, we describe the statistical methods used in our study to identify celltype-specific differential expression which were evaluated alongside RiGHoR. These included pseudobulk-based approaches such as edgeR[1], DESeq2[2], voomByGroup[3], the Wilcoxon rank-sum test[4], and dearseq[5], as well as methods that directly model single-cell data, namely MAST[6], muscat[7], IDEAS[8] and NEBULA[9].

**edgeR:** edgeR (empirical analysis of digital gene expression in R)[1] is designed for differential expression analysis of replicated count-based gene expression data, including RNA-seq data. It models gene-level counts using a negative binomial distribution, which allows the variance to be larger than the mean and therefore accounts for both technical and biological variability between samples. For each gene, edgeR estimates a dispersion parameter that represents the amount of biological variation, while library size and the relative abundance of the gene determine the expected count. The gene-wise dispersions are estimated using conditional maximum likelihood and are then moderated toward a common value using an empirical Bayes procedure, allowing information to be shared across genes and improving the stability of variance estimates, particularly when the number of replicates is small. Differential expression is then assessed for each gene using an exact test analogous to Fisher's exact test, but modified to accommodate overdispersed count data. The required inputs are a matrix of gene counts, library sizes for each sample, and information specifying the experimental group or condition of each sample. edgeR is implemented as an R package within Bioconductor and provides functions for identifying and summarizing differentially expressed genes.

**DESeq2:** DESeq2 (Differential Expression analysis for Sequence count data)[2] is designed for differential expression analysis of count-based high-throughput sequencing data, particularly RNA-seq data. It starts from a matrix of raw gene counts and models the counts for each gene using a negative binomial generalized linear model, where sample-specific normalization factors are used to account for differences in sequencing depth and other technical effects. DESeq2 first estimates gene-wise dispersion values and then fits a smooth relationship between dispersion and average expression across genes. The individual dispersion estimates are subsequently shrunk toward this fitted trend using an empirical Bayes approach, which improves the stability of variance estimates, especially when only a small number of replicates are available. DESeq2 also applies shrinkage to log-fold change estimates, reducing exaggerated effect sizes for genes with low counts, high dispersion, or limited information and producing more stable estimates for downstream interpretation. Differential expression is commonly assessed using a Wald test, although likelihood-ratio testing is also available. The resulting p-values are adjusted for multiple comparisons using the Benjamini-Hochberg (BH) method after an independent filtering step that removes genes with very low mean normalized counts. DESeq2 is implemented as an R/Bioconductor package.

**voomByGroup:** voomByGroup[3] is designed for differential expression analysis of pseudo-bulk single-cell RNA-seq data where different experimental groups may have unequal variances. Unlike the standard voom approach, which estimates a single mean-variance relationship across all samples, voomByGroup subsets the expression data and design matrix by group and fits a separate LOWESS mean-variance trend for each group. These group-specific trends are then used to calculate precision weights for individual gene-sample observations, allowing groups to have differently shaped mean-variance relationships rather than assuming a common variance pattern. The precision weights estimated separately for each group are subsequently combined and used in the standard limma weighted linear modeling framework for differential expression testing. This group-specific modeling allows voomByGroup to account for both biological and technical differences in variability between experimental groups and can provide improved error control and statistical power when group heteroscedasticity is present. voomByGroup is implemented in R and their source code is publicly available through GitHub.

**Wilcoxon rank-sum test:** The Wilcoxon rank-sum test[4] is a non-parametric method for comparing two independent groups when the observations can be ordered by magnitude. Rather than directly comparing the original numerical measurements, the observations from both groups are combined and assigned ranks from the smallest to the largest value, with tied observations receiving the mean of the corresponding ranks. The ranks belonging to each group are then summed, and the smaller rank total is used as the test statistic. Under the null hypothesis that the two groups do not differ, the distribution of possible rank totals is determined by considering the different ways in which the ranks could be allocated between the two samples. The probability of obtaining the observed rank sum, or a more extreme value, is then calculated and used to assess the statistical significance of the difference between the groups. Since the method is based on the relative ordering of observations rather than their original values, it does not require the data to follow a particular parametric distribution and can be useful when assumptions required by tests based on means are not appropriate.

**dearseq:** dearseq[5] is designed for differential expression analysis of RNA-seq data while avoiding strong assumptions about the underlying distribution of gene expression measurements. The method can optionally normalize gene expression values and then estimates the mean-variance relationship using local linear regression, borrowing information across all genes to account for the heteroscedasticity commonly observed in RNA-seq data. For each gene, dearseq fits a working linear model that can include covariates and variables of interest, and differential expression is assessed using a variance component score test for the null hypothesis that the effect of the variable of interest is zero. The framework is flexible enough to accommodate more complex experimental designs, including repeated or longitudinal measurements through the inclusion of random effects. The significance of each gene can be evaluated using an asymptotic test based on the distribution of the variance component statistic, which relies mainly on the central limit theorem rather than a specific distributional model for RNA-seq counts. For smaller sample sizes, dearseq provides a permutation-based alternative to obtain more reliable p-values. The resulting p-values are then corrected for multiple testing, typically using the BH procedure to control the false discovery rate. dearseq is implemented as an R/Bioconductor package.

**MAST:** MAST (Model-based Analysis of Single-cell Transcriptomics)[6] is designed for differential expression analysis of single-cell RNA-seq data, where gene expression commonly shows a bimodal pattern with many cells having either undetectable expression or positive expression levels. It uses a two-part hurdle model in which the discrete component models whether a gene is expressed in a cell using logistic regression, while the continuous component models the expression level among cells in which the gene is detected using a Gaussian linear model. MAST can include biological and technical covariates in both parts of the model and specifically introduces the cellular detection rate, defined as the proportion of genes detected in each cell, as a covariate to account for nuisance variation such as differences in cell size, amplification efficiency, and dropout. The variance estimates for the continuous component are further stabilized using an empirical Bayes procedure that shrinks gene-specific variances toward a common variance estimate, with stronger shrinkage applied to genes expressed in fewer cells. Differential expression is assessed using likelihood-ratio or Wald tests for the discrete and continuous components, and the evidence from both parts can be combined to determine overall changes in expression. The resulting p-values are adjusted for multiple testing using false discovery rate correction. MAST is implemented as an R package and is publicly available through Bioconductor and GitHub.

**muscat:** muscat[7] is designed for differential state analysis of multi-sample, multi-condition single-cell RNA-seq data, where the aim is to identify gene expression changes within specific cell subpopulations across experimental conditions while making inference at the sample level. The method starts from a gene-by-cell expression matrix in which each cell has both a subpopulation label and a sample label, together with sample-level information describing the experimental groups. muscat includes mixed models that incorporate experimental condition as a fixed effect and sample identity as a random effect, allowing sample-to-sample variability to be explicitly modeled. Differential testing is performed for each gene within each subpopulation, after which p-values can be adjusted for multiple testing at the subpopulation level. In addition to differential state analysis, muscat provides a flexible simulation framework for generating multi-sample scRNA-seq data with different types of subpopulation-specific expression changes and for benchmarking differential state methods. muscat is implemented as an R/Bioconductor package.

**NEBULA:** NEBULA (NEgative Binomial mixed model Using a Large-sample Approximation)[9] is designed for differential expression and co-expression analysis of large-scale multi-subject single-cell RNA-seq data. It models raw single-cell counts using a negative binomial mixed model, which explicitly separates variability into subject-level and cell-level overdispersion components. The subject-level component captures variation between individuals, such as genetic effects, batch effects, age, sex, or disease status, while the cell-level component represents variation among cells within the same subject, including differences in cell state, cell cycle, and other cellular factors. This hierarchical modeling allows NEBULA to account for the non-independence of cells originating from the same subject and helps prevent inflated false-positive rates that can occur when subject-level variation is ignored. To make negative binomial mixed modeling computationally feasible for very large datasets, NEBULA uses a large-sample analytical approximation to the marginal likelihood, referred to as NEBULA-LN, which avoids the computationally expensive high-dimensional optimization required by conventional mixed-model approaches. When more accurate estimation of subject-level overdispersion is needed, NEBULA can additionally use a hierarchical-likelihood procedure, NEBULA-HL. Differential expression is assessed by including variables of interest as fixed effects in the model, which can be either subject-level variables such as disease status or treatment, or cell-level variables such as cell subtype or expression of another gene. NEBULA can also include additional covariates to control for potential confounding factors. In addition to differential expression and marker-gene identification, NEBULA can be used for cell-level gene co-expression analysis while adjusting for sequencing depth, covariates, and both levels of overdispersion. NEBULA is implemented as a R package.

**IDEAS:** IDEAS (individual level differential expression analysis for scRNA-seq) is designed for individual-level differential expression analysis of single-cell RNA-seq data collected from multiple subjects. Instead of treating individual cells as independent observations, IDEAS summarizes the expression of each gene within each individual as a probability distribution and then compares these individual-specific distributions between groups, such as cases and controls. This allows the method to detect not only shifts in mean expression but also other changes in the expression distribution, including differences in variance. For each gene, the within-individual expression distribution can be estimated parametrically using a negative binomial or zero-inflated negative binomial model, or non-parametrically using kernel density estimation or an empirical cumulative distribution function. Cell-level covariates, such as sequencing read depth, can also be incorporated when estimating these distributions. IDEAS then calculates the distance between the expression distributions of every pair of individuals using measures such as the Jensen-Shannon divergence or Wasserstein distance, producing a distance matrix for each gene. Differential expression is assessed by testing whether individuals within the same group tend to have more similar distributions than individuals from different groups. The statistical significance is evaluated using a pseudo F-statistic within a distance-based regression framework, with p-values commonly obtained through permutation testing; for larger numbers of individuals, an asymptotic kernel-regression approach can also be used. IDEAS is implemented as an open-source R package on GitHub.

#### 1.2 Evaluation Metrics

For evaluating performance of RiGHoR and all the other methods in detecting celltype-specific differential expression we performed comprehensive comparison using key metrics like type-I error, false discovery rate (FDR), statistical power, area under the ROC curve (AUROC score) and Matthews correlation coefficient (MCC score).

**Type-I Error:** The probability of incorrectly rejecting a true null hypothesis. It represents the risk of falsely identifying significant difference when there is none.

$$\text{Type 1 Error} = \frac{\text{FP}}{\text{FP + TN}}$$

**FDR:** FDR represents the expected proportion of false positives among all significant findings.

$$\text{FDR} = \frac{\text{FP}}{\text{FP + TP}}$$

**Statistical Power:** It represents the likelihood that the hypothesis test will correctly reject the null hypothesis.

**Mathew's Correlation Coefficient (MCC score):** It evaluates the quality of binary and multi-class classifications by providing a single value that summarizes the information in confusion matrix. It ranges from -1 to 1: a score of 1 indicates perfect predictions, 0 indicates completely random predictions, and -1 indicates predictions that are completely opposite of the actual outcomes. MCC evaluates models based on true positives, true negatives, false positives, and false negatives, helping to minimize significant errors in findings.

$$\text{MCC} = \frac{\text{(TP * TN) - (FP * FN)}}{\sqrt{\text{(TP + FP)(TP + FN)(TN + FP)(TN + FN)}}}$$

**Area under Receiver Operating Characteristic (AUROC) score:** The Receiver Operating Characteristic (ROC) curve illustrates the performance of binary and multiclass classification models at different threshold values. It is a plot of the True Positive Rate (TPR) against the False Positive Rate (FPR) for all possible threshold values. The area under the ROC curve (AuROC) indicates the model's performance, with scores ranging from 0 to 1. Higher AuROC values, closer to 1, signify better model performance.

#### 1.3 Functional Annotation

To assess the functional relevance of the differentially expressed genes identified by RiGHoR, functional enrichment analyses were performed using Gene Ontology (GO) Biological Process terms[10;11]. This analysis was conducted for the 71 genes uniquely identified as differentially expressed by RiGHoR using the `enrichGO()` function from the `clusterProfiler` R package[12]. In parallel, pre-ranked Gene Set Enrichment Analysis (GSEA[13]) was performed using all genes tested by RiGHoR with the `gseGO()` function from `clusterProfiler`. GSEA results were summarized using the normalized enrichment score (NES), gene-set size, and multiple-testing adjusted p-values.

#### 1.4 Construction of Figure 1

Figure. 1 was constructed using the Mathys et al.[14] ROSMAP snRNA-seq data from the angular gyrus region to illustrate gene-specific distributional characteristics, group heteroscedasticity, residual heterogeneity, and sensitivity to outliers. For Panels A and B, pseudobulk expression profiles were generated separately for astrocytes, microglia, and oligodendrocytes. For Panel A, each gene was fitted separately using seven candidate count distributions: Conway-Maxwell-Poisson (CMP), double Poisson (DP), generalized Poisson (GP), negative binomial (NB), Poisson-lognormal (PLN), Poisson, and Poisson-Tweedie (PTW). Akaike information criterion (AIC) values were compared across the candidate distributions for each gene, and the distribution with the lowest AIC was designated as the best-fitting distribution. The plotted percentages represent the proportion of genes assigned to each best-fitting distribution within each cell type. For Panel B, dispersion estimates were obtained using `edgeR::estimateDisp`[1], and the biological coefficient of variation (BCV), defined as the square root of the dispersion, was used to characterize differences in expression variability between the biological groups within each cell type. Panel C was constructed using astrocyte pseudobulk data. Fifteen genes were randomly selected, a linear model was fitted separately for each gene, and the distributions of the resulting studentized residuals were plotted to illustrate gene-to-gene differences in residual shape, skewness, and tail behavior. For Panel D, quantile-quantile plots of DE p-values were first generated using the non contaminated data with no group heteroscedasticity and were then regenerated after introducing outlier contamination into approximately 10% of the biological samples for each gene and group heteroscedasticity. The comparison between these two settings was used to assess the sensitivity of the evaluated DE methods to influential observations and group heteroscedasticity.

### 2 Supplementary Figures

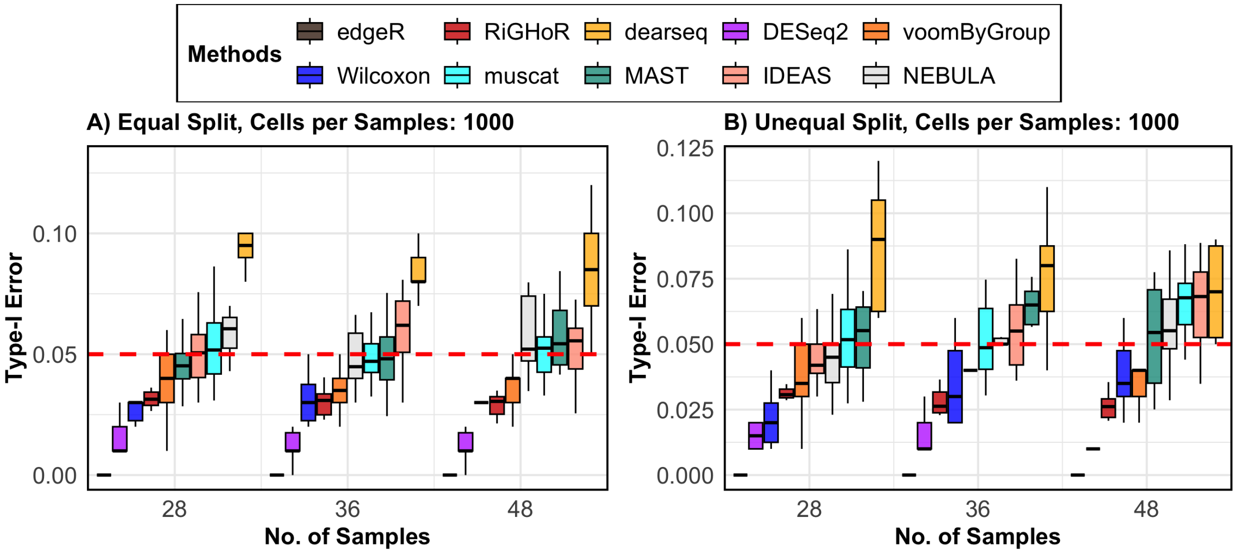


**SFigure** 1: **Type-I error rate evaluation**. This panel plot shows the type-I error rate (y-axis) for RiGHoR and competing methods when no genes are truly differentially expressed, with 10,000 genes simulated in each dataset. These simulations were generated from a negative binomial outcome distribution, with group heteroscedasticity present and no additional zero inflation. Panels A and B show results with approximately 1000 cells per sample under equal (50%/50%) and unequal group split (70%/30%), respectively. Within each panel, results are shown for biological sample sizes of $n = 28$, 36, and 48. The dashed red line denotes the nominal type-I error rate of 0.05. Methods with boxplots near or below this threshold exhibit appropriate or conservative false-positive control, whereas methods with boxplots consistently above the line show type-I error inflation.

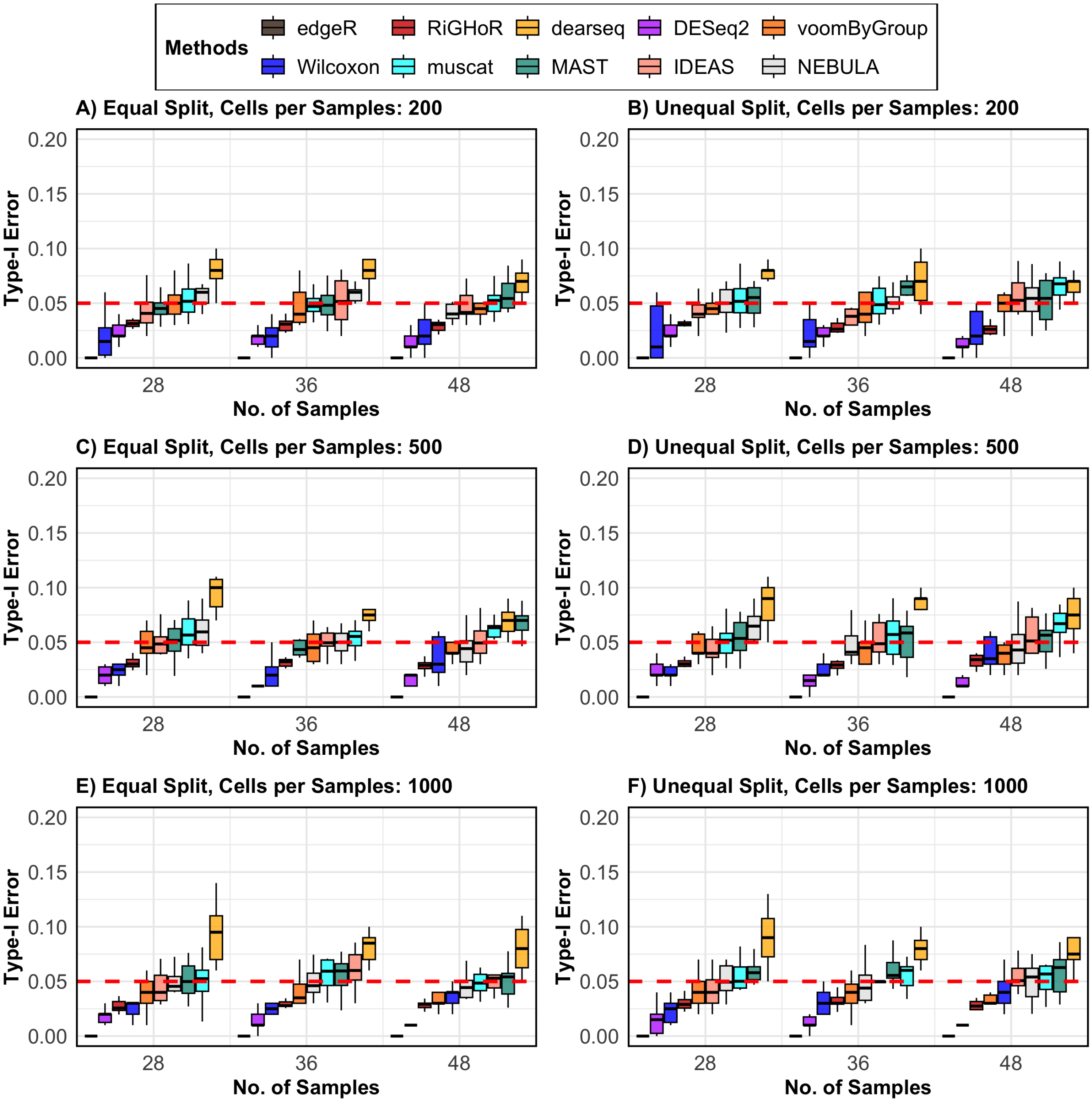


**SFigure** 2: **Type-I error rate evaluation**. This panel plot shows the type-I error rate (y-axis) for RiGHoR and competing methods when no genes are truly differentially expressed, with 10,000 genes simulated in each dataset. These simulations were generated from a negative binomial outcome distribution, with no group heteroscedasticity present and no additional zero inflation. Panels A and B show results with approximately 200 cells per sample under equal (50%/50%) and unequal group split (70%/30%), respectively, while Panels C and D show the corresponding results with 500 cells per sample and Panel E and F show results with 1000 cells per sample. Within each panel, results are shown for biological sample sizes of $n = 28$, 36, and 48. The dashed red line denotes the nominal type-I error rate of 0.05. Methods with boxplots near or below this threshold exhibit appropriate or conservative false-positive control, whereas methods with boxplots consistently above the line show type-I error inflation.

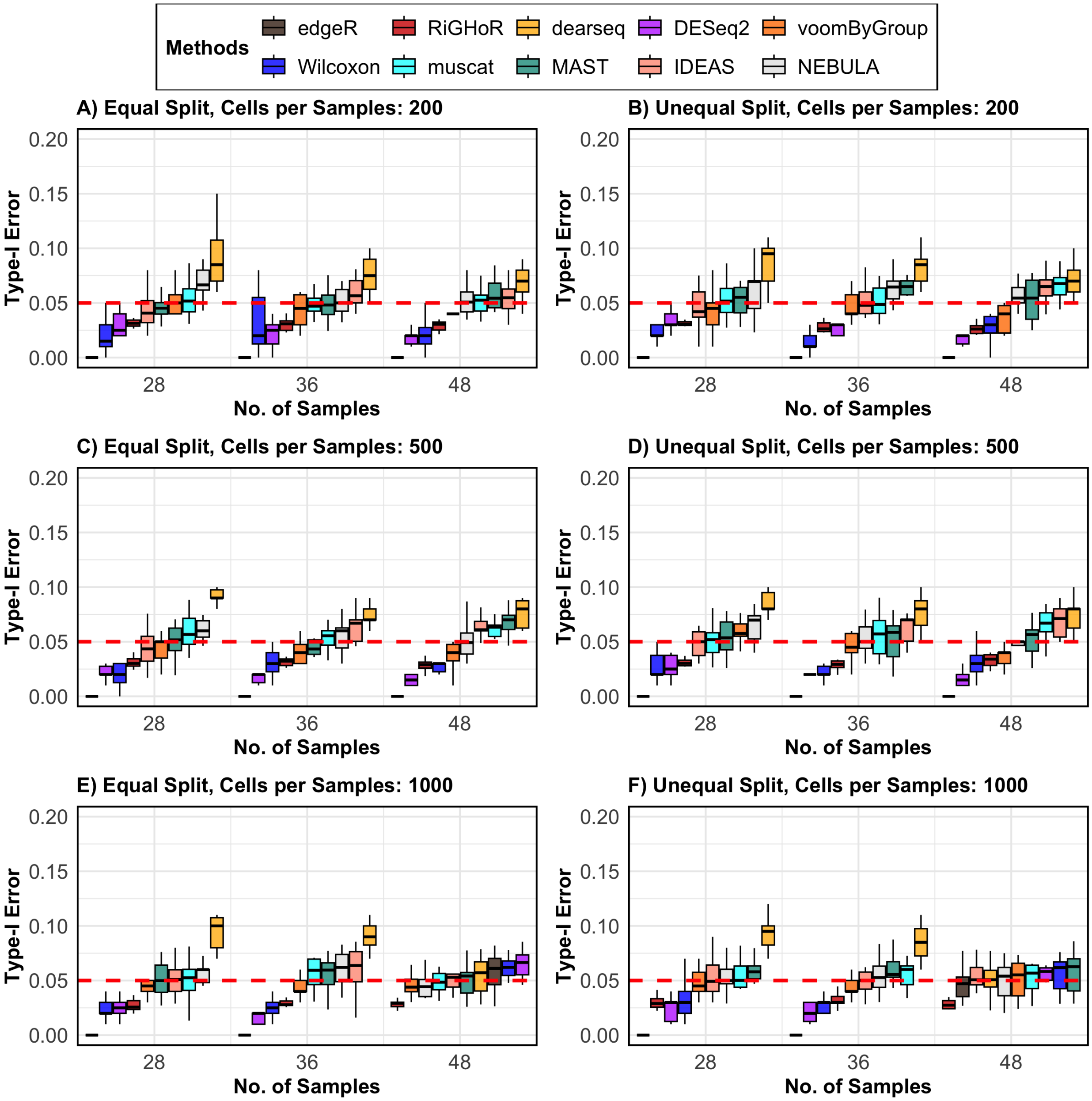


**SFigure** 3: **Type-I error rate evaluation**. This panel plot shows the type-I error rate (y-axis) for RiGHoR and competing methods when no genes are truly differentially expressed, with 10,000 genes simulated in each dataset. These simulations were generated from a negative binomial outcome distribution, with group heteroscedasticity present and additional zero inflation. Panels A and B show results with approximately 200 cells per sample under equal (50%/50%) and unequal group split (70%/30%), respectively, while Panels C and D show the corresponding results with 500 cells per sample and Panel E and F show results with 1000 cells per sample. Within each panel, results are shown for biological sample sizes of $n = 28$, 36, and 48. The dashed red line denotes the nominal type-I error rate of 0.05. Methods with boxplots near or below this threshold exhibit appropriate or conservative false-positive control, whereas methods with boxplots consistently above the line show type-I error inflation.

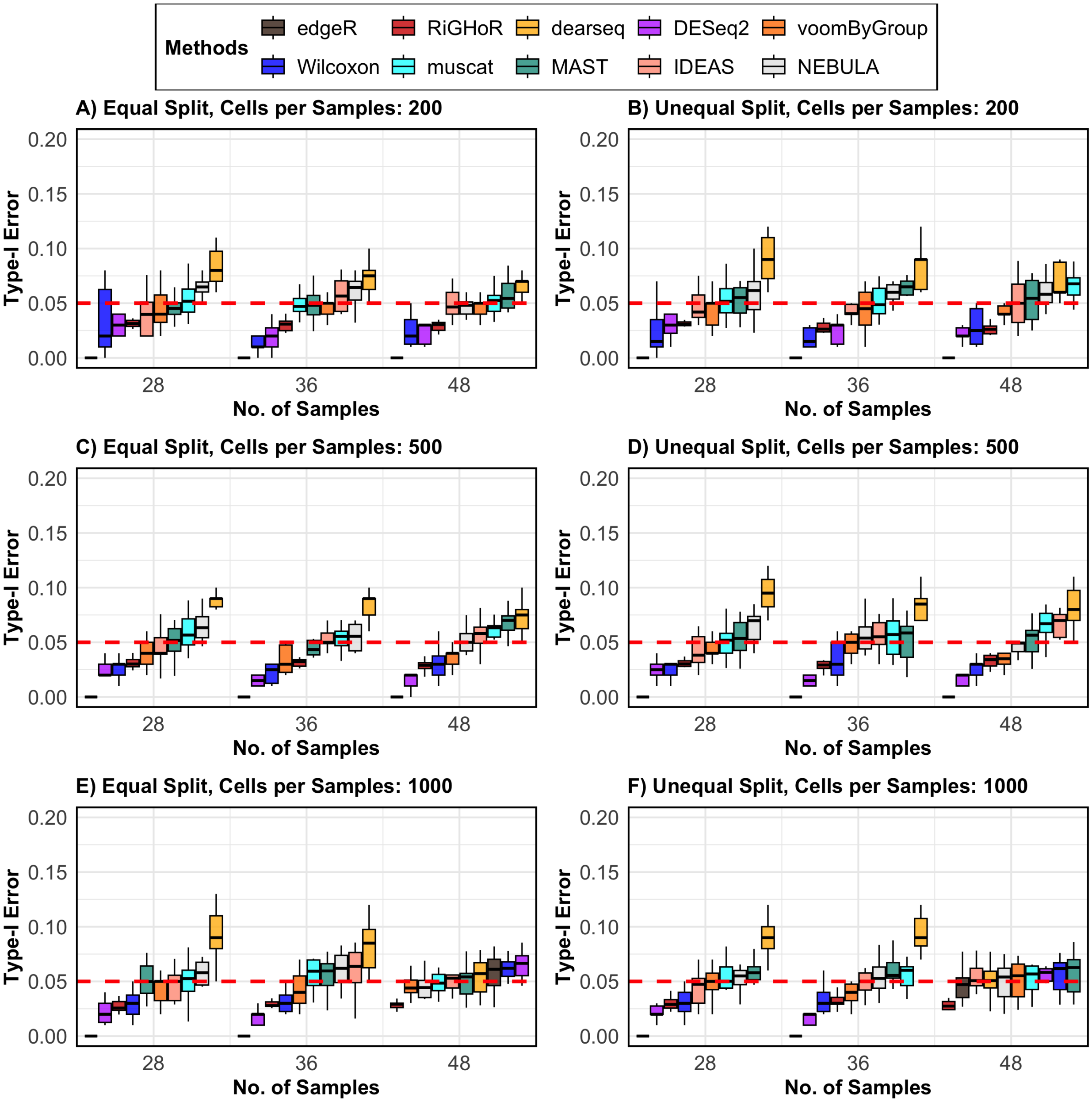


**SFigure** 4: **Type-I error rate evaluation**. This panel plot shows the type-I error rate (y-axis) for RiGHoR and competing methods when no genes are truly differentially expressed, with 10,000 genes simulated in each dataset. These simulations were generated from a negative binomial outcome distribution, with no group heteroscedasticity present and with additional zero inflation. Panels A and B show results with approximately 200 cells per sample under equal (50%/50%) and unequal group split (70%/30%), respectively, while Panels C and D show the corresponding results with 500 cells per sample and Panel E and F show results with 1000 cells per sample. Within each panel, results are shown for biological sample sizes of $n = 28$, 36, and 48. The dashed red line denotes the nominal type-I error rate of 0.05. Methods with boxplots near or below this threshold exhibit appropriate or conservative false-positive control, whereas methods with boxplots consistently above the line show type-I error inflation.

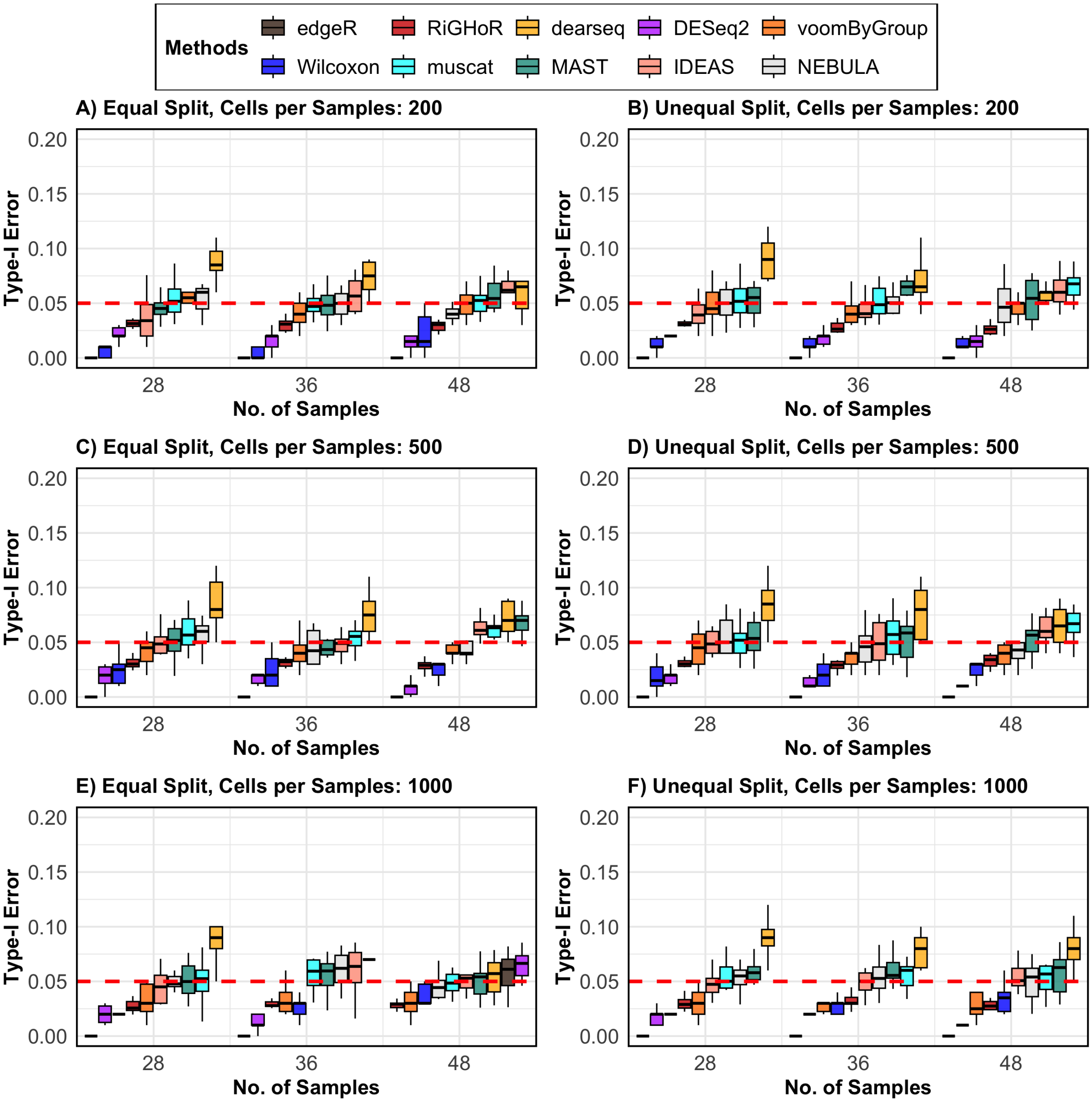


**SFigure** 5: **Type-I error rate evaluation**. This panel plot shows the type-I error rate (y-axis) for RiGHoR and competing methods when no genes are truly differentially expressed, with 10,000 genes simulated in each dataset. These simulations were generated from a Conway-Maxwell-Poisson outcome distribution, with group heteroscedasticity present and no additional zero inflation. Panels A and B show results with approximately 200 cells per sample under equal (50%/50%) and unequal group split (70%/30%), respectively, while Panels C and D show the corresponding results with 500 cells per sample and Panel E and F show results with 1000 cells per sample. Within each panel, results are shown for biological sample sizes of $n = 28$, 36, and 48. The dashed red line denotes the nominal type-I error rate of 0.05. Methods with boxplots near or below this threshold exhibit appropriate or conservative false-positive control, whereas methods with boxplots consistently above the line show type-I error inflation.

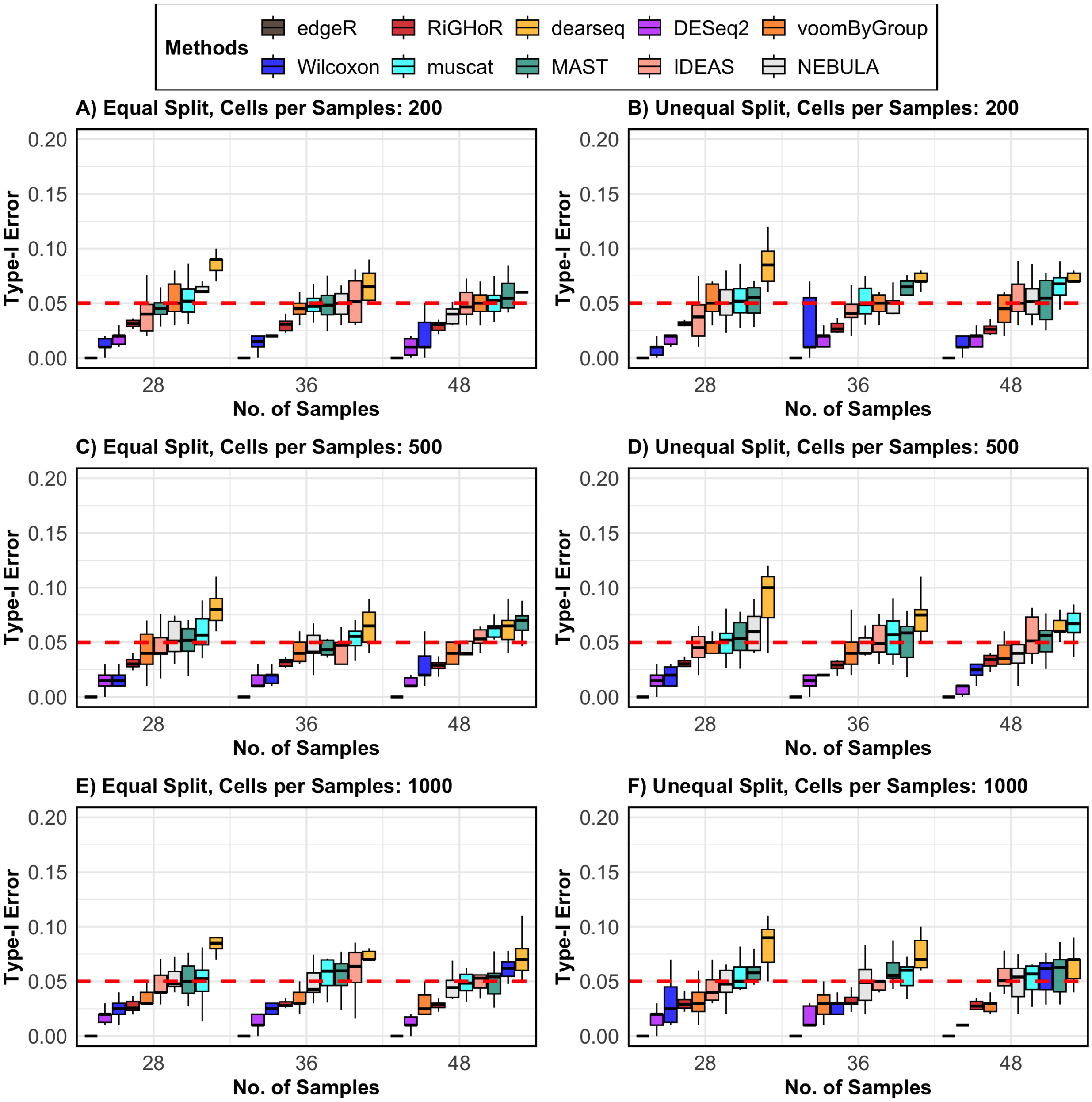


**SFigure** 6: **Type-I error rate evaluation**. This panel plot shows the type-I error rate (y-axis) for RiGHoR and competing methods when no genes are truly differentially expressed, with 10,000 genes simulated in each dataset. These simulations were generated from a Conway-Maxwell-Poisson outcome distribution, with no group heteroscedasticity present and no additional zero inflation. Panels A and B show results with approximately 200 cells per sample under equal (50%/50%) and unequal group split (70%/30%), respectively, while Panels C and D show the corresponding results with 500 cells per sample and Panel E and F show results with 1000 cells per sample. Within each panel, results are shown for biological sample sizes of $n = 28$, 36, and 48. The dashed red line denotes the nominal type-I error rate of 0.05. Methods with boxplots near or below this threshold exhibit appropriate or conservative false-positive control, whereas methods with boxplots consistently above the line show type-I error inflation.

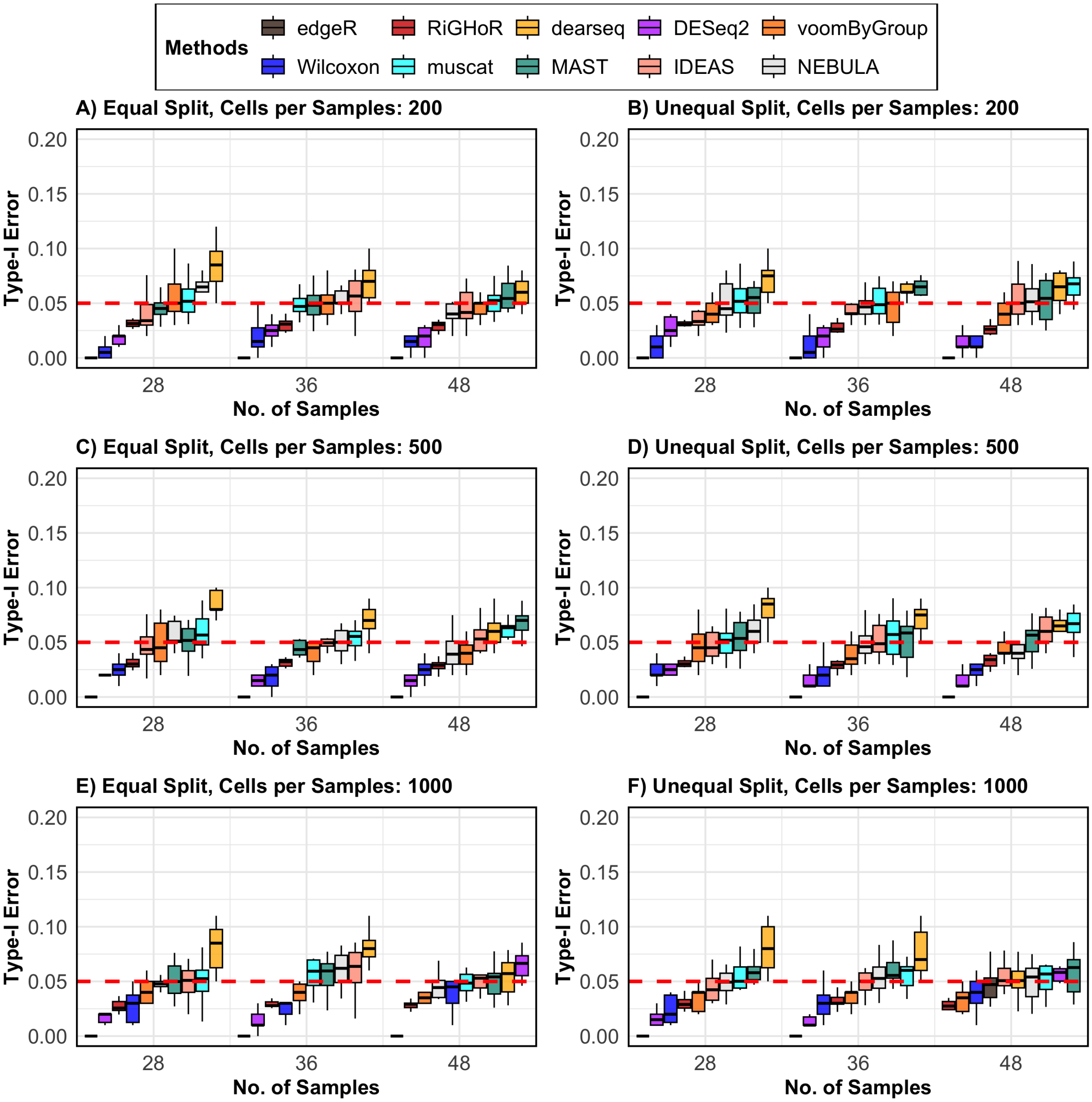


**SFigure 7: Type-I error rate evaluation**. This panel plot shows the type-I error rate (y-axis) for RiGHoR and competing methods when no genes are truly differentially expressed, with 10,000 genes simulated in each dataset. These simulations were generated from a Conway-Maxwell-Poisson outcome distribution, with group heteroscedasticity present and additional zero inflation. Panels A and B show results with approximately 200 cells per sample under equal (50%/50%) and unequal group split (70%/30%), respectively, while Panels C and D show the corresponding results with 500 cells per sample and Panel E and F show results with 1000 cells per sample. Within each panel, results are shown for biological sample sizes of $n = 28$, 36, and 48. The dashed red line denotes the nominal type-I error rate of 0.05. Methods with boxplots near or below this threshold exhibit appropriate or conservative false-positive control, whereas methods with boxplots consistently above the line show type-I error inflation.

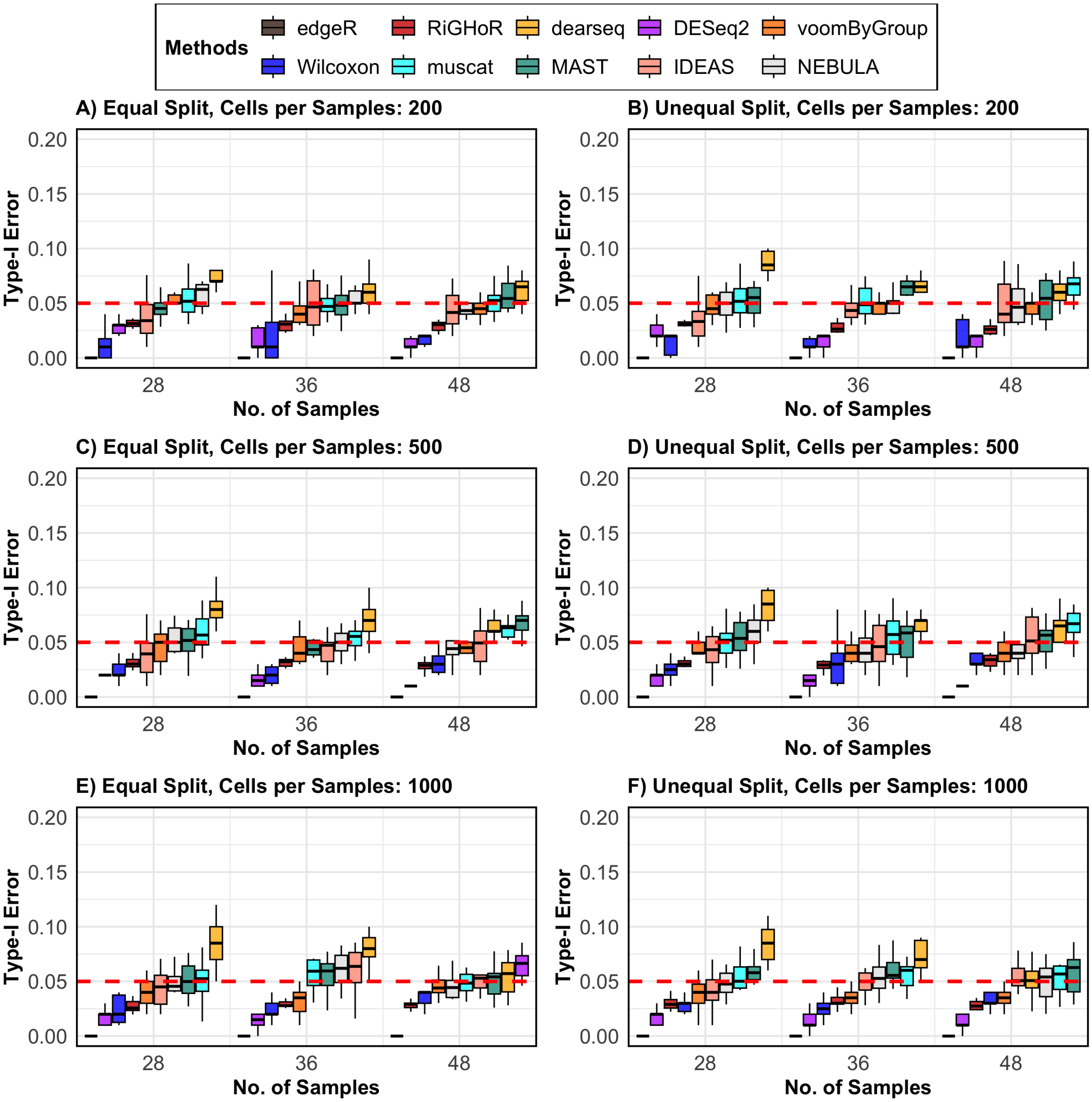


**SFigure** 8: **Type-I error rate evaluation**. This panel plot shows the type-I error rate (y-axis) for RiGHoR and competing methods when no genes are truly differentially expressed, with 10,000 genes simulated in each dataset. These simulations were generated from a Conway-Maxwell-Poisson outcome distribution, with no group heteroscedasticity present and with additional zero inflation. Panels A and B show results with approximately 200 cells per sample under equal (50%/50%) and unequal group split (70%/30%), respectively, while Panels C and D show the corresponding results with 500 cells per sample and Panel E and F show results with 1000 cells per sample. Within each panel, results are shown for biological sample sizes of $n = 28$, 36, and 48. The dashed red line denotes the nominal type-I error rate of 0.05. Methods with boxplots near or below this threshold exhibit appropriate or conservative false-positive control, whereas methods with boxplots consistently above the line show type-I error inflation.

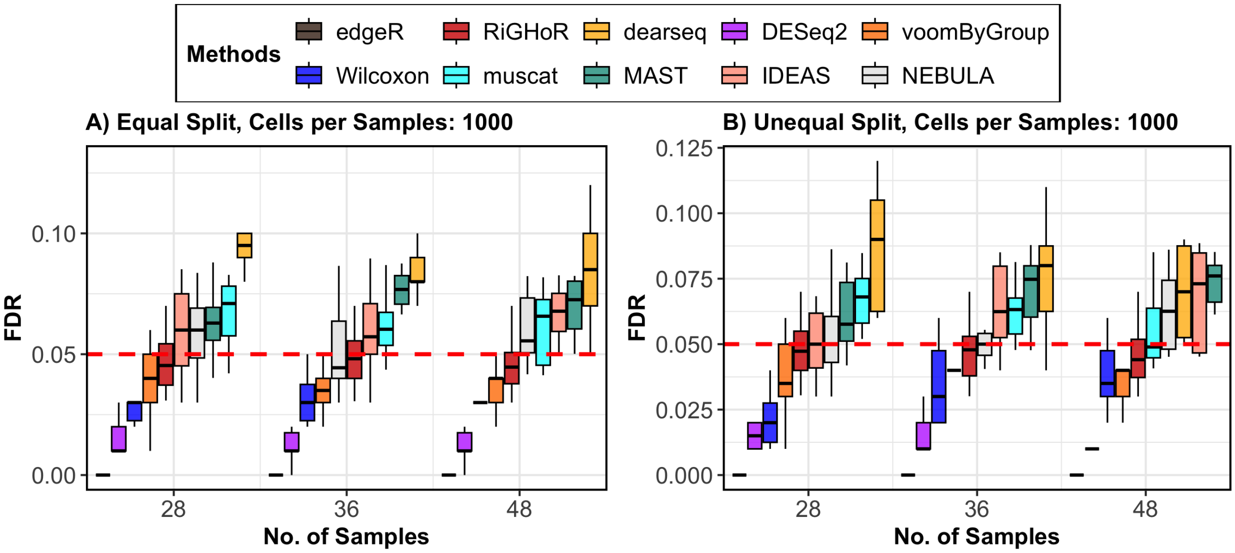


**SFigure** 9: **False discovery rate evaluation in the two-group simulations**. This panel plot summarizes the performance of RiGHoR and competing methods under two-group differential expression simulations with 10,000 genes, 10% truly differentially expressed genes (DEGs), and a fold-change of 2. These simulations were generated from a negative binomial outcome distribution, with group heteroscedasticity present and no additional zero inflation. Panels A and B show results with approximately 1000 cells per sample under equal (50%/50%) and unequal group split (70%/30%), respectively, across biological sample sizes of $n = 28$, 36, and 48. Boxplots summarize performance across simulation replicates for each method. The dashed red line denotes the nominal FDR level of 0.05, with values near or below this threshold indicating appropriate or conservative false discovery control.

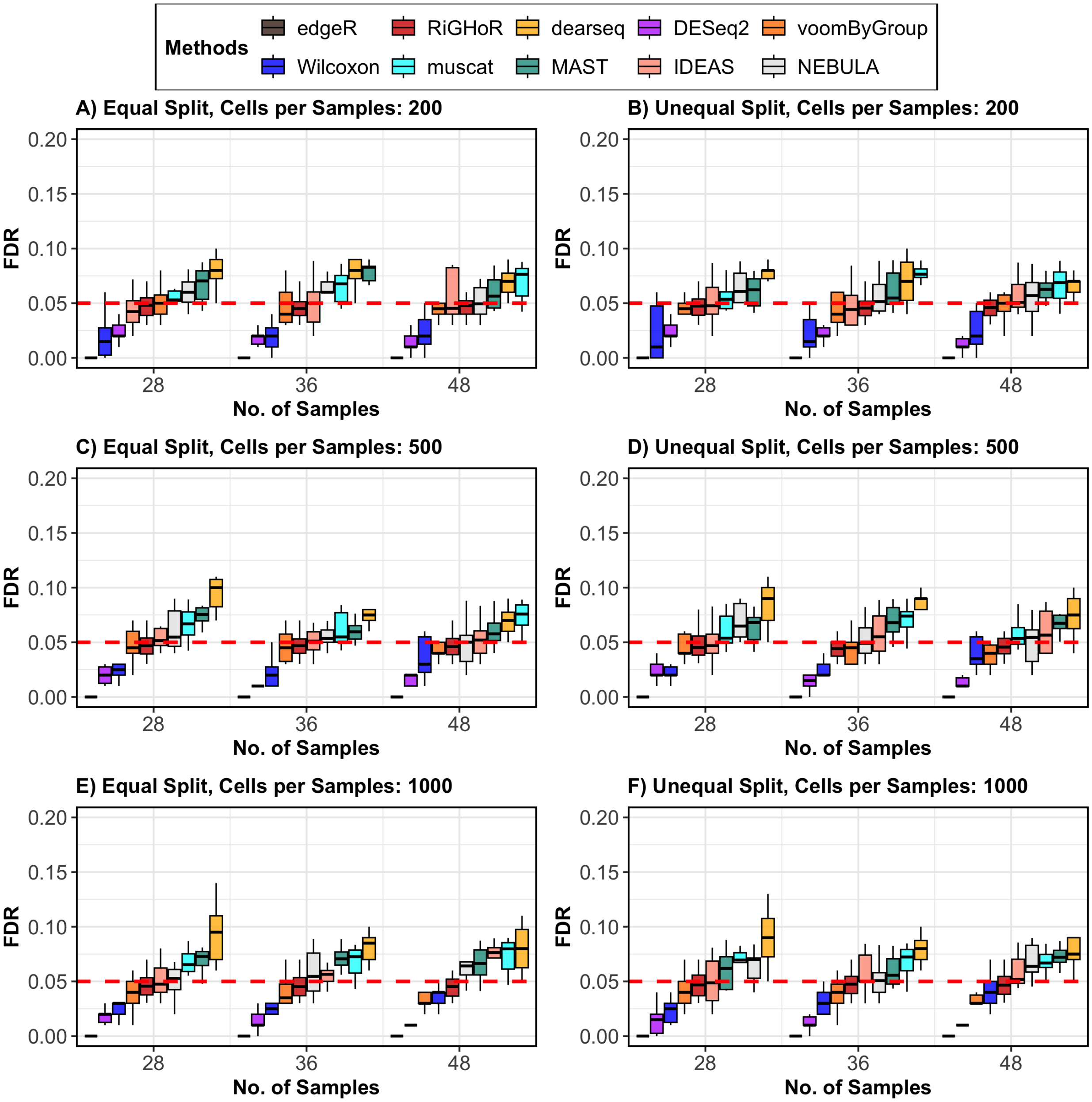



**SFigure** 10: **False discovery rate evaluation in the two-group simulations**. This panel plot summarizes the performance of RiGHoR and competing methods under two-group differential expression simulations with 10,000 genes, 10% truly differentially expressed genes (DEGs), and a fold-change of 2. These simulations were generated from a negative binomial outcome distribution, with no group heteroscedasticity present and no additional zero inflation. Panels A and B show results with approximately 200 cells per sample under equal (50%/50%) and unequal group split (70%/30%), respectively, while Panels C and D show the corresponding results with 500 cells per sample and and Panel E and F show results with 1000 cells per sample, across biological sample sizes of $n = 28$, 36, and 48. Boxplots summarize performance across simulation replicates for each method. The dashed red line denotes the nominal FDR level of 0.05, with values near or below this threshold indicating appropriate or conservative false discovery control.

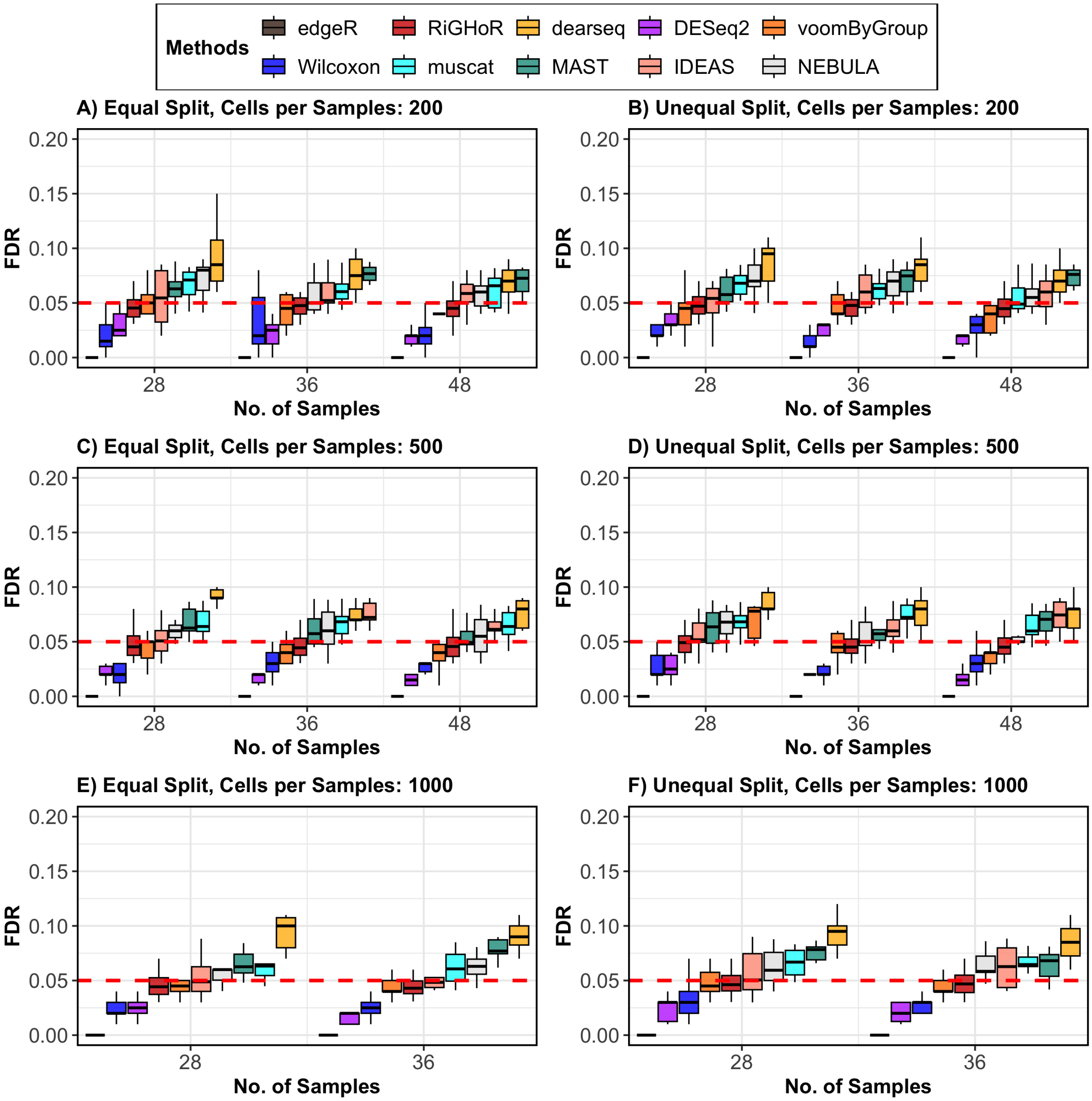


**SFigure** 11: **False discovery rate evaluation in the two-group simulations**. This panel plot summarizes the performance of RiGHoR and competing methods under two-group differential expression simulations with 10,000 genes, 10% truly differentially expressed genes (DEGs), and a fold-change of 2. These simulations were generated from a negative binomial outcome distribution, with group heteroscedasticity present and additional zero inflation. Panels A and B show results with approximately 200 cells per sample under equal (50%/50%) and unequal group split (70%/30%), respectively, while Panels C and D show the corresponding results with 500 cells per sample and and Panel E and F show results with 1000 cells per sample, across biological sample sizes of $n = 28$, 36, and 48. Boxplots summarize performance across simulation replicates for each method. The dashed red line denotes the nominal FDR level of 0.05, with values near or below this threshold indicating appropriate or conservative false discovery control.

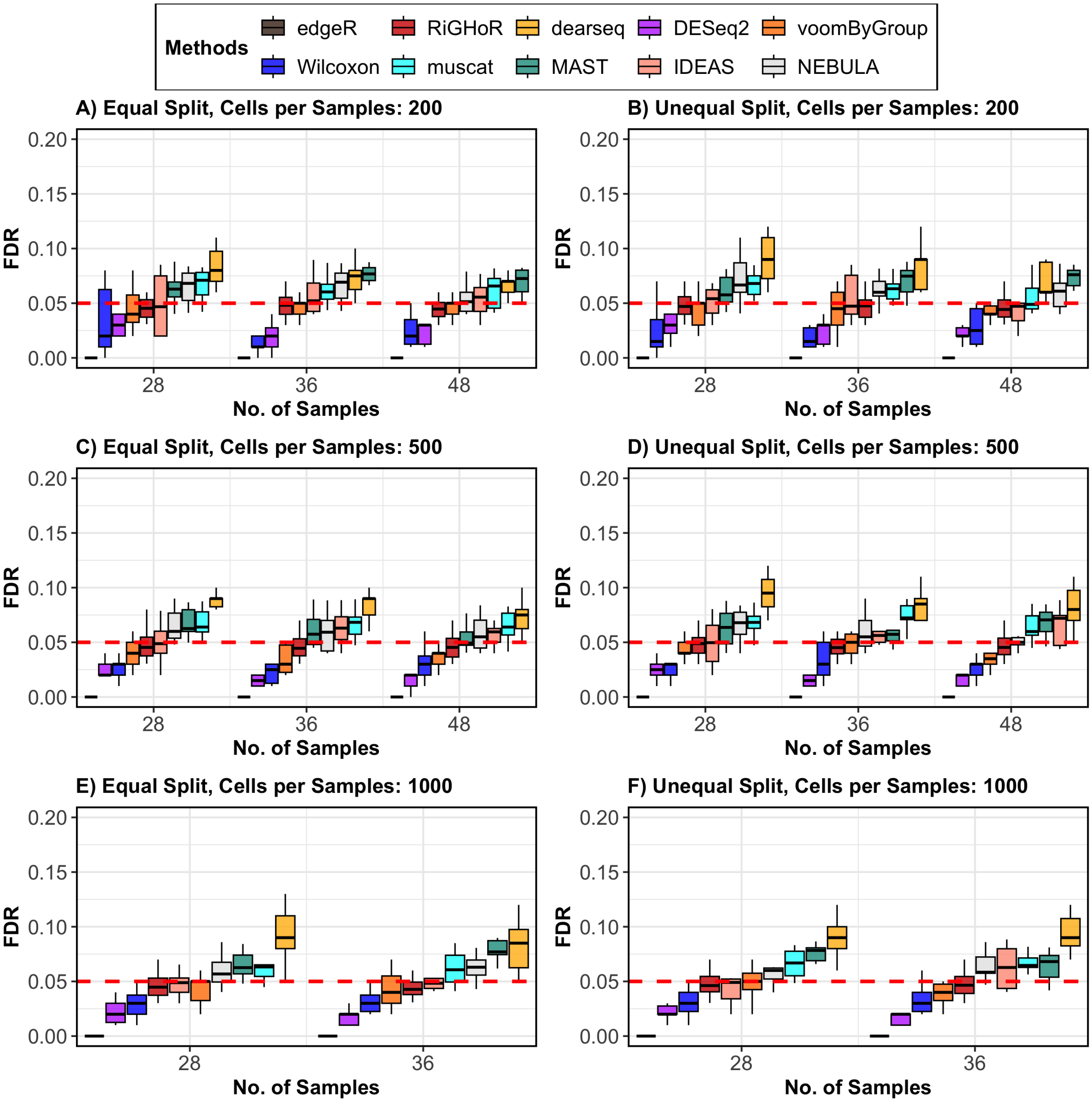


**SFigure** 12: **False discovery rate evaluation in the two-group simulations**. This panel plot summarizes the performance of RiGHoR and competing methods under two-group differential expression simulations with 10,000 genes, 10% truly differentially expressed genes (DEGs), and a fold-change of 2. These simulations were generated from a negative binomial outcome distribution, with no group heteroscedasticity present and with additional zero inflation. Panels A and B show results with approximately 200 cells per sample under equal (50%/50%) and unequal group split (70%/30%), respectively, while Panels C and D show the corresponding results with 500 cells per sample and and Panel E and F show results with 1000 cells per sample, across biological sample sizes of $n = 28$, 36, and 48. Boxplots summarize performance across simulation replicates for each method. The dashed red line denotes the nominal FDR level of 0.05, with values near or below this threshold indicating appropriate or conservative false discovery control.

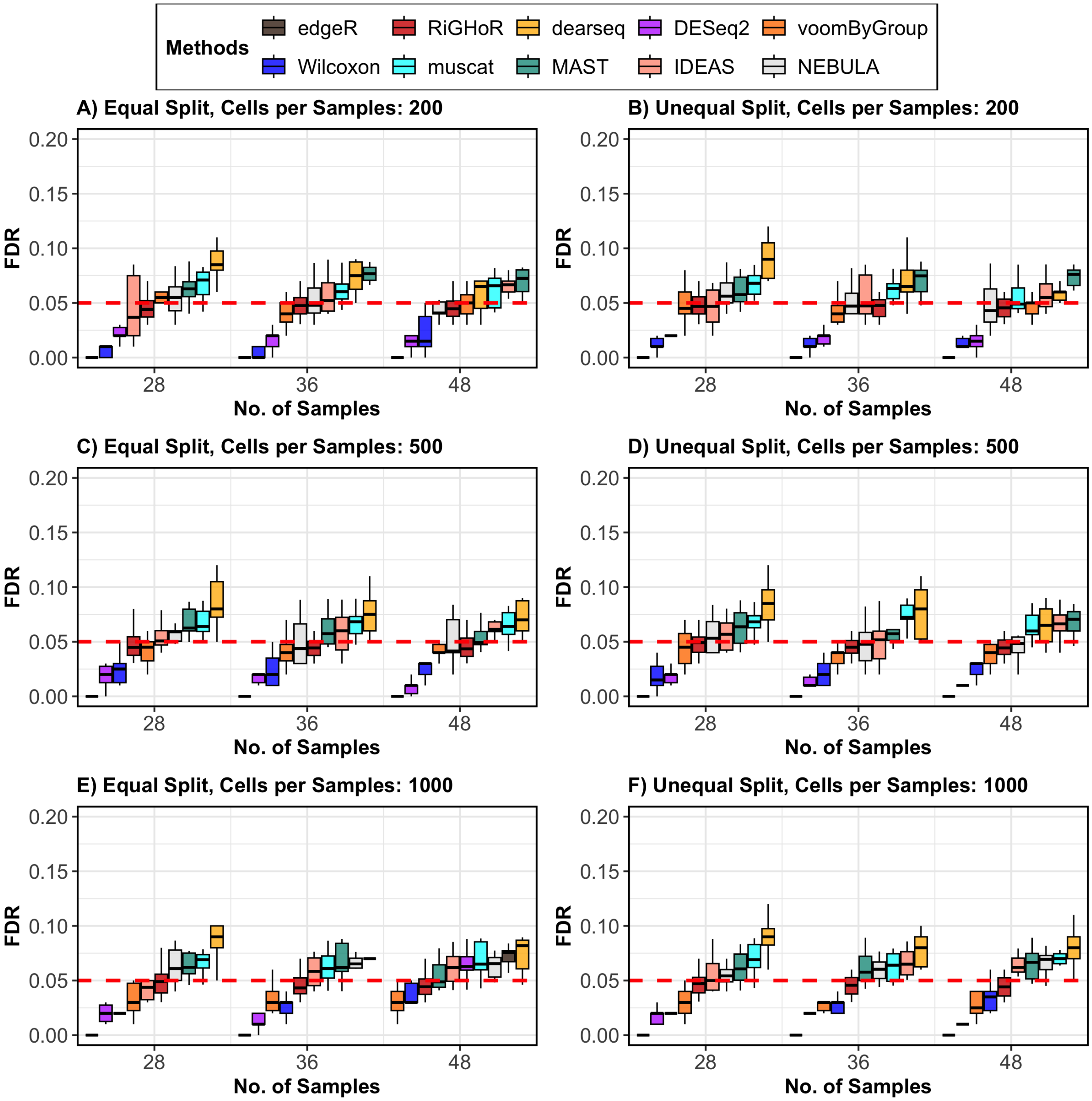


**SFigure** 13: **False discovery rate evaluation in the two-group simulations**. This panel plot summarizes the performance of RiGHoR and competing methods under two-group differential expression simulations with 10,000 genes, 10% truly differentially expressed genes (DEGs), and a fold-change of 2. These simulations were generated from a Conway-Maxwell-Poisson outcome distribution, with group heteroscedasticity present and no additional zero inflation. Panels A and B show results with approximately 200 cells per sample under equal (50%/50%) and unequal group split (70%/30%), respectively, while Panels C and D show the corresponding results with 500 cells per sample and and Panel E and F show results with 1000 cells per sample, across biological sample sizes of $n = 28$, 36, and 48. Boxplots summarize performance across simulation replicates for each method. The dashed red line denotes the nominal FDR level of 0.05, with values near or below this threshold indicating appropriate or conservative false discovery control.

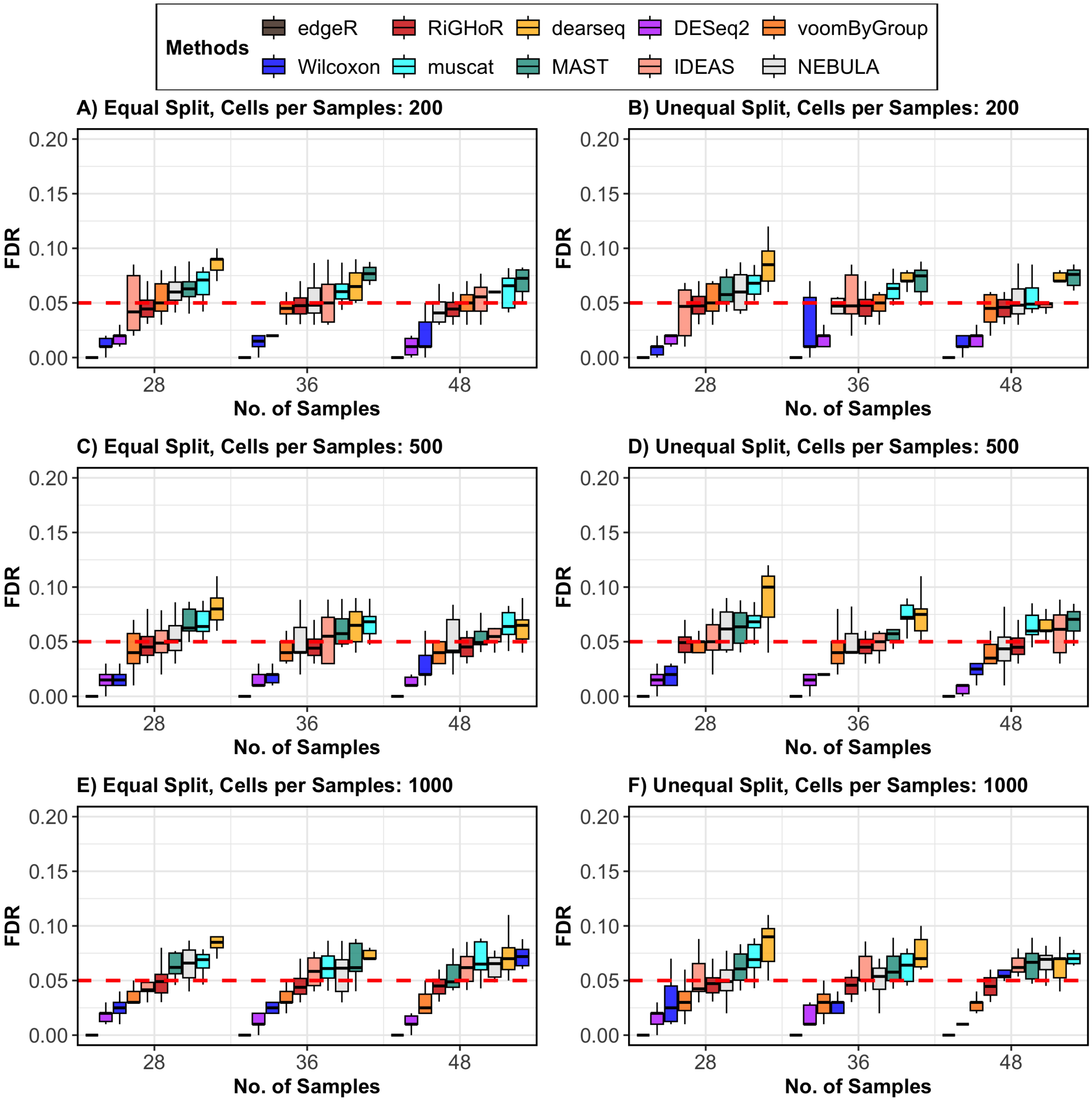


**SFigure** 14: **False discovery rate evaluation in the two-group simulations**. This panel plot summarizes the performance of RiGHoR and competing methods under two-group differential expression simulations with 10,000 genes, 10% truly differentially expressed genes (DEGs), and a fold-change of 2. These simulations were generated from a Conway-Maxwell-Poisson outcome distribution, with no group heteroscedasticity present and no additional zero inflation. Panels A and B show results with approximately 200 cells per sample under equal (50%/50%) and unequal group split (70%/30%), respectively, while Panels C and D show the corresponding results with 500 cells per sample and and Panel E and F show results with 1000 cells per sample, across biological sample sizes of $n = 28$, 36, and 48. Boxplots summarize performance across simulation replicates for each method. The dashed red line denotes the nominal FDR level of 0.05, with values near or below this threshold indicating appropriate or conservative false discovery control.

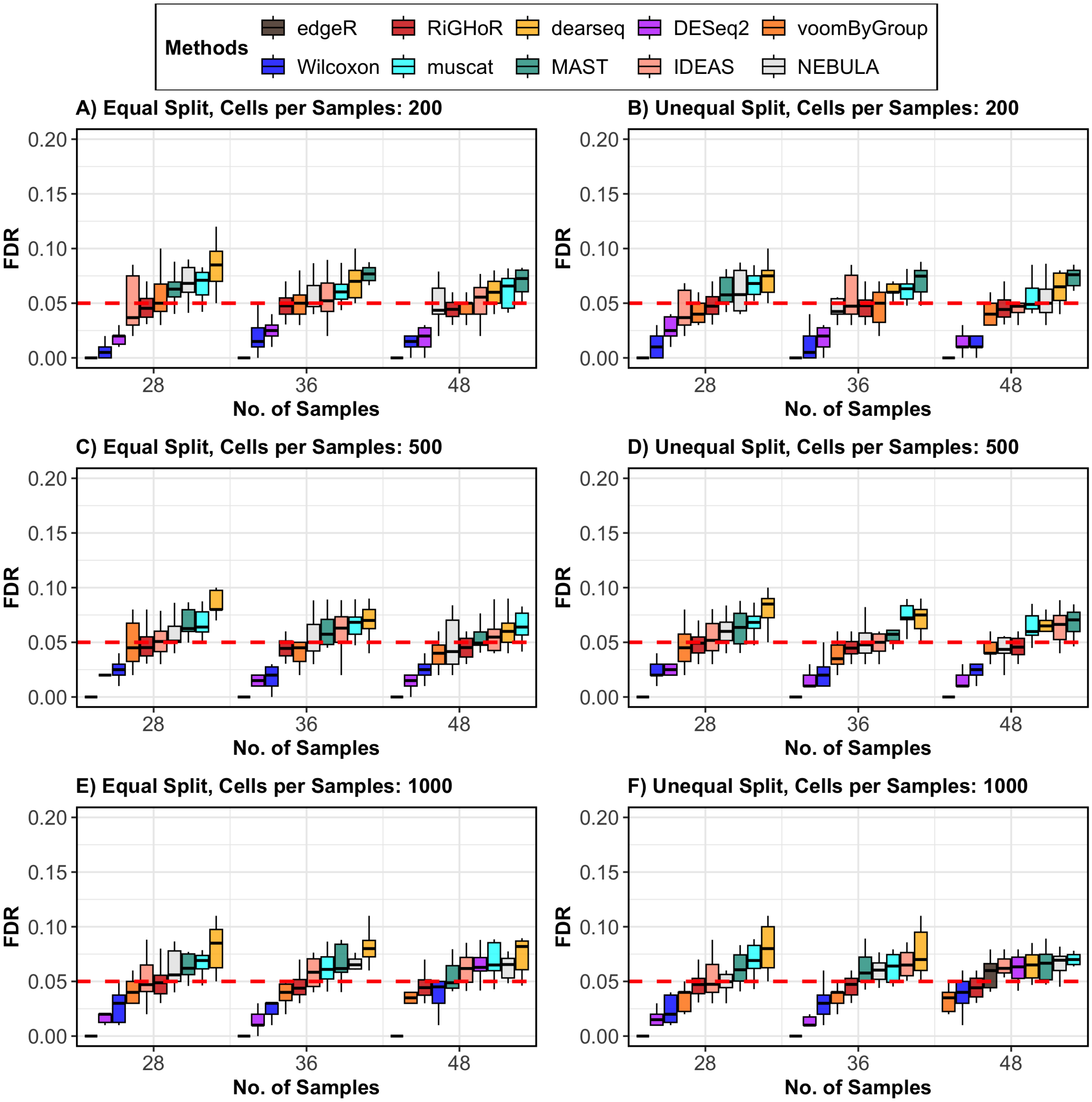


**SFigure** 15: **False discovery rate evaluation in the two-group simulations**. This panel plot summarizes the performance of RiGHoR and competing methods under two-group differential expression simulations with 10,000 genes, 10% truly differentially expressed genes (DEGs), and a fold-change of 2. These simulations were generated from a Conway-Maxwell-Poisson outcome distribution, with group heteroscedasticity present and additional zero inflation. Panels A and B show results with approximately 200 cells per sample under equal (50%/50%) and unequal group split (70%/30%), respectively, while Panels C and D show the corresponding results with 500 cells per sample and and Panel E and F show results with 1000 cells per sample, across biological sample sizes of $n = 28$, 36, and 48. Boxplots summarize performance across simulation replicates for each method. The dashed red line denotes the nominal FDR level of 0.05, with values near or below this threshold indicating appropriate or conservative false discovery control.

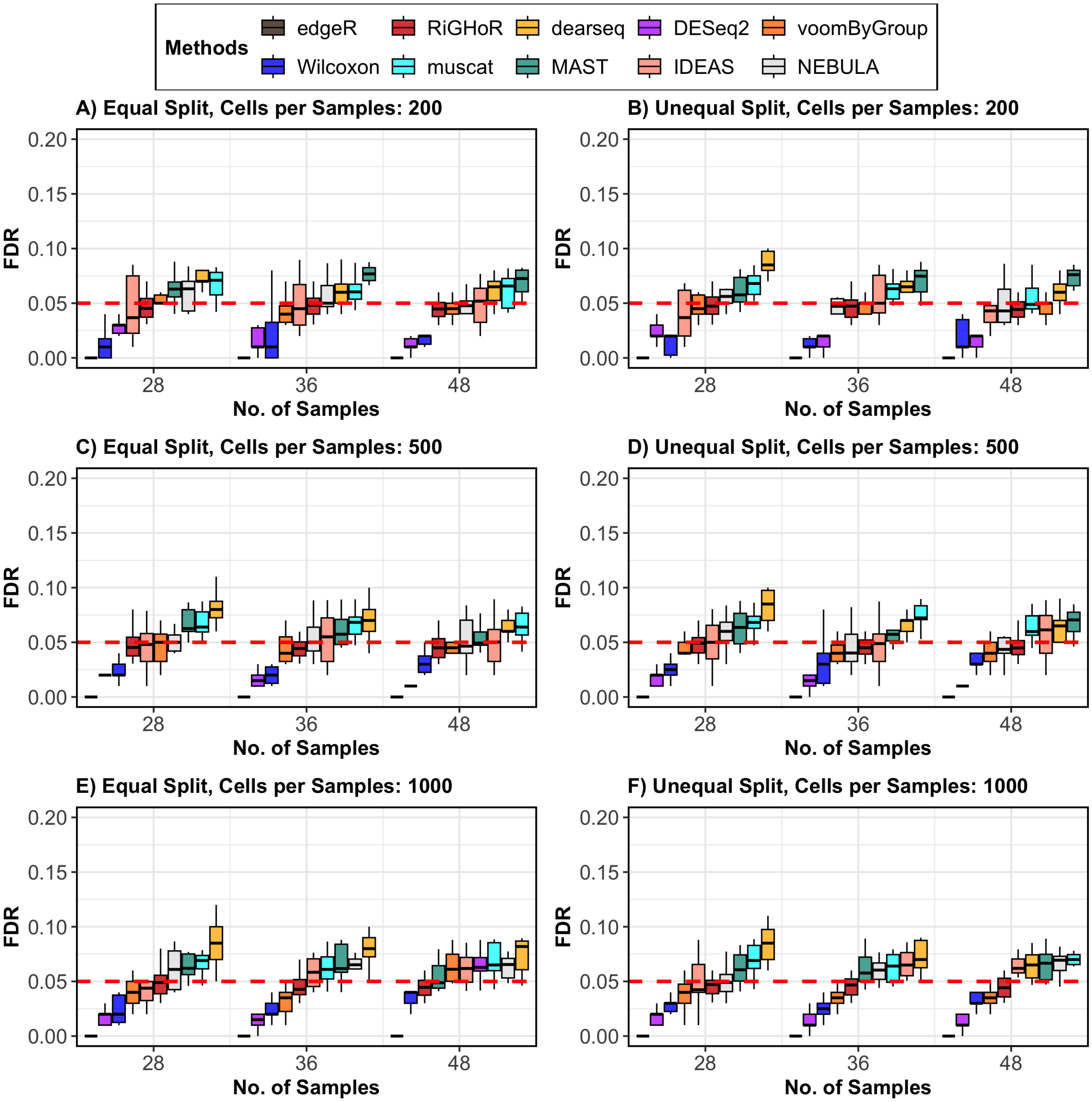


**SFigure** 16: **False discovery rate evaluation in the two-group simulations**. This panel plot summarizes the performance of RiGHoR and competing methods under two-group differential expression simulations with 10,000 genes, 10% truly differentially expressed genes (DEGs), and a fold-change of 2. These simulations were generated from a Conway-Maxwell-Poisson outcome distribution, with no group heteroscedasticity present and with additional zero inflation. Panels A and B show results with approximately 200 cells per sample under equal (50%/50%) and unequal group split (70%/30%), respectively, while Panels C and D show the corresponding results with 500 cells per sample and and Panel E and F show results with 1000 cells per sample, across biological sample sizes of $n = 28$, 36, and 48. Boxplots summarize performance across simulation replicates for each method. The dashed red line denotes the nominal FDR level of 0.05, with values near or below this threshold indicating appropriate or conservative false discovery control.

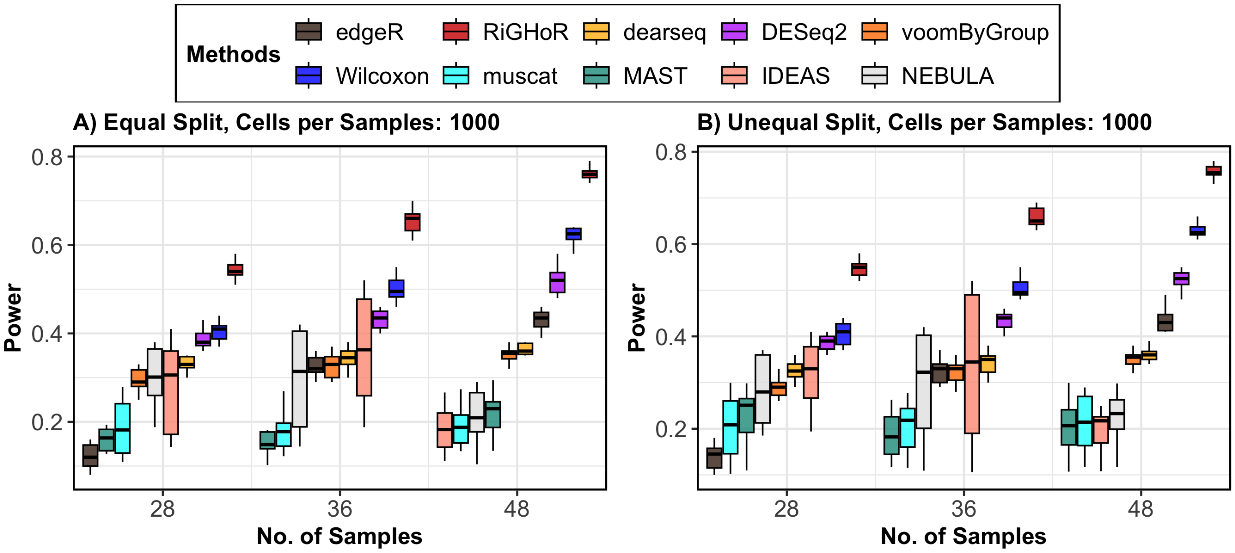


**SFigure** 17: **Statistical power evaluation in the two-group simulations**. This panel plot summarizes the performance of RiGHoR and competing methods under two-group differential expression simulations with 10,000 genes, 10% truly differentially expressed genes (DEGs), and a fold-change of 2. These simulations were generated from a negative binomial outcome distribution, with group heteroscedasticity present and no additional zero inflation. Panels A and B show results with approximately 200 cells per sample under equal (50%/50%) and unequal group split (70%/30%), respectively, across biological sample sizes of $n = 28$, 36, and 48. Boxplots summarize performance across simulation replicates for each method. Higher power indicates greater sensitivity for detecting truly DEGs.

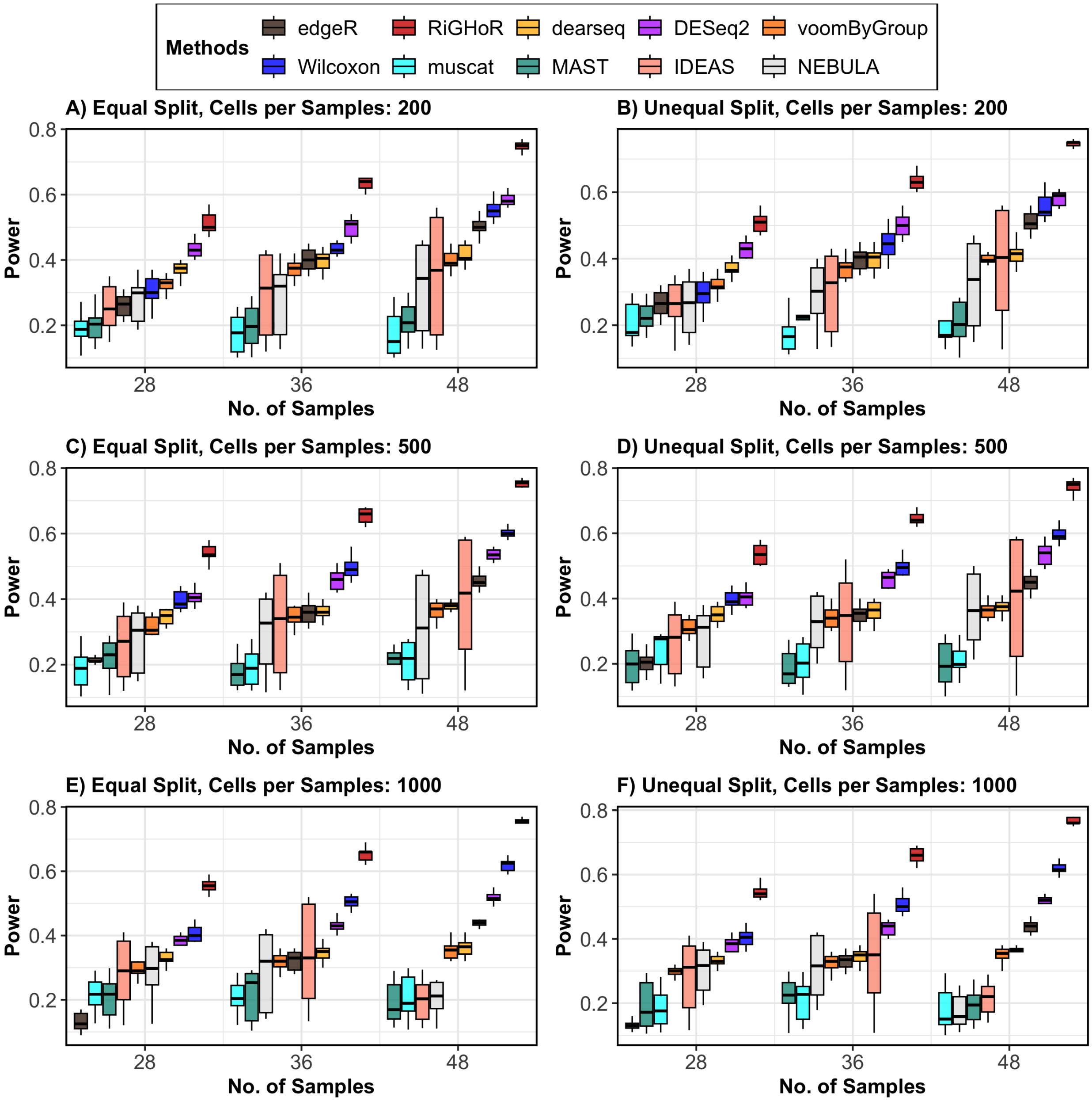


**SFigure** 18: **Statistical power evaluation in the two-group simulations**. This panel plot summarizes the performance of RiGHoR and competing methods under two-group differential expression simulations with 10,000 genes, 10% truly differentially expressed genes (DEGs), and a fold-change of 2. These simulations were generated from a negative binomial outcome distribution, with no group heteroscedasticity present and no additional zero inflation. Panels A and B show results with approximately 200 cells per sample under equal (50%/50%) and unequal group split (70%/30%), respectively, while Panels C and D show the corresponding results with 500 cells per sample and and Panel E and F show results with 1000 cells per sample, across biological sample sizes of $n = 28$, 36, and 48. Boxplots summarize performance across simulation replicates for each method. Higher power indicates greater sensitivity for detecting truly DEGs.

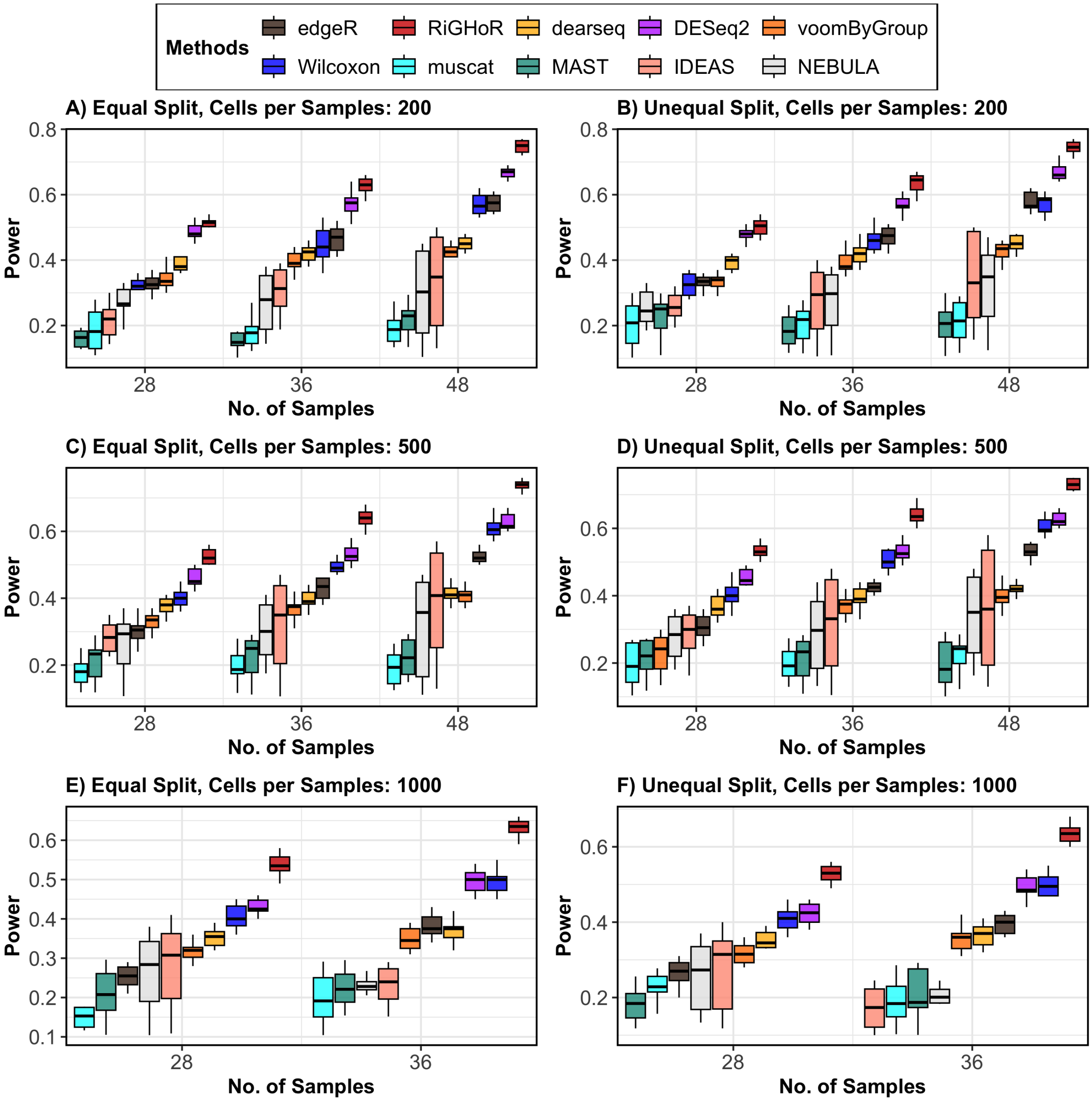


**SFigure** 19: **Statistical power evaluation in the two-group simulations**. This panel plot summarizes the performance of RiGHoR and competing methods under two-group differential expression simulations with 10,000 genes, 10% truly differentially expressed genes (DEGs), and a fold-change of 2. These simulations were generated from a negative binomial outcome distribution, with group heteroscedasticity present and additional zero inflation. Panels A and B show results with approximately 200 cells per sample under equal (50%/50%) and unequal group split (70%/30%), respectively, while Panels C and D show the corresponding results with 500 cells per sample and and Panel E and F show results with 1000 cells per sample, across biological sample sizes of $n = 28$, 36, and 48. Boxplots summarize performance across simulation replicates for each method. Higher power indicates greater sensitivity for detecting truly DEGs.

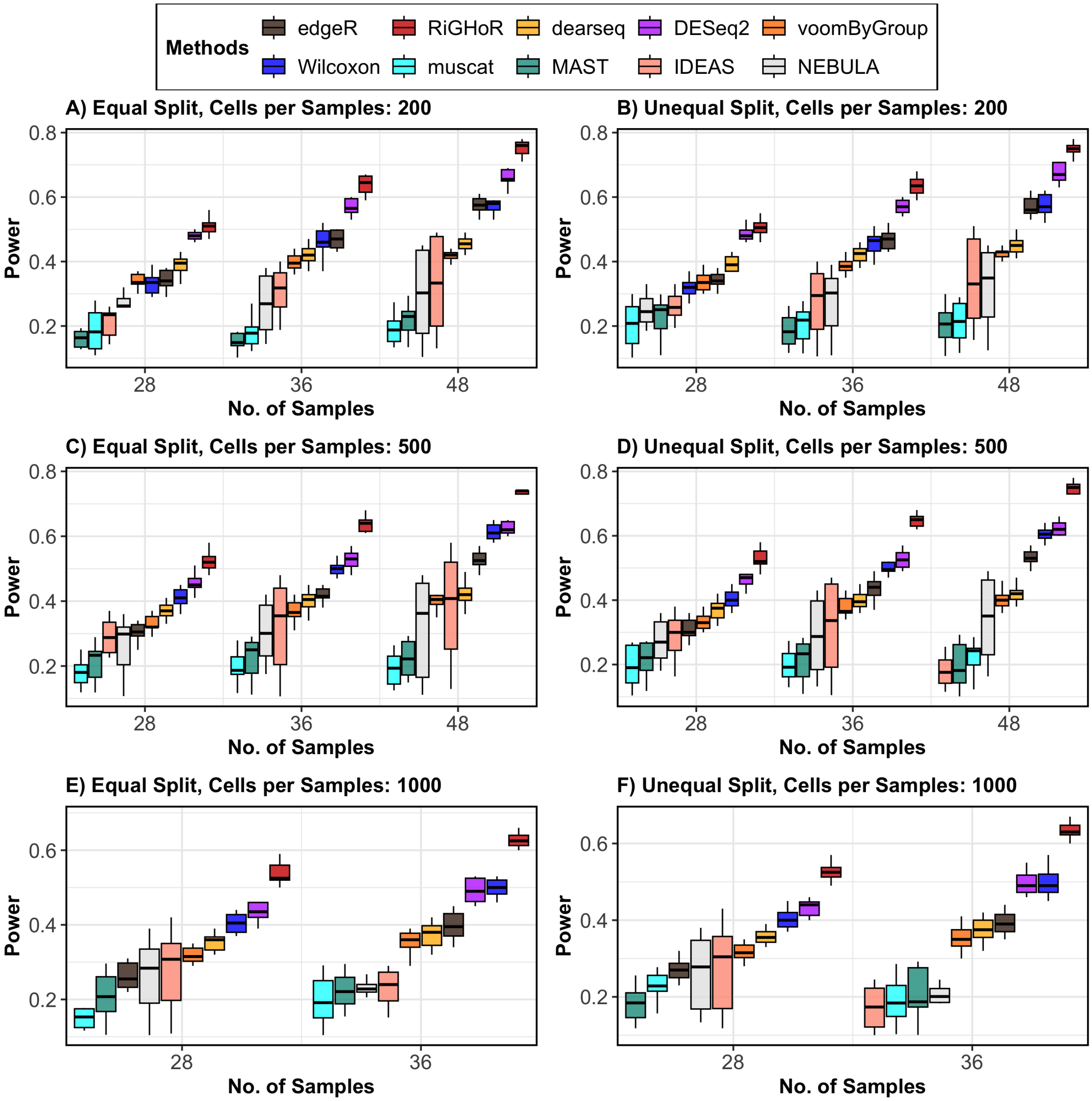


**SFigure** 20: **Statistical power evaluation in the two-group simulations**. This panel plot summarizes the performance of RiGHoR and competing methods under two-group differential expression simulations with 10,000 genes, 10% truly differentially expressed genes (DEGs), and a fold-change of 2. These simulations were generated from a negative binomial outcome distribution, with no group heteroscedasticity present and with additional zero inflation. Panels A and B show results with approximately 200 cells per sample under equal (50%/50%) and unequal group split (70%/30%), respectively, while Panels C and D show the corresponding results with 500 cells per sample and and Panel E and F show results with 1000 cells per sample, across biological sample sizes of $n = 28$, 36, and 48. Boxplots summarize performance across simulation replicates for each method. Higher power indicates greater sensitivity for detecting truly DEGs.

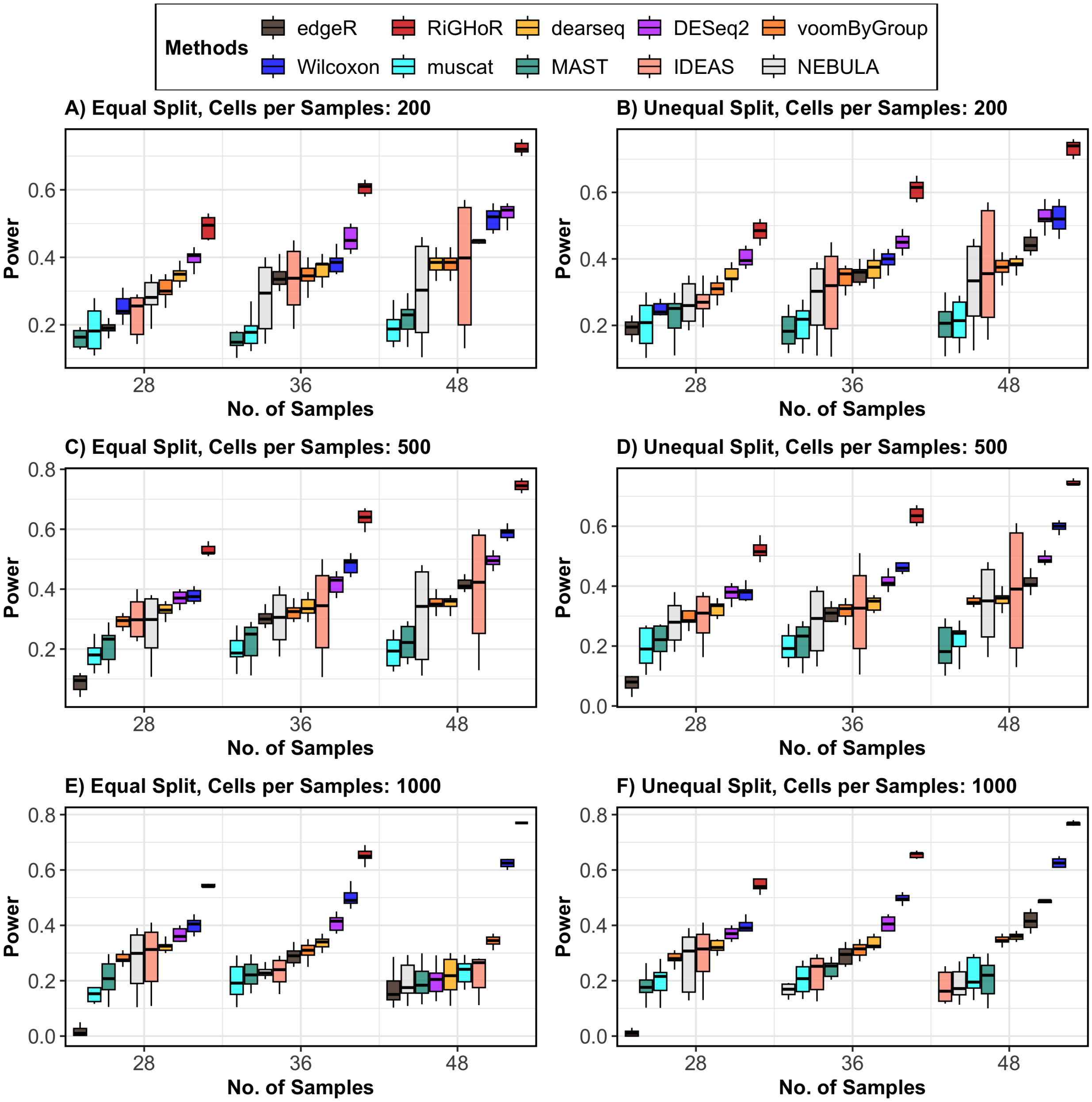


**SFigure** 21: **Statistical power evaluation in the two-group simulations**. This panel plot summarizes the performance of RiGHoR and competing methods under two-group differential expression simulations with 10,000 genes, 10% truly differentially expressed genes (DEGs), and a fold-change of 2. These simulations were generated from a Conway-Maxwell-Poisson outcome distribution, with group heteroscedasticity present and no additional zero inflation. Panels A and B show results with approximately 200 cells per sample under equal (50%/50%) and unequal group split (70%/30%), respectively, while Panels C and D show the corresponding results with 500 cells per sample and and Panel E and F show results with 1000 cells per sample, across biological sample sizes of $n = 28$, 36, and 48. Boxplots summarize performance across simulation replicates for each method. Higher power indicates greater sensitivity for detecting truly DEGs.

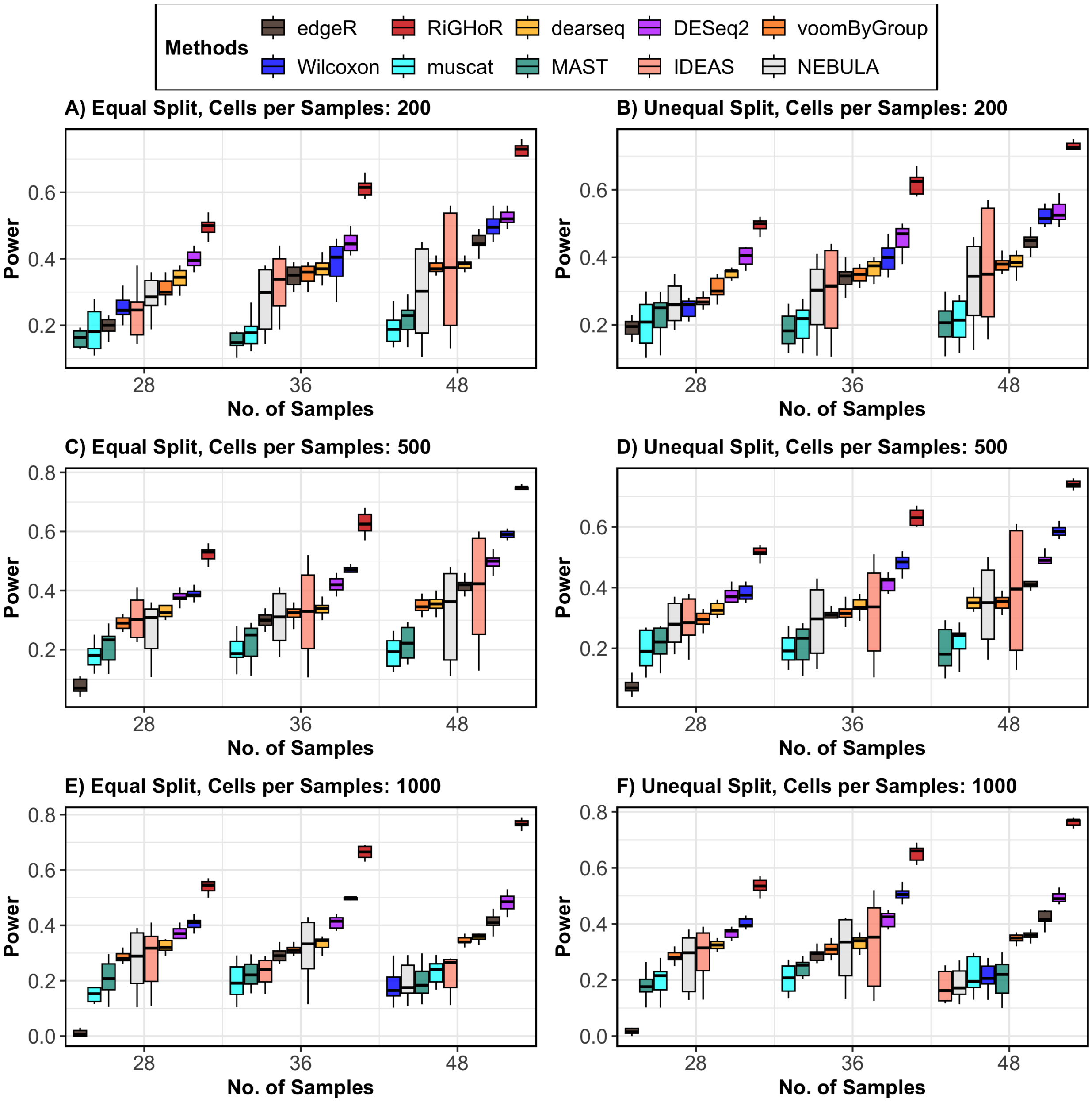


**SFigure** 22: **Statistical power evaluation in the two-group simulations**. This panel plot summarizes the performance of RiGHoR and competing methods under two-group differential expression simulations with 10,000 genes, 10% truly differentially expressed genes (DEGs), and a fold-change of 2. These simulations were generated from a Conway-Maxwell-Poisson outcome distribution, with no group heteroscedasticity present and no additional zero inflation. Panels A and B show results with approximately 200 cells per sample under equal (50%/50%) and unequal group split (70%/30%), respectively, while Panels C and D show the corresponding results with 500 cells per sample and and Panel E and F show results with 1000 cells per sample, across biological sample sizes of $n = 28$, 36, and 48. Boxplots summarize performance across simulation replicates for each method. Higher power indicates greater sensitivity for detecting truly DEGs.

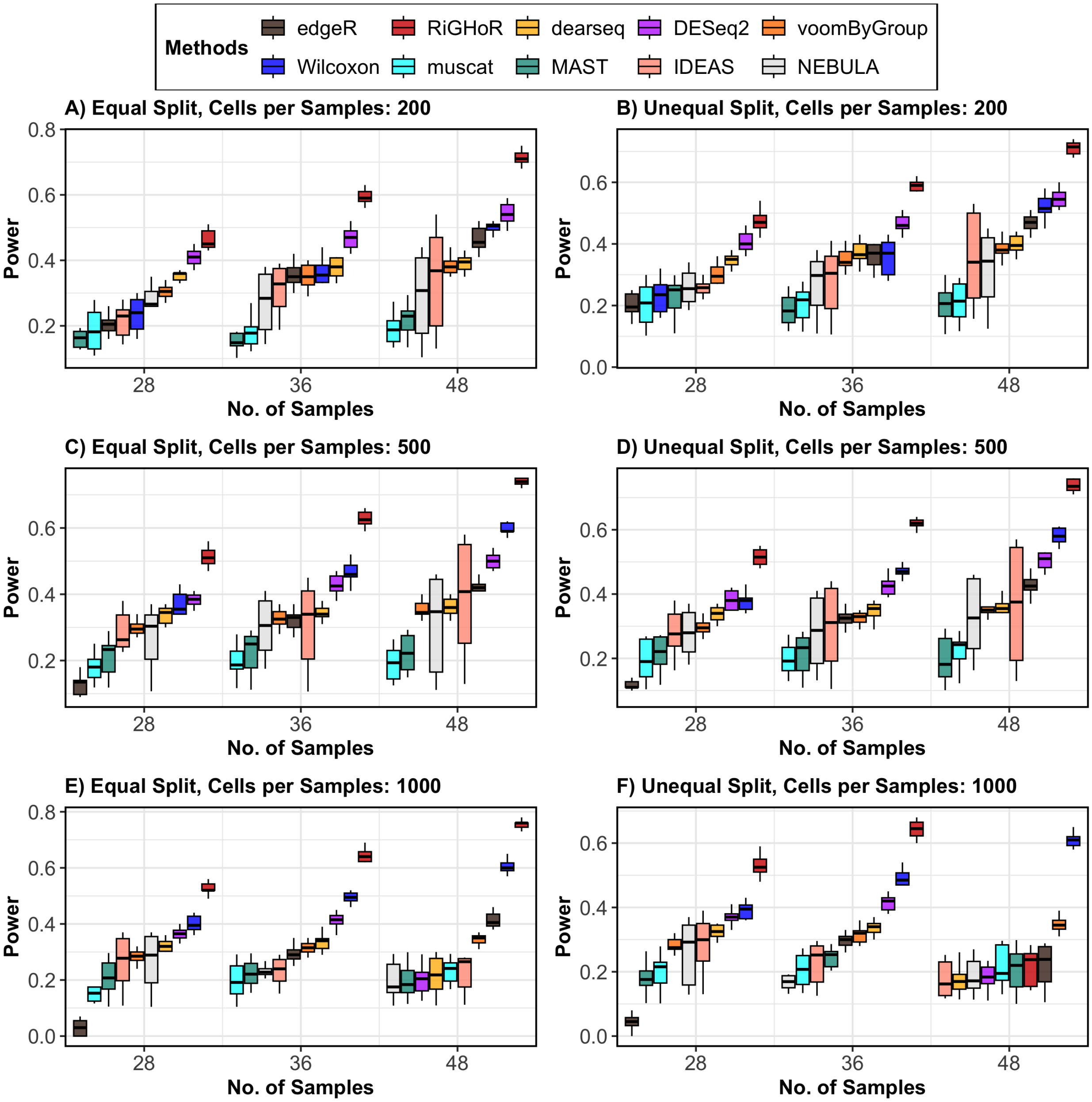


**SFigure** 23: **Statistical power evaluation in the two-group simulations**. This panel plot summarizes the performance of RiGHoR and competing methods under two-group differential expression simulations with 10,000 genes, 10% truly differentially expressed genes (DEGs), and a fold-change of 2. These simulations were generated from a Conway-Maxwell-Poisson outcome distribution, with group heteroscedasticity present and additional zero inflation. Panels A and B show results with approximately 200 cells per sample under equal (50%/50%) and unequal group split (70%/30%), respectively, while Panels C and D show the corresponding results with 500 cells per sample and and Panel E and F show results with 1000 cells per sample, across biological sample sizes of $n = 28$, 36, and 48. Boxplots summarize performance across simulation replicates for each method. Higher power indicates greater sensitivity for detecting truly DEGs.

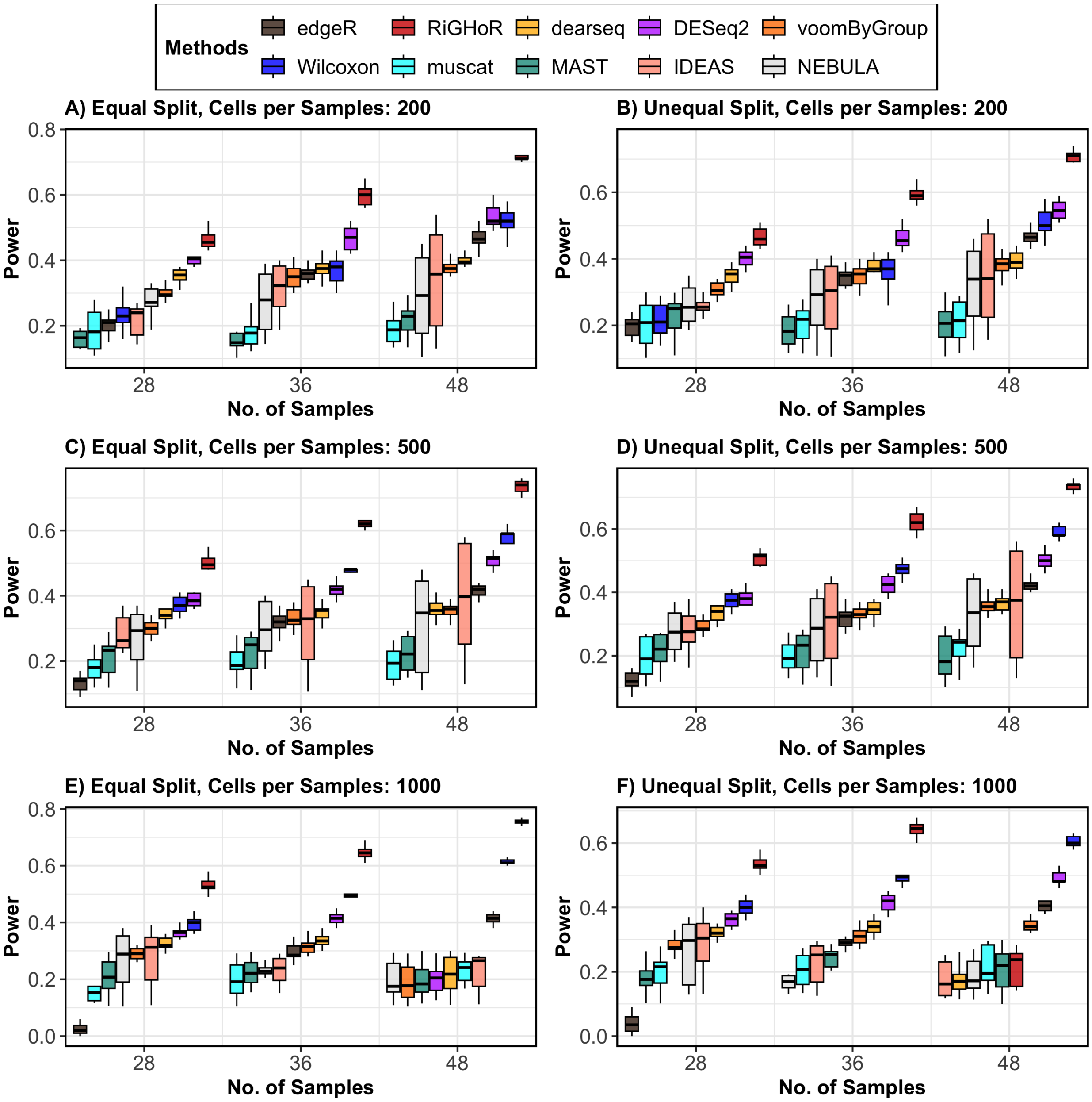


**SFigure** 24: **Statistical power evaluation in the two-group simulations**. This panel plot summarizes the performance of RiGHoR and competing methods under two-group differential expression simulations with 10,000 genes, 10% truly differentially expressed genes (DEGs), and a fold-change of 2. These simulations were generated from a Conway-Maxwell-Poisson outcome distribution, with no group heteroscedasticity present and with additional zero inflation. Panels A and B show results with approximately 200 cells per sample under equal (50%/50%) and unequal group split (70%/30%), respectively, while Panels C and D show the corresponding results with 500 cells per sample and and Panel E and F show results with 1000 cells per sample, across biological sample sizes of $n = 28$, 36, and 48. Boxplots summarize performance across simulation replicates for each method. Higher power indicates greater sensitivity for detecting truly DEGs.

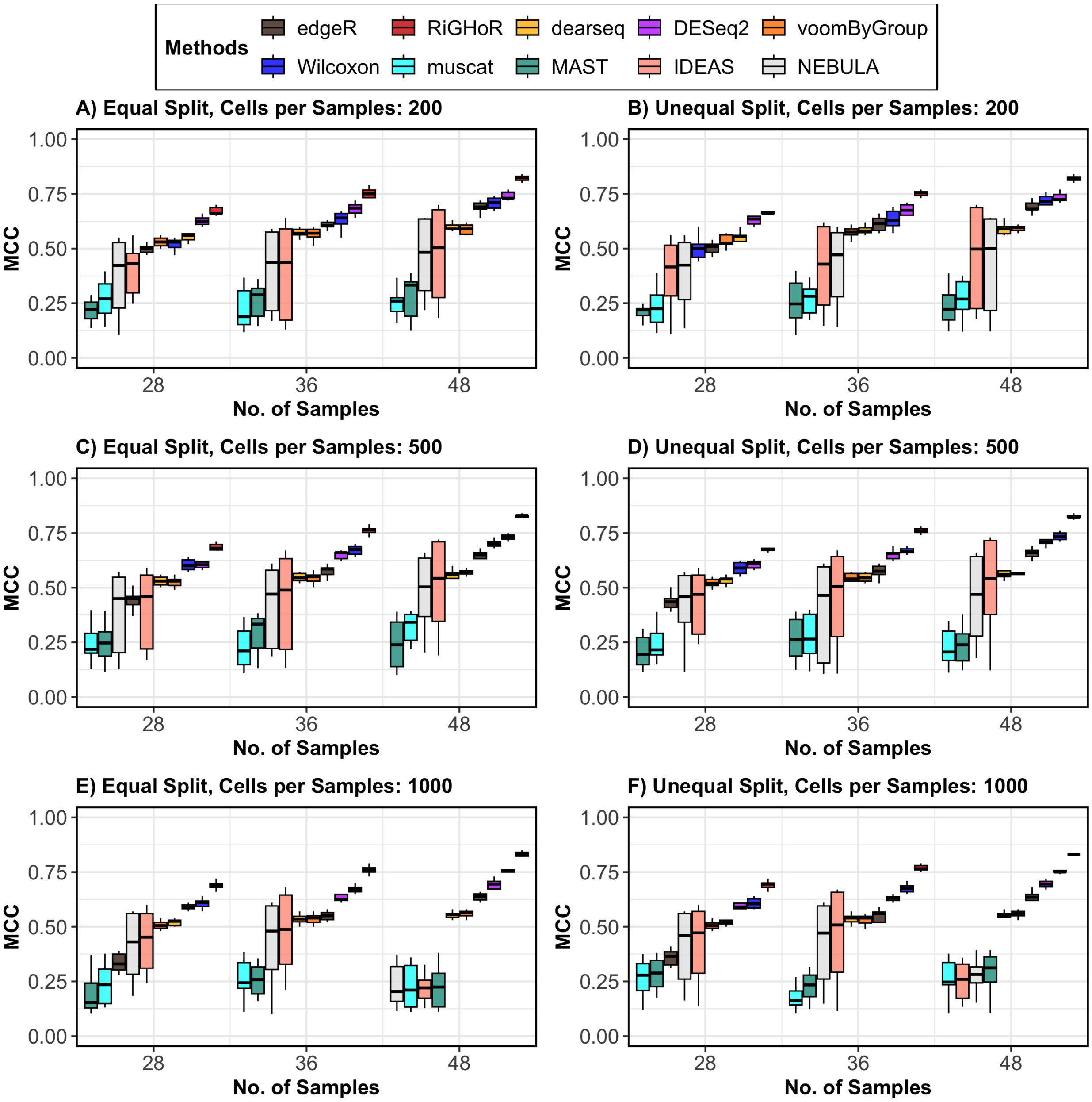


**SFigure** 25: **MCC score evaluation in the two-group simulations**. This panel plot summarizes the Matthews correlation coefficient (MCC) for RiGHoR and competing methods under two-group differential expression simulations with 10,000 genes, 10% truly differentially expressed genes (DEGs), and a fold-change of 2. These simulations were generated from a negative binomial outcome distribution, with group heteroscedasticity and no additional zero inflation. Panels A and B show results with approximately 200 cells per sample under equal (50%/50%) and unequal group splits (70%/30%), respectively; Panels C and D show the corresponding results with approximately 500 cells per sample; and Panels E and F show results with approximately 1000 cells per sample. Within each setting, results are shown across biological sample sizes of $n = 28$, 36, and 48. Boxplots summarize MCC scores across simulation replicates for each method, with higher scores indicating better performance.

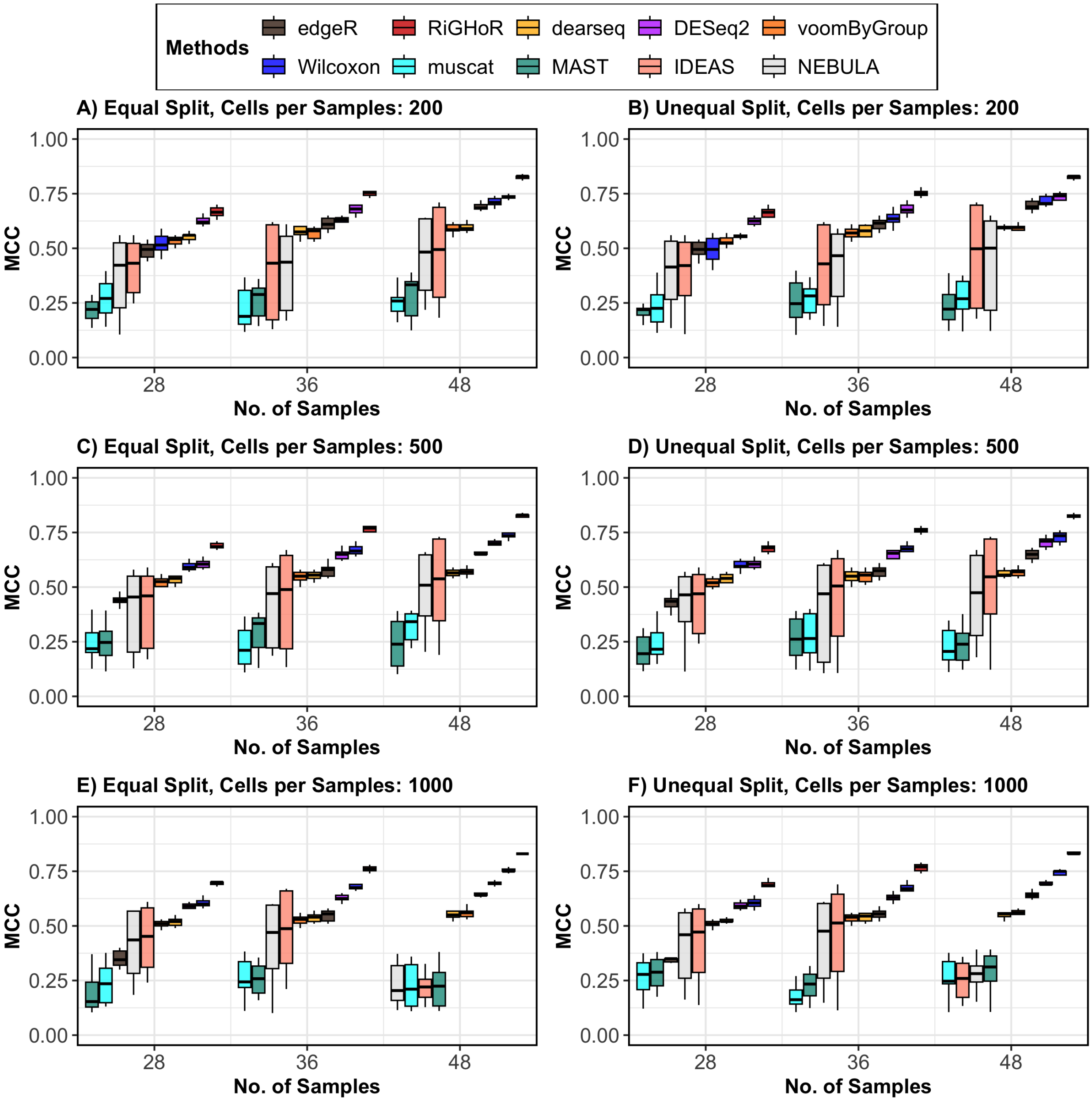


**SFigure** 26: **MCC score evaluation in the two-group simulations**. This panel plot summarizes the Matthews correlation coefficient (MCC) for RiGHoR and competing methods under two-group differential expression simulations with 10,000 genes, 10% truly differentially expressed genes (DEGs), and a fold-change of 2. These simulations were generated from a negative binomial outcome distribution, with no group heteroscedasticity and no additional zero inflation. Panels A and B show results with approximately 200 cells per sample under equal (50%/50%) and unequal group splits (70%/30%), respectively; Panels C and D show the corresponding results with approximately 500 cells per sample; and Panels E and F show results with approximately 1000 cells per sample. Within each setting, results are shown across biological sample sizes of $n = 28$, 36, and 48. Boxplots summarize MCC scores across simulation replicates for each method, with higher scores indicating better performance.

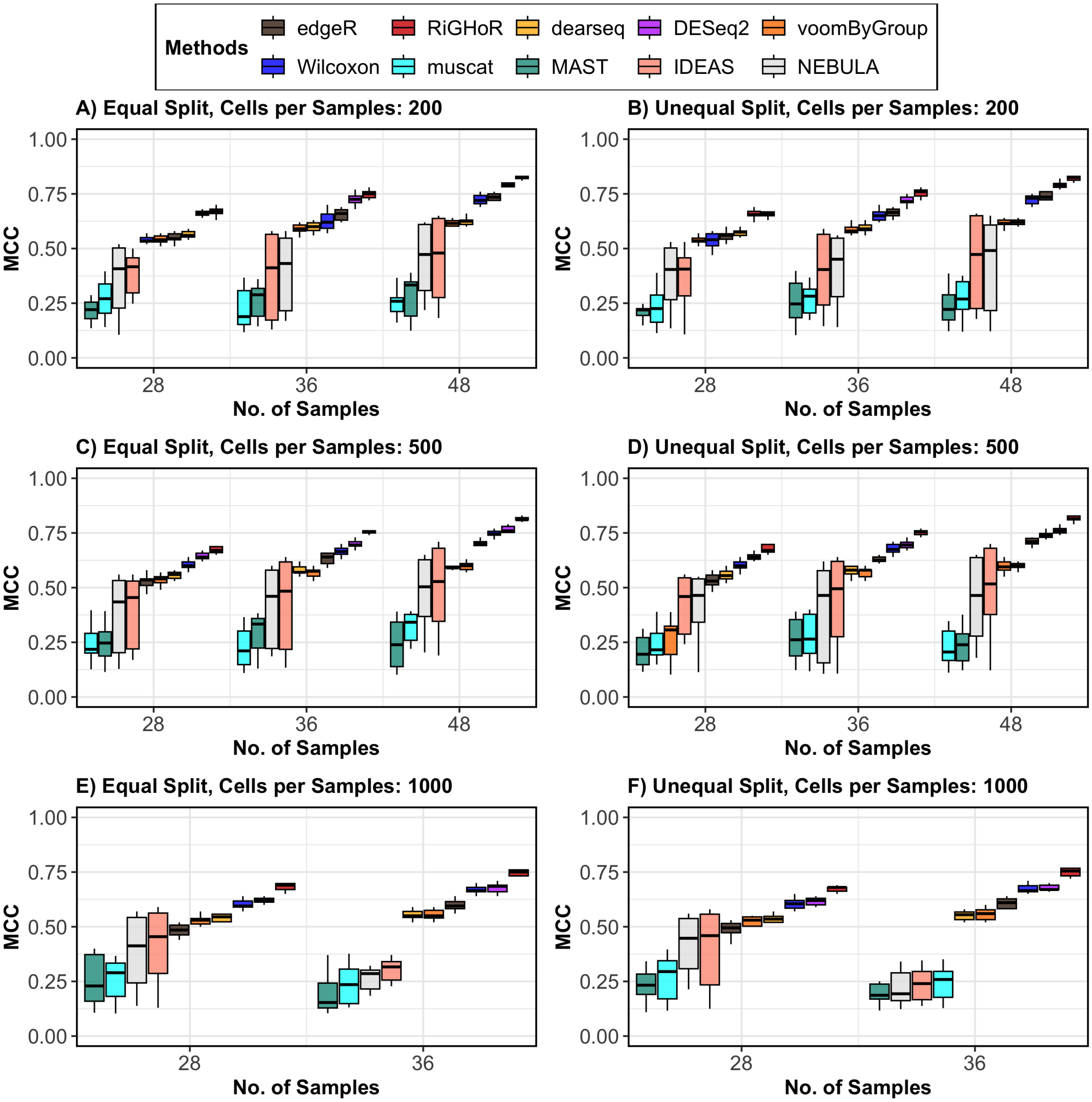


**SFigure** 27: **MCC score evaluation in the two-group simulations**. This panel plot summarizes the Matthews correlation coefficient (MCC) for RiGHoR and competing methods under two-group differential expression simulations with 10,000 genes, 10% truly differentially expressed genes (DEGs), and a fold-change of 2. These simulations were generated from a negative binomial outcome distribution, with group heteroscedasticity and additional zero inflation. Panels A and B show results with approximately 200 cells per sample under equal (50%/50%) and unequal group splits (70%/30%), respectively; Panels C and D show the corresponding results with approximately 500 cells per sample; and Panels E and F show results with approximately 1000 cells per sample. Within each setting, results are shown across biological sample sizes of $n = 28$, 36, and 48. Boxplots summarize MCC scores across simulation replicates for each method, with higher scores indicating better performance.

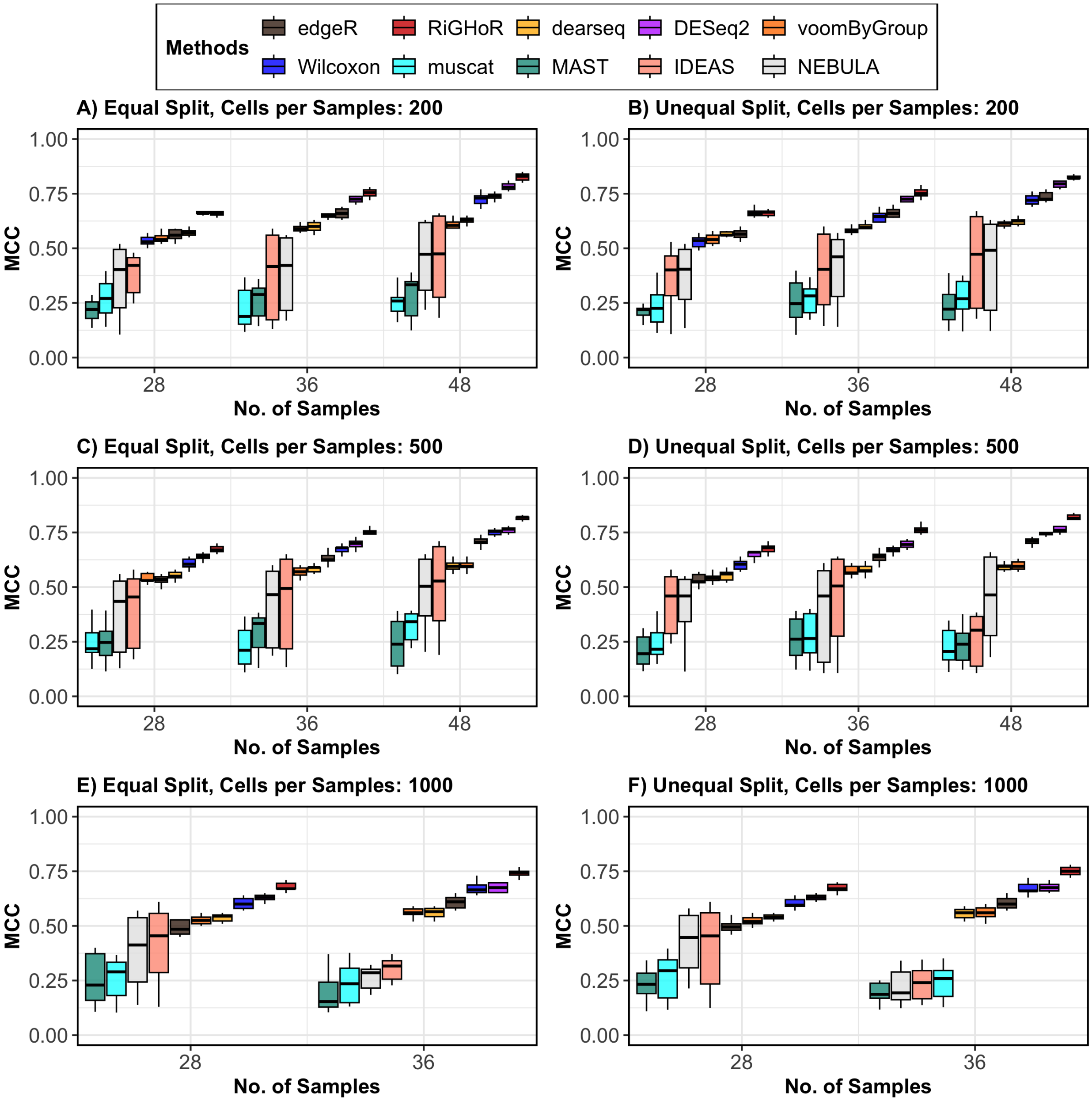


**SFigure** 28: **MCC score evaluation in the two-group simulations**. This panel plot summarizes the Matthews correlation coefficient (MCC) for RiGHoR and competing methods under two-group differential expression simulations with 10,000 genes, 10% truly differentially expressed genes (DEGs), and a fold-change of 2. These simulations were generated from a negative binomial outcome distribution, with no group heteroscedasticity and with additional zero inflation. Panels A and B show results with approximately 200 cells per sample under equal (50%/50%) and unequal group splits (70%/30%), respectively; Panels C and D show the corresponding results with approximately 500 cells per sample; and Panels E and F show results with approximately 1000 cells per sample. Within each setting, results are shown across biological sample sizes of $n = 28$, 36, and 48. Boxplots summarize MCC scores across simulation replicates for each method, with higher scores indicating better performance.

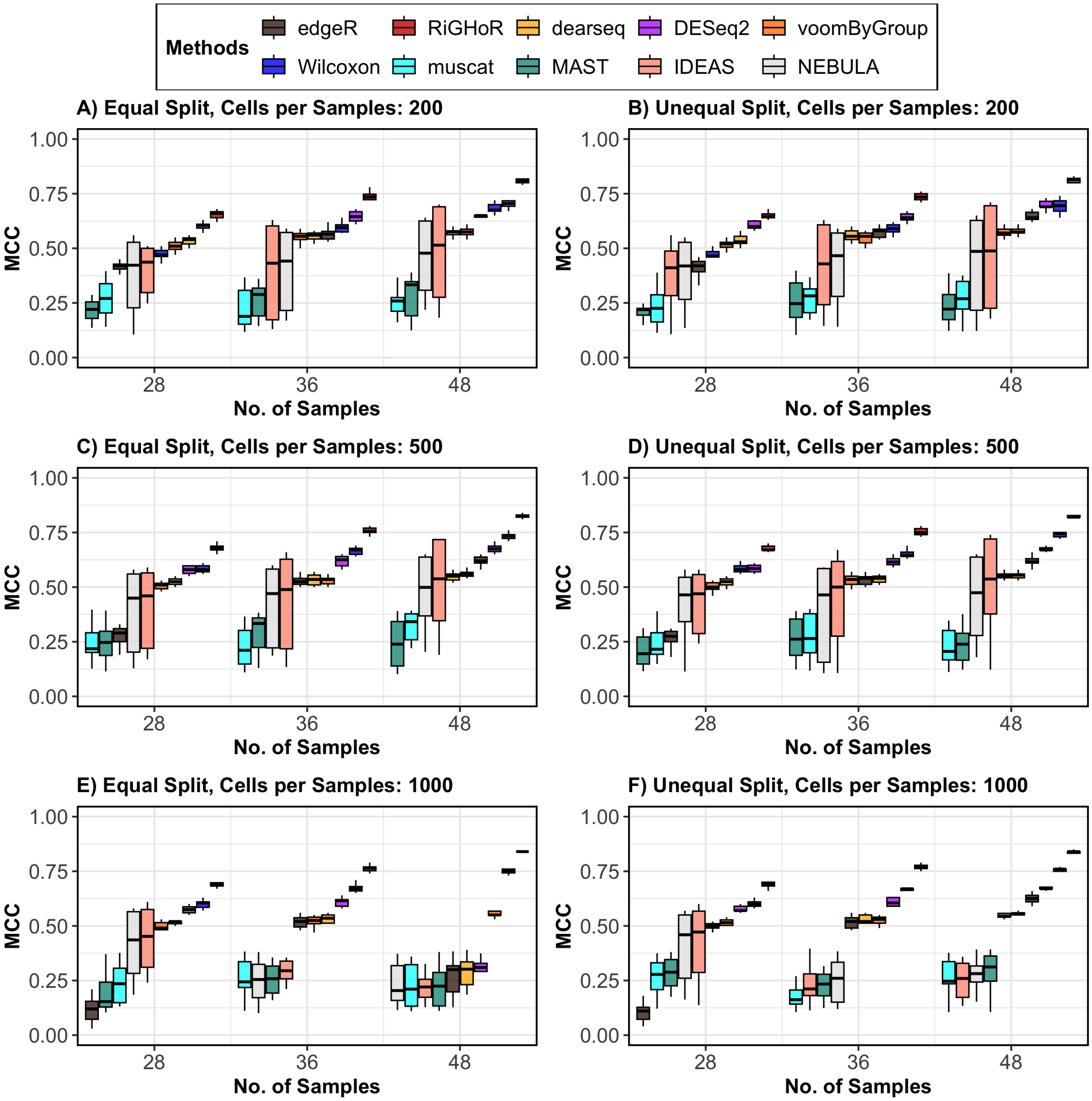


**SFigure** 29: **MCC score evaluation in the two-group simulations**. This panel plot summarizes the Matthews correlation coefficient (MCC) for RiGHoR and competing methods under two-group differential expression simulations with 10,000 genes, 10% truly differentially expressed genes (DEGs), and a fold-change of 2. These simulations were generated from a Conway-Maxwell-Poisson outcome distribution, with group heteroscedasticity and no additional zero inflation. Panels A and B show results with approximately 200 cells per sample under equal (50%/50%) and unequal group splits (70%/30%), respectively; Panels C and D show the corresponding results with approximately 500 cells per sample; and Panels E and F show results with approximately 1000 cells per sample. Within each setting, results are shown across biological sample sizes of $n = 28$, 36, and 48. Boxplots summarize MCC scores across simulation replicates for each method, with higher scores indicating better performance.

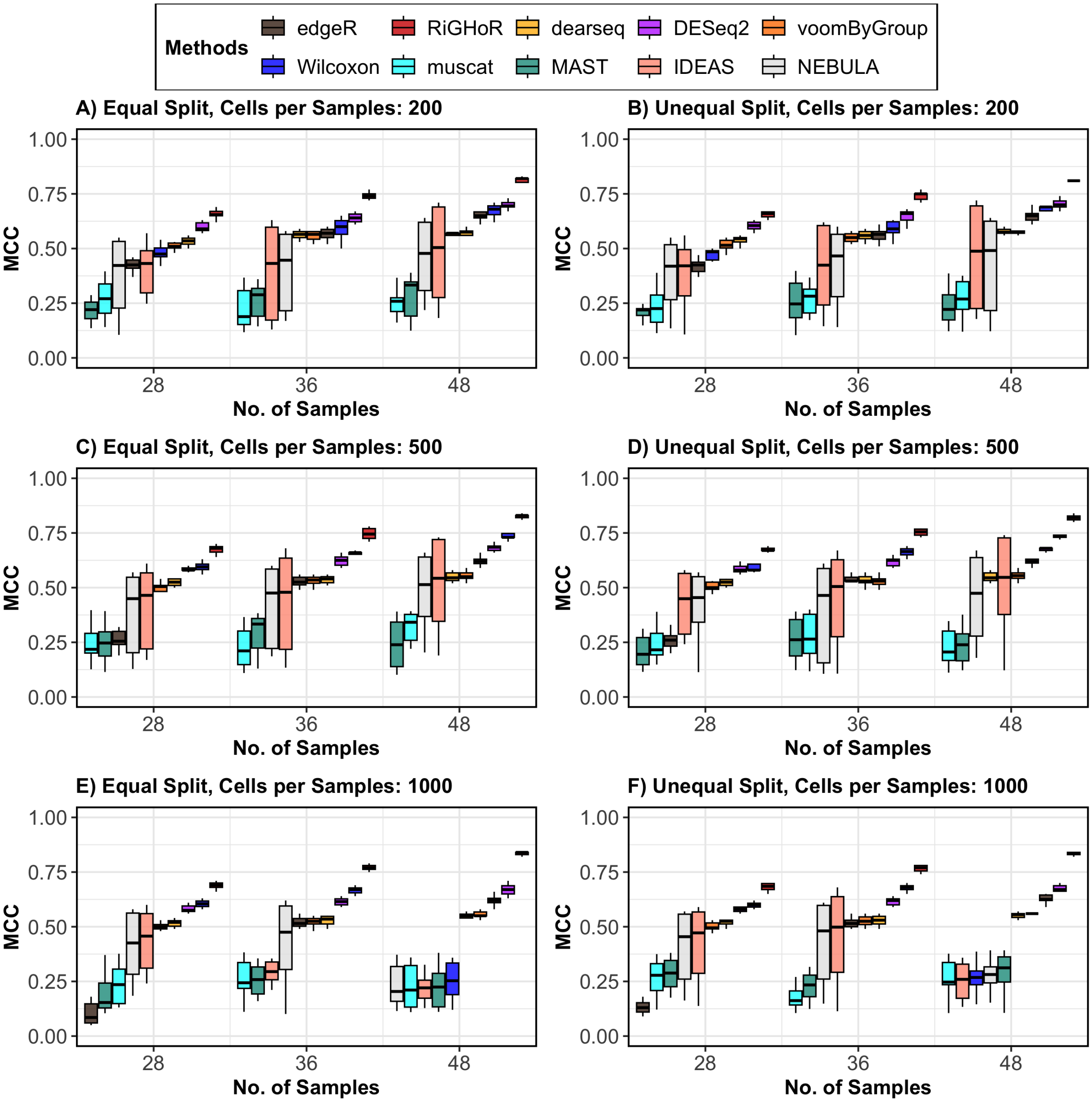


**SFigure** 30: **MCC score evaluation in the two-group simulations**. This panel plot summarizes the Matthews correlation coefficient (MCC) for RiGHoR and competing methods under two-group differential expression simulations with 10,000 genes, 10% truly differentially expressed genes (DEGs), and a fold-change of 2. These simulations were generated from a Conway-Maxwell-Poisson outcome distribution, with no group heteroscedasticity and no additional zero inflation. Panels A and B show results with approximately 200 cells per sample under equal (50%/50%) and unequal group splits (70%/30%), respectively; Panels C and D show the corresponding results with approximately 500 cells per sample; and Panels E and F show results with approximately 1000 cells per sample. Within each setting, results are shown across biological sample sizes of $n = 28$, 36, and 48. Boxplots summarize MCC scores across simulation replicates for each method, with higher scores indicating better performance.

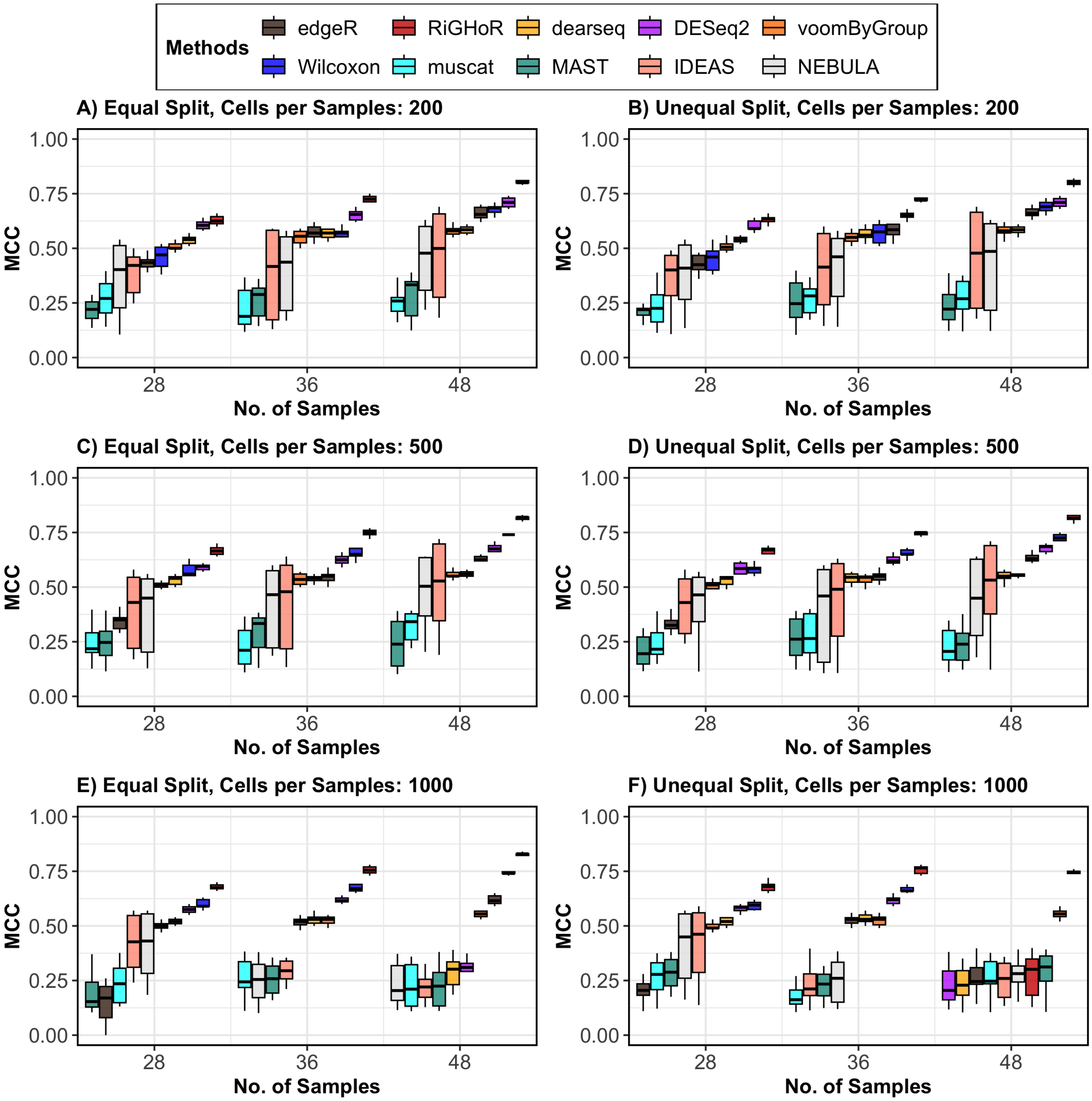


**SFigure** 31: **MCC score evaluation in the two-group simulations**. This panel plot summarizes the Matthews correlation coefficient (MCC) for RiGHoR and competing methods under two-group differential expression simulations with 10,000 genes, 10% truly differentially expressed genes (DEGs), and a fold-change of 2. These simulations were generated from a Conway-Maxwell-Poisson outcome distribution, with group heteroscedasticity and additional zero inflation. Panels A and B show results with approximately 200 cells per sample under equal (50%/50%) and unequal group splits (70%/30%), respectively; Panels C and D show the corresponding results with approximately 500 cells per sample; and Panels E and F show results with approximately 1000 cells per sample. Within each setting, results are shown across biological sample sizes of $n = 28$, 36, and 48. Boxplots summarize MCC scores across simulation replicates for each method, with higher scores indicating better performance.

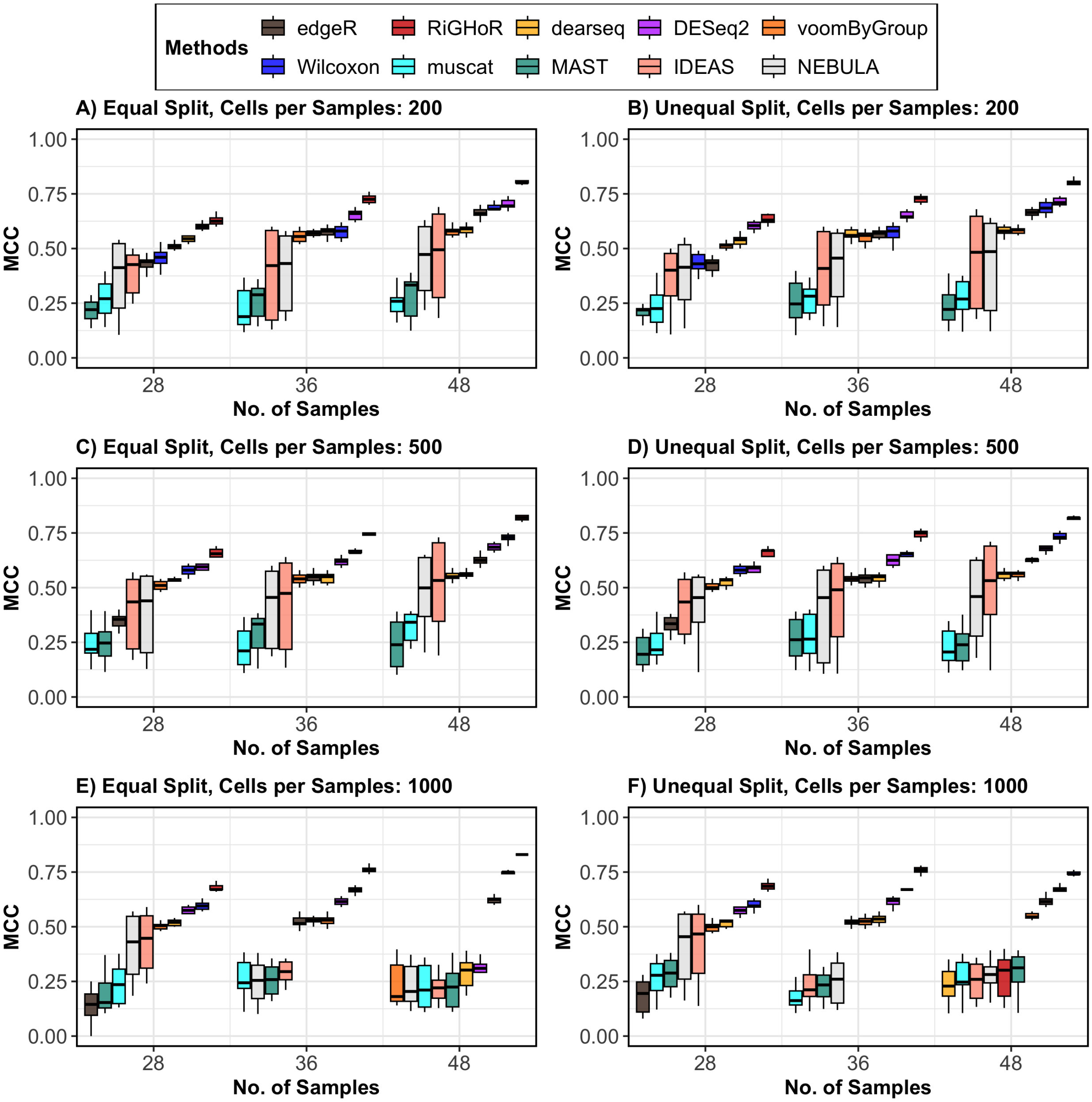


**SFigure** 32: **MCC score evaluation in the two-group simulations**. This panel plot summarizes the Matthews correlation coefficient (MCC) for RiGHoR and competing methods under two-group differential expression simulations with 10,000 genes, 10% truly differentially expressed genes (DEGs), and a fold-change of 2. These simulations were generated from a Conway-Maxwell-Poisson outcome distribution, with no group heteroscedasticity and with additional zero inflation. Panels A and B show results with approximately 200 cells per sample under equal (50%/50%) and unequal group splits (70%/30%), respectively; Panels C and D show the corresponding results with approximately 500 cells per sample; and Panels E and F show results with approximately 1000 cells per sample. Within each setting, results are shown across biological sample sizes of $n = 28$, 36, and 48. Boxplots summarize MCC scores across simulation replicates for each method, with higher scores indicating better performance.

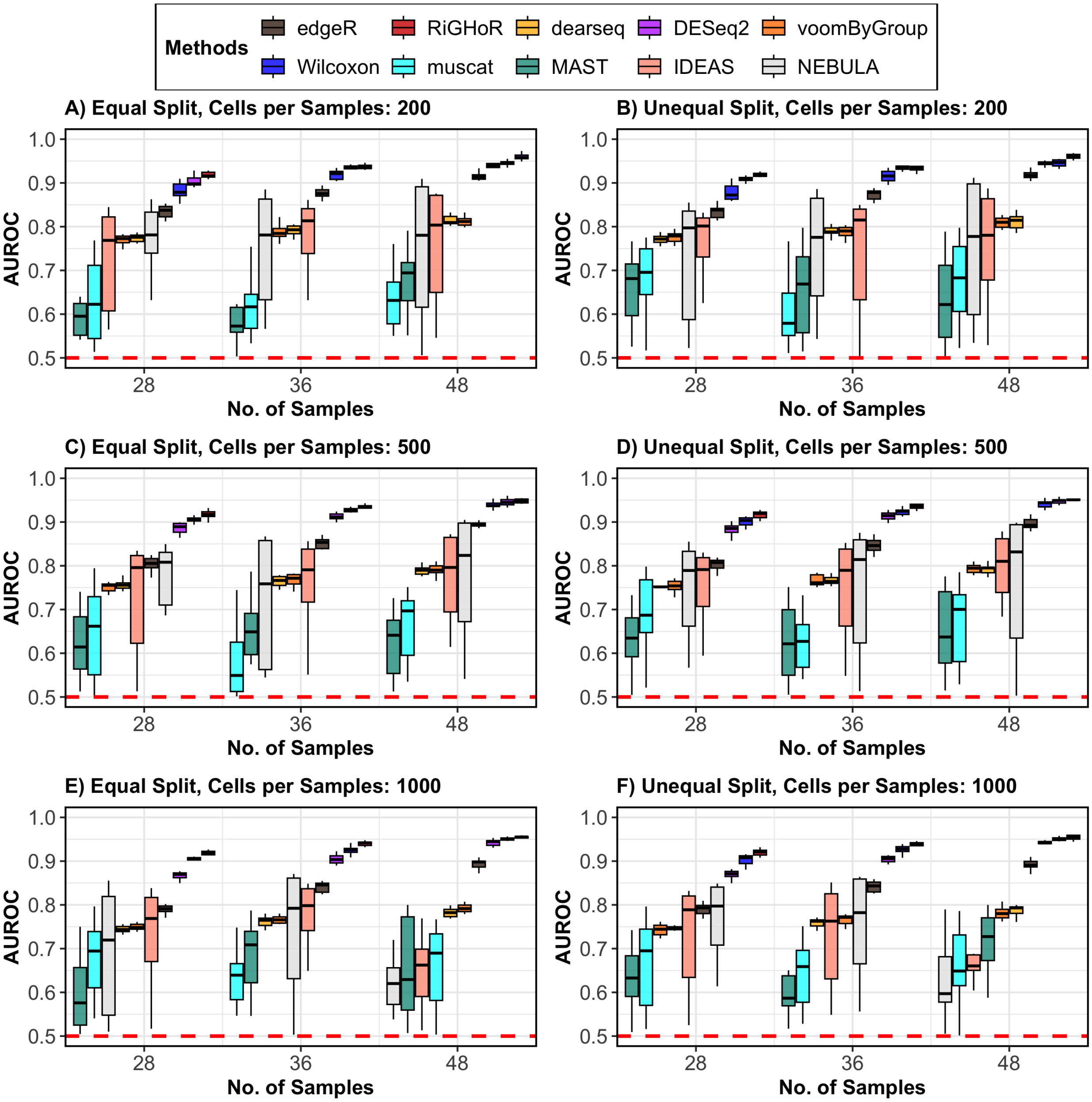


**SFigure** 33: **AUROC score evaluation in the two-group simulations**. This panel plot summarizes the Area Under the Receiver Operating Characteristic curve (AUROC) for RiGHoR and competing methods under two-group differential expression simulations with 10,000 genes, 10% truly differentially expressed genes (DEGs), and a fold-change of 2. These simulations were generated from a negative binomial outcome distribution, with group heteroscedasticity and no additional zero inflation. Panels A and B show results with approximately 200 cells per sample under equal (50%/50%) and unequal group splits (70%/30%), respectively; Panels C and D show the corresponding results with approximately 500 cells per sample; and Panels E and F show results with approximately 1000 cells per sample. Within each setting, results are shown across biological sample sizes of $n = 28$, 36, and 48. Boxplots summarize AUROC scores across simulation replicates for each method, with higher scores indicating better performance.

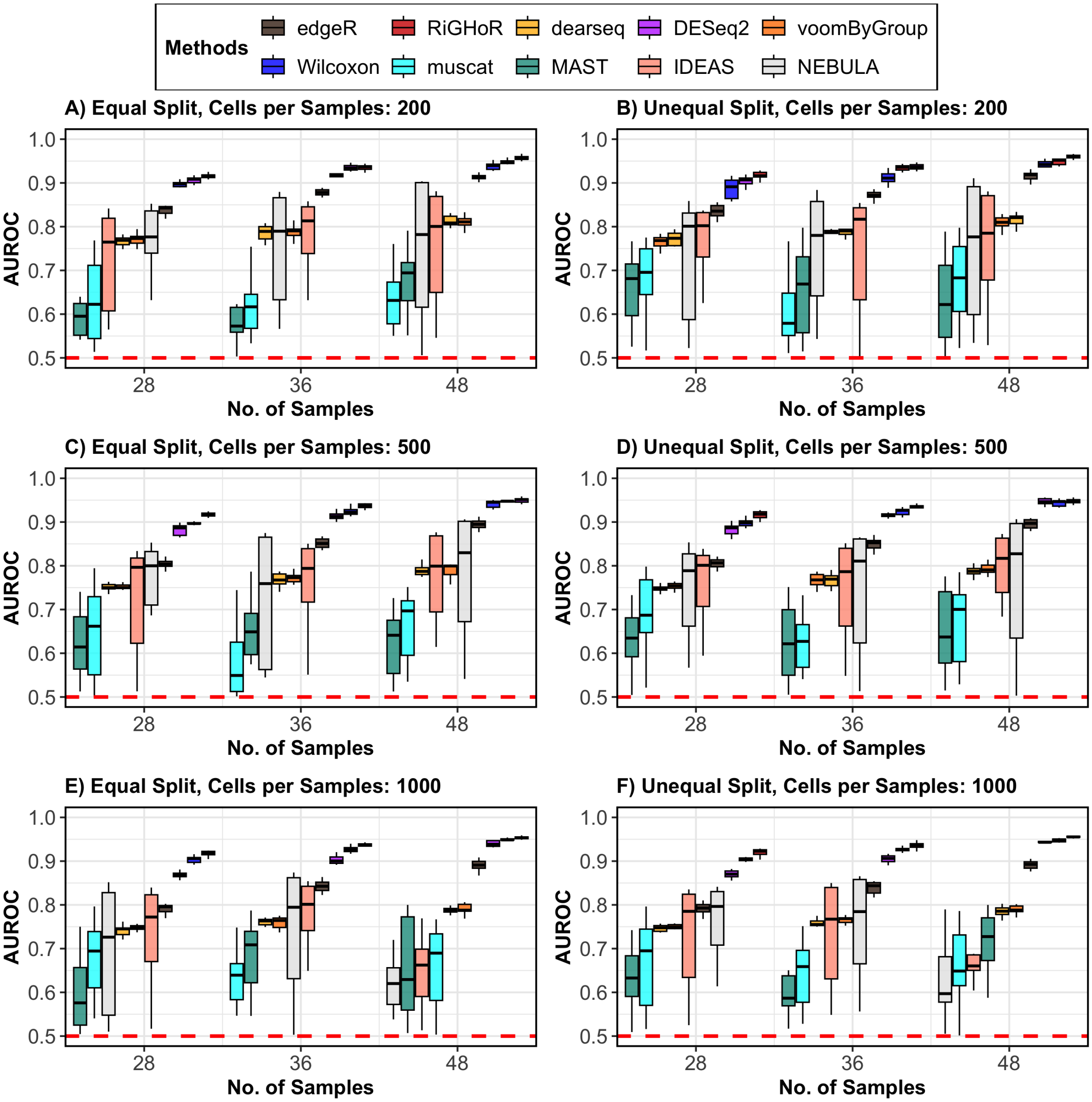


**SFigure** 34: **AUROC score evaluation in the two-group simulations**. This panel plot summarizes the Area Under the Receiver Operating Characteristic curve (AUROC) for RiGHoR and competing methods under two-group differential expression simulations with 10,000 genes, 10% truly differentially expressed genes (DEGs), and a fold-change of 2. These simulations were generated from a negative binomial outcome distribution, with no group heteroscedasticity and no additional zero inflation. Panels A and B show results with approximately 200 cells per sample under equal (50%/50%) and unequal group splits (70%/30%), respectively; Panels C and D show the corresponding results with approximately 500 cells per sample; and Panels E and F show results with approximately 1000 cells per sample. Within each setting, results are shown across biological sample sizes of $n = 28$, 36, and 48. Boxplots summarize AUROC scores across simulation replicates for each method, with higher scores indicating better performance.

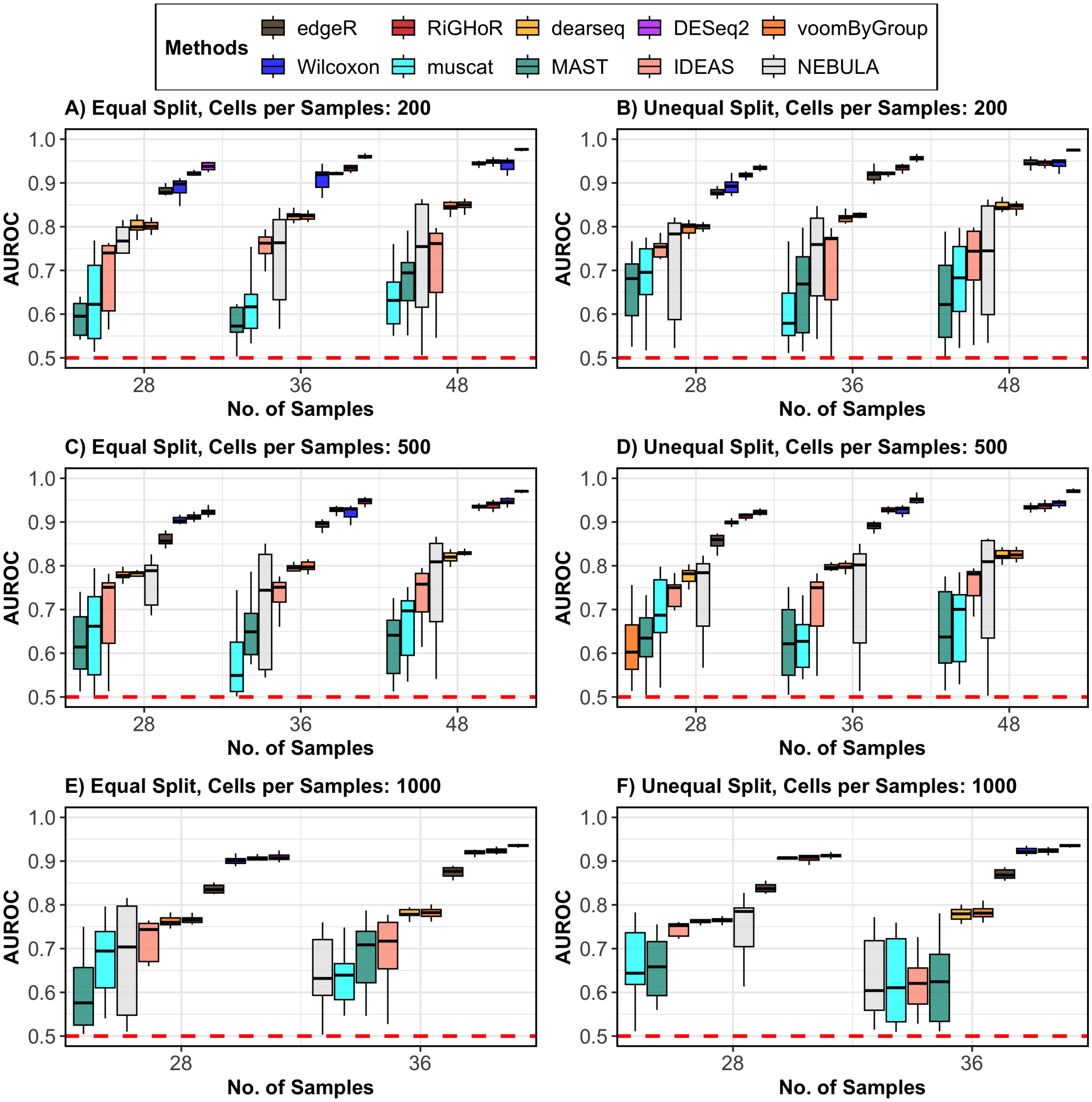


**SFigure** 35: **AUROC score evaluation in the two-group simulations**. This panel plot summarizes the Area Under the Receiver Operating Characteristic curve (AUROC) for RiGHoR and competing methods under two-group differential expression simulations with 10,000 genes, 10% truly differentially expressed genes (DEGs), and a fold-change of 2. These simulations were generated from a negative binomial outcome distribution, with group heteroscedasticity and additional zero inflation. Panels A and B show results with approximately 200 cells per sample under equal (50%/50%) and unequal group splits (70%/30%), respectively; Panels C and D show the corresponding results with approximately 500 cells per sample; and Panels E and F show results with approximately 1000 cells per sample. Within each setting, results are shown across biological sample sizes of $n = 28$, 36, and 48. Boxplots summarize AUROC scores across simulation replicates for each method, with higher scores indicating better performance.

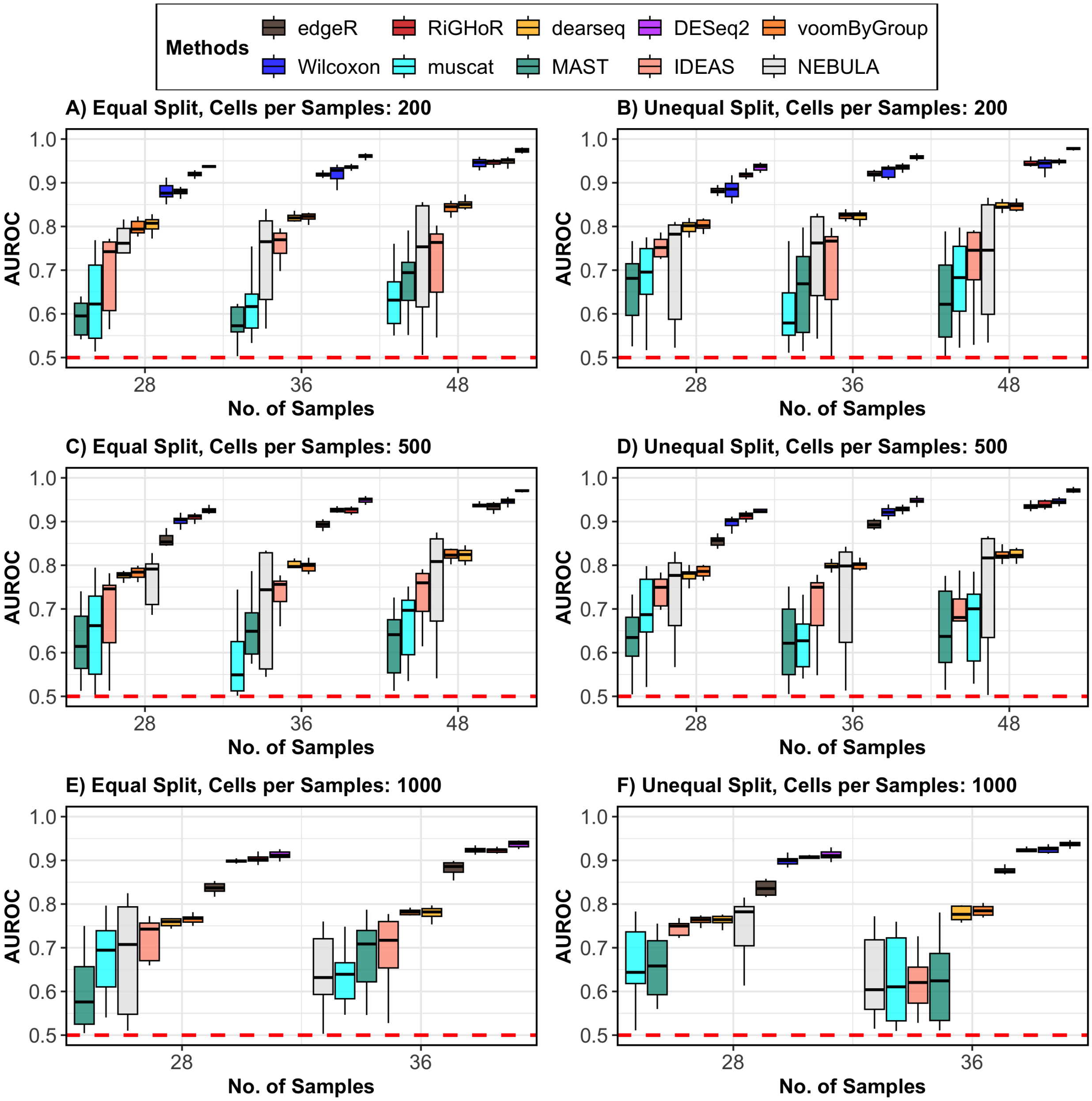


**SFigure** 36: **AUROC score evaluation in the two-group simulations**. This panel plot summarizes the Area Under the Receiver Operating Characteristic curve (AUROC) for RiGHoR and competing methods under two-group differential expression simulations with 10,000 genes, 10% truly differentially expressed genes (DEGs), and a fold-change of 2. These simulations were generated from a negative binomial outcome distribution, with no group heteroscedasticity and with additional zero inflation. Panels A and B show results with approximately 200 cells per sample under equal (50%/50%) and unequal group splits (70%/30%), respectively; Panels C and D show the corresponding results with approximately 500 cells per sample; and Panels E and F show results with approximately 1000 cells per sample. Within each setting, results are shown across biological sample sizes of $n = 28$, 36, and 48. Boxplots summarize AUROC scores across simulation replicates for each method, with higher scores indicating better performance.

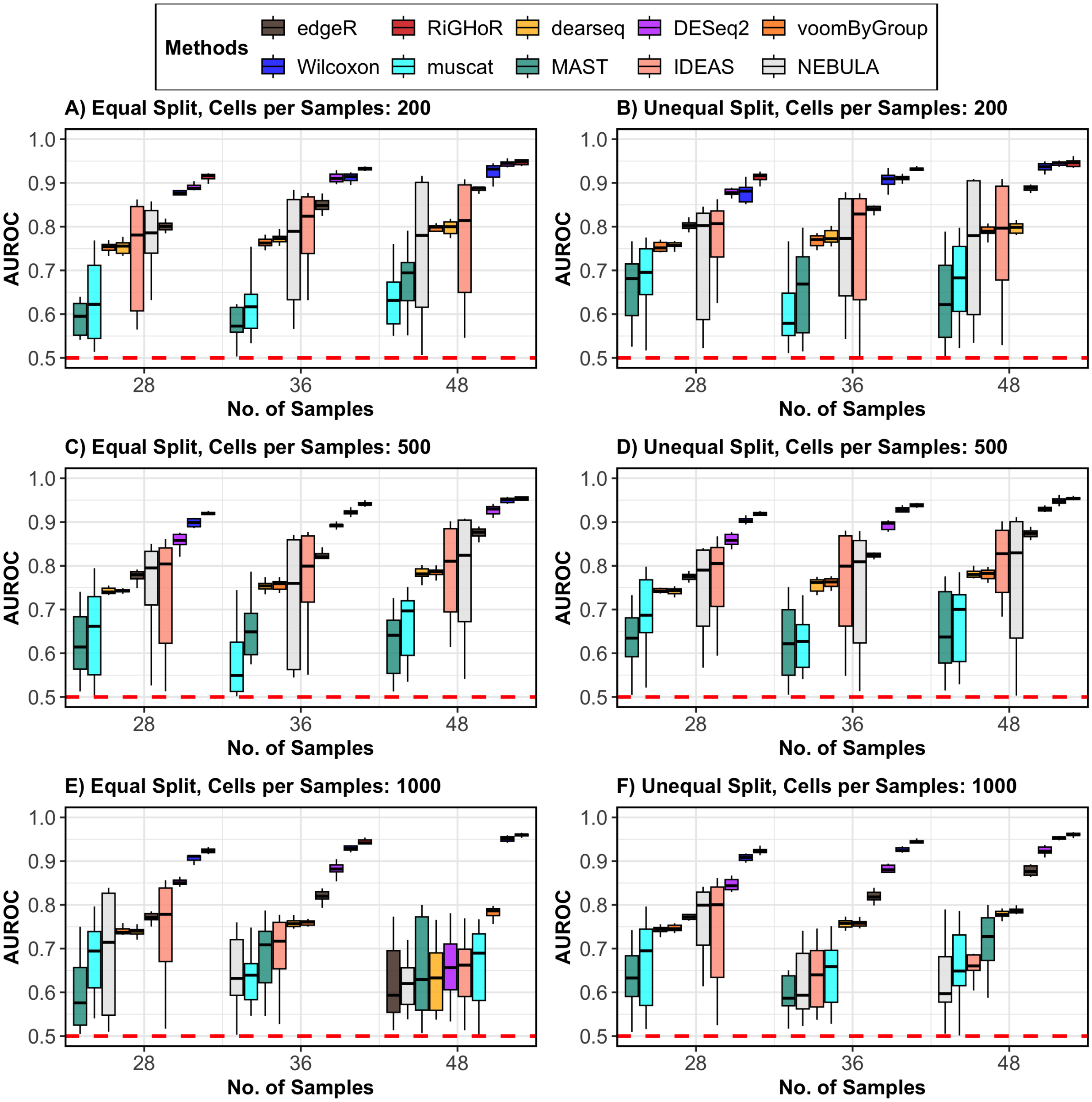


**SFigure 37: AUROC score evaluation in the two-group simulations**. This panel plot summarizes the Area Under the Receiver Operating Characteristic curve (AUROC) for RiGHoR and competing methods under two-group differential expression simulations with 10,000 genes, 10% truly differentially expressed genes (DEGs), and a fold-change of 2. These simulations were generated from a Conway-Maxwell-Poisson outcome distribution, with group heteroscedasticity and no additional zero inflation. Panels A and B show results with approximately 200 cells per sample under equal (50%/50%) and unequal group splits (70%/30%), respectively; Panels C and D show the corresponding results with approximately 500 cells per sample; and Panels E and F show results with approximately 1000 cells per sample. Within each setting, results are shown across biological sample sizes of $n = 28$, 36, and 48. Boxplots summarize AUROC scores across simulation replicates for each method, with higher scores indicating better performance.

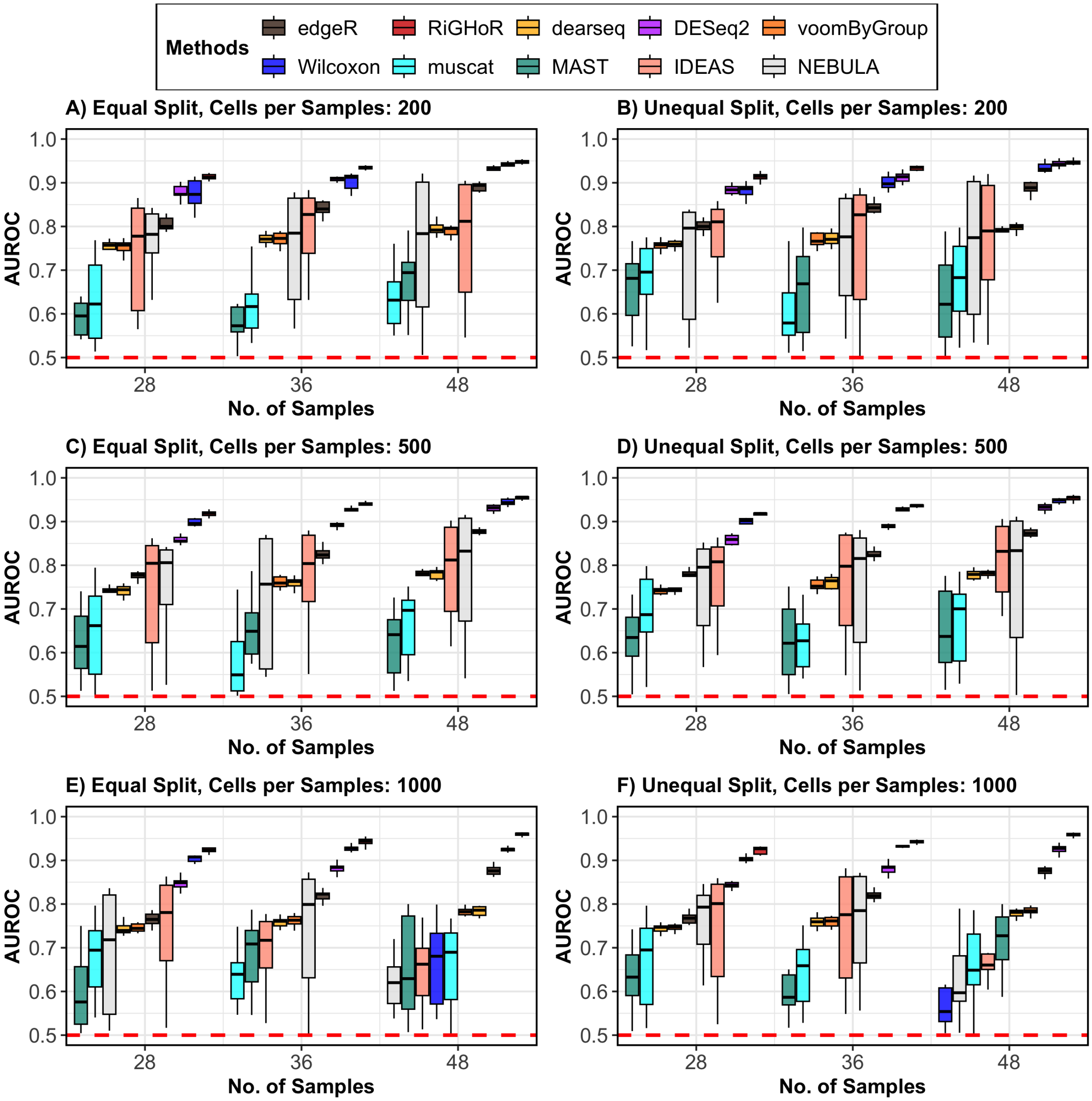


**SFigure** 38: **AUROC score evaluation in the two-group simulations**. This panel plot summarizes the Area Under the Receiver Operating Characteristic curve (AUROC) for RiGHoR and competing methods under two-group differential expression simulations with 10,000 genes, 10% truly differentially expressed genes (DEGs), and a fold-change of 2. These simulations were generated from a Conway-Maxwell-Poisson outcome distribution, with no group heteroscedasticity and no additional zero inflation. Panels A and B show results with approximately 200 cells per sample under equal (50%/50%) and unequal group splits (70%/30%), respectively; Panels C and D show the corresponding results with approximately 500 cells per sample; and Panels E and F show results with approximately 1000 cells per sample. Within each setting, results are shown across biological sample sizes of $n = 28$, 36, and 48. Boxplots summarize AUROC scores across simulation replicates for each method, with higher scores indicating better performance.

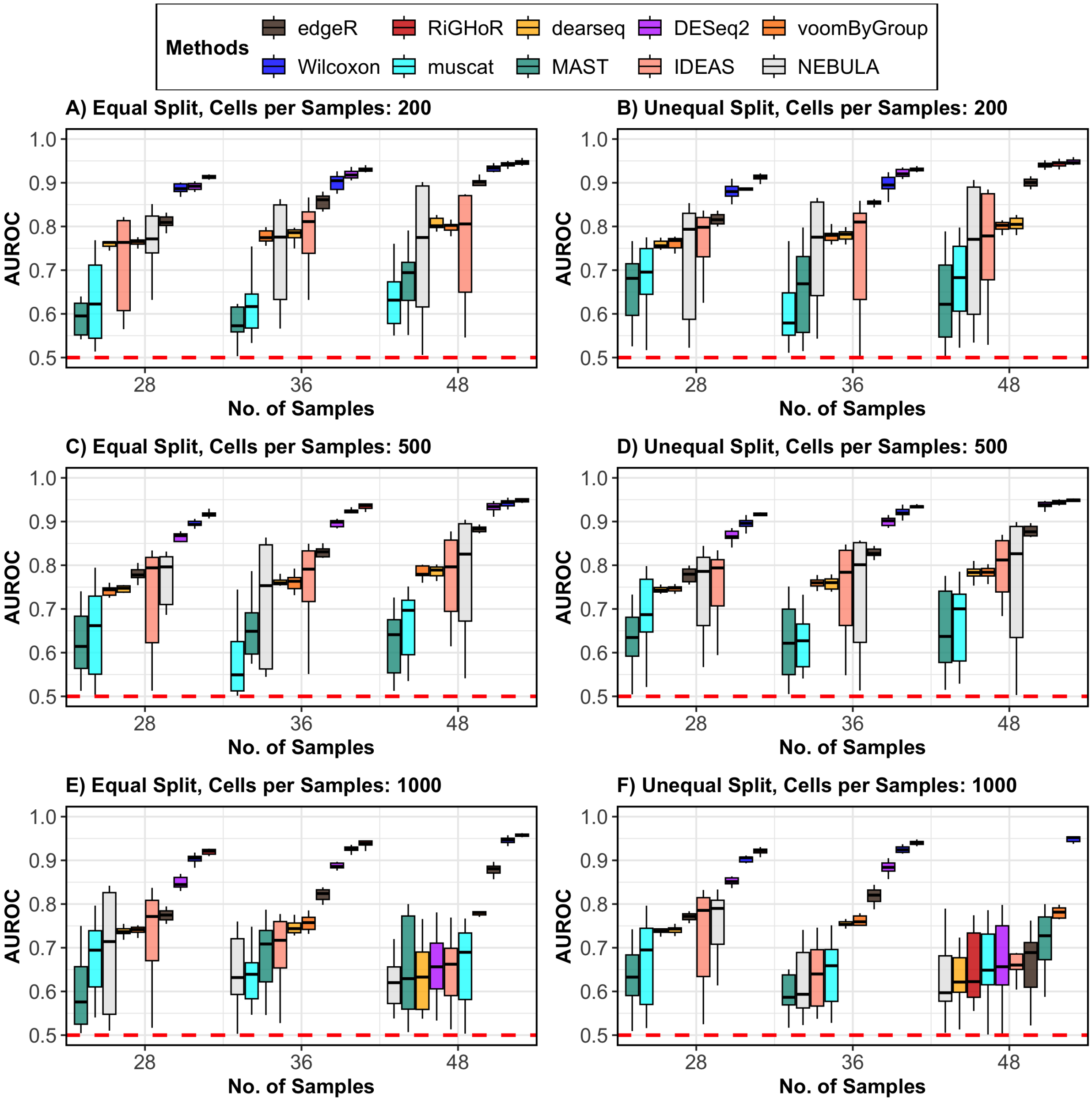


**SFigure 39: AUROC score evaluation in the two-group simulations**. This panel plot summarizes the Area Under the Receiver Operating Characteristic curve (AUROC) for RiGHoR and competing methods under two-group differential expression simulations with 10,000 genes, 10% truly differentially expressed genes (DEGs), and a fold-change of 2. These simulations were generated from a Conway-Maxwell-Poisson outcome distribution, with group heteroscedasticity and additional zero inflation. Panels A and B show results with approximately 200 cells per sample under equal (50%/50%) and unequal group splits (70%/30%), respectively; Panels C and D show the corresponding results with approximately 500 cells per sample; and Panels E and F show results with approximately 1000 cells per sample. Within each setting, results are shown across biological sample sizes of $n = 28$, 36, and 48. Boxplots summarize AUROC scores across simulation replicates for each method, with higher scores indicating better performance.

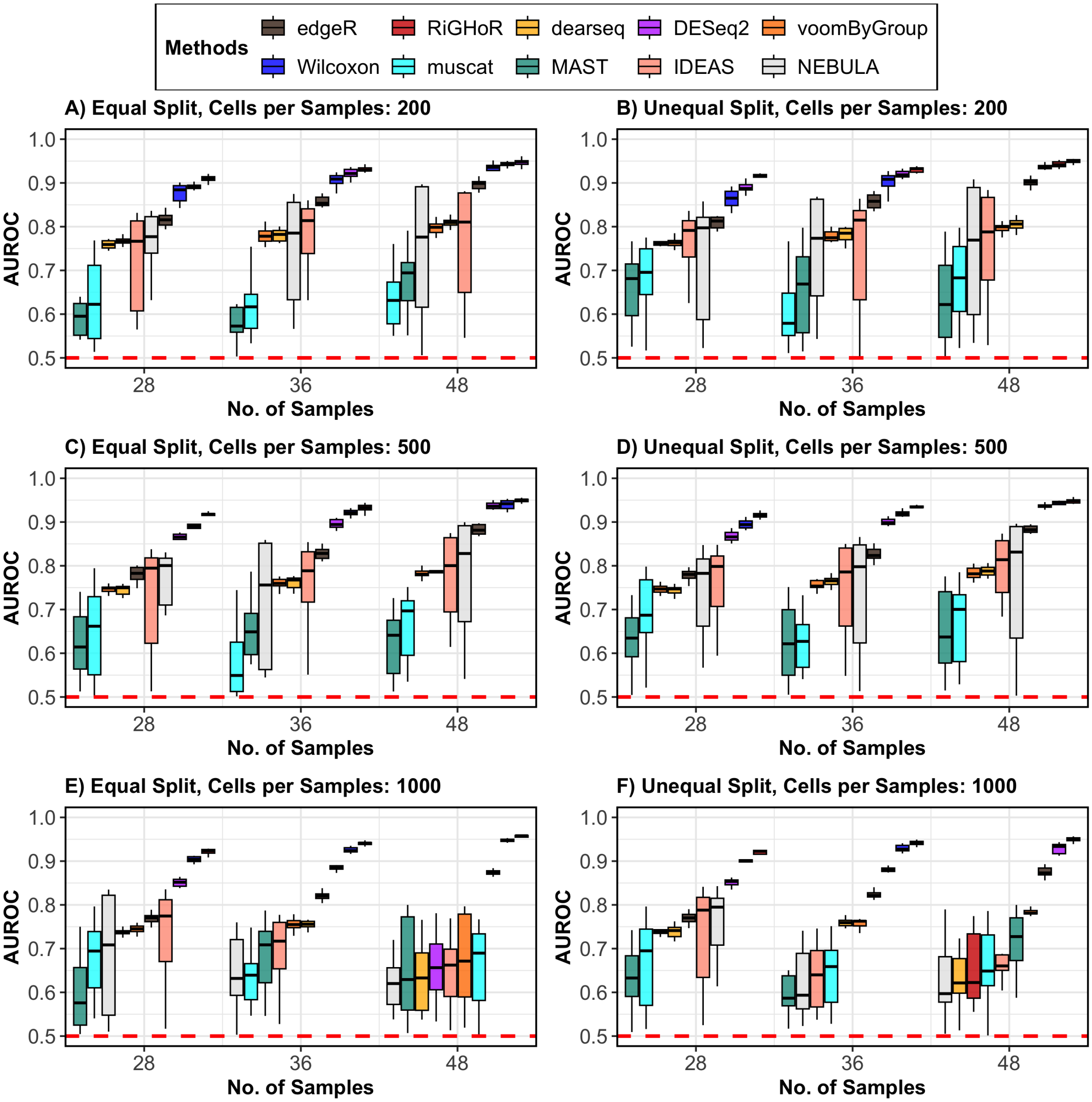


**SFigure** 40: **AUROC score evaluation in the two-group simulations**. This panel plot summarizes the Area Under the Receiver Operating Characteristic curve (AUROC) for RiGHoR and competing methods under two-group differential expression simulations with 10,000 genes, 10% truly differentially expressed genes (DEGs), and a fold-change of 2. These simulations were generated from a Conway-Maxwell-Poisson outcome distribution, with no group heteroscedasticity and with additional zero inflation. Panels A and B show results with approximately 200 cells per sample under equal (50%/50%) and unequal group splits (70%/30%), respectively; Panels C and D show the corresponding results with approximately 500 cells per sample; and Panels E and F show results with approximately 1000 cells per sample. Within each setting, results are shown across biological sample sizes of $n = 28$, 36, and 48. Boxplots summarize AUROC scores across simulation replicates for each method, with higher scores indicating better performance.

### 3 Supplementary Tables

**STable** 1: **Summary of simulation scenarios evaluated in this study**. This table summarizes the simulation settings used to evaluate RiGHoR across different multi-sample sc/snRNA-seq study designs. Simulations varied the number of biological samples, number of cells per sample, phenotype structure, group proportion, outcome distribution, zero inflation, and group heteroscedasticity. Unless otherwise indicated, simulated datasets contained 10,000 genes, with 10% of genes generated as truly differentially expressed and an effect size of 2. Null simulations contained no truly differentially expressed genes.

| Simulation setting | Sample sizes ($n$) | Cells per sample | Phenotype / exposure | Group proportion | Outcome distribution | Zero inflation | Group heteroscedasticity | DE setting |
| --- | --- | --- | --- | --- | --- | --- | --- | --- |
| Null | 28, 36, 48 | 200, 500; 1,000 | Binary | 50/50, 70/30 | NB, CMP | Present / absent | Present / absent | 0% DE |
| Two-group DE | 28, 36, 48 | 200, 500; 1,000 | Binary | 50/50, 70/30 | NB, CMP | Present / absent | Present / absent | 10% DE; effect size = 2 |
| Multigroup DE | 27, 36, 48 | 500 | Three-group categorical | Equal and unequal | NB | Absent | Present | 10% DE; effect size = 2 |
| Continuous exposure | 28, 36, 48 | 500 | Continuous | – | NB | Absent | Absent | 10% DE; effect size = 2 |
| Small-sample DE | 10, 16, 20 | 500 | Binary | 50/50 | NB | Absent | Present | 10% DE; effect size = 2 |

*Note:* NB = Negative Binomial; CMP = Conway-Maxwell-Poisson; DE = Differential Expression.

**STable** 2: **Performance of RiGHoR under challenging small-sample and imbalanced-group simulation settings**. Statistical power and false discovery rate are shown across varying numbers of biological samples, effect sizes, and highly unequal case/control proportions (20%/80% and 10%/90%).

| No. of Samples | Effect | Group Proportions (Case/Control) | | | |
|---|---|---|---|---|---|
| | | 20% / 80% | | 10% / 90% | |
| | | Power | FDR | Power | FDR |
| 8 | 2 | 0.00 | 0.50 | 0.00 | 1.00 |
| 8 | 3 | 0.01 | 0.21 | 0.00 | 0.33 |
| 12 | 2 | 0.09 | 0.23 | 0.04 | 0.59 |
| 12 | 3 | 0.35 | 0.11 | 0.15 | 0.39 |
| 16 | 2 | 0.33 | 0.20 | 0.23 | 0.18 |
| 16 | 3 | 0.61 | 0.14 | 0.45 | 0.14 |
| 20 | 2 | 0.45 | 0.09 | 0.27 | 0.22 |
| 20 | 3 | 0.70 | 0.09 | 0.50 | 0.18 |

[11] The gene ontology knowledgebase in 2026. *Nucleic Acids Research*, 54(D1):D1779–D1792, 2026.

[12] Guangchuang Yu, Li-Gen Wang, Yan Han, and Qing-Yu He. clusterProfiler: an R package for comparing biological themes among gene clusters. *OMICS*, 16(5):284–287, 2012.

[13] Aravind Subramanian, Pablo Tamayo, Vamsi K Mootha, Sayan Mukherjee, Benjamin L Ebert, Michael A Gillette, Amanda Paulovich, Scott L Pomeroy, Todd R Golub, Eric S Lander, et al. Gene set enrichment analysis: a knowledge-based approach for interpreting genome-wide expression profiles. *Proceedings of the National Academy of Sciences*, 102(43):15545–15550, 2005.

[14] Hansruedi Mathys, Carles A. Boix, Leyla A. Akay, et al. Single-cell multiregion dissection of Alzheimer’s disease. *Nature*, 632:858–868, 2024.
